# Revisiting cancer genomes with T2T-aware somatic variant calling

**DOI:** 10.64898/2026.12.19.774085

**Authors:** Alejandro Modrego-Bravo, Maia Munteanu, Daniel Naro, Fran Supek

## Abstract

A more complete human reference genome could reveal somatic mutations missed in existing cancer sequencing data, but established callers and filters require validation and recalibration for this reference. We adapted standard single-nucleotide variant (SNV), indel and structural variant (SV) somatic callers to the telomere-to-telomere (T2T) CHM13 assembly, benchmarking calls in cancer cell lines against long-read supported variants. A Random Forest refinement of T2T somatic SNVs and indels, and decision tree refinement for T2T SVs greatly improved discrimination of benchmark-supported calls. Compared with GRCh38 workflows, the T2T-adapted pipelines recovered additional well-supported variants, both in sequence unique to T2T and in sequence shared between assemblies. Applied to >100 lung, ovarian and uterine cancer WGS, the T2T-private somatic mutation calls commonly comprised approximately 2–10% of additional coding SNVs and indels. Reference-specific calls included small variants and structural alterations affecting cancer driver genes. We provide T2T-adapted Strelka and Manta workflows for SNV, indel and structural variant calling, enabling reanalysis of archived short-read cancer genomes without additional sequencing. These results establish the value of combining a more complete reference with tailored machine learning refinement for somatic variant discovery.

## Introduction

Whole-genome sequencing has transformed the characterization of cancer genomes by enabling systematic detection of somatic single-nucleotide variants (SNVs), small insertions and deletions (indels), and structural variants (SVs). These variants are identified by aligning sequencing reads from a tumour and, when available, a matched normal sample to a human reference genome and identifying tumour-specific deviations from that reference.

Consequently, somatic variant calls depend not only on the underlying tumour genome and sequencing data, but also on the completeness and accuracy of the reference sequence to which the reads are mapped [1–5]. This dependency is particularly consequential in cancer genomes, where somatic variants may occur at subclonal allele fractions and against a background of copy-number alterations and structural rearrangements, making accurate read placement and discrimination between germline, somatic and technical variation especially important [6–9].

GRCh38 remains extensively used for human genome analysis, but contains unresolved sequence, collapsed and false duplications, and other structural inaccuracies that can complicate read mapping and variant representation. The Telomere-to-Telomere CHM13 (T2T-CHM13) assembly substantially addresses these limitations, adding approximately 200 Mb of sequence absent from GRCh38 while correcting numerous structural errors and providing continuous representations of centromeres, acrocentric chromosome arms and other complex regions [2,10,11]. In population and germline analyses, these improvements have translated into better short-read mapping and variant calling. There was both recovery of variation in previously inaccessible sequence and elimination of spurious calls, including correcting errors generating potentially pathogenic variants; many improvements resulted from correcting collapsed or falsely duplicated sequence rather than simply extending the amount of callable genome [2,12–14]. Thus, the potential advantage of a complete reference genome such as T2T-CHM13 is twofold: it can expose variation in sequence absent from GRCh38, but can also potentially improve variant inference within genomic regions represented by both references.

Whether these advantages translate straightforwardly to somatic variant calling is less established. Somatic detection presents additional challenges because candidate variants must be distinguished from the patient’s germline background and from mapping artefacts in both tumour and normal samples. Recent work has begun to demonstrate the value of more complete references in cancer genomes. For instance, CHM13-T2T could improve somatic analysis of a cancer cell line COLO829 and three cancer patient samples, including a reduction in false-positive SV calls relative to GRCh38, and similar results were reported for genomes of additional cell lines and three B-ALL cases [3,15]. At the same time, advances in long-read sequencing have enabled a more ambitious strategy in which a matched normal genome is assembled into a donor-specific, haplotype-resolved reference [4,5,9,16,17]. Such approaches have revealed somatic alterations in repetitive regions poorly represented by conventional references, and recent personalized-reference frameworks now demonstrate an integration of somatic point mutations and SVs in examples of clinical patient samples [15,18]. These studies demonstrate the biological potential of moving beyond GRCh38, but predominantly rely on long-read sequencing and, increasingly, computationally intensive personalized genome assembly.

Despite these advances, it remains unclear how much of the benefit of T2T-CHM13 can be realized by the short-read tumour–normal workflows that underpin large existing collections of cancer WGS data, and how reference choice affects the detection of both small somatic variants and structural rearrangements. This question is distinct from reconstructing complete personalized cancer genomes: replacing GRCh38 with a unified T2T reference can in principle be applied retrospectively to existing Illumina datasets without generating additional long-read sequencing data. Moreover, it is important to distinguish genuinely improved somatic mutation detection from merely generating a different set of reference-dependent calls.

Our study addresses the question whether replacing GRCh38 with T2T-CHM13 can improve somatic variant inference while broadly retaining established short-read sequencing and analysis workflows. Answering this question requires orthogonal benchmarks that can determine which reference-specific calls reflect genuine somatic variants, rather than judging performance simply from differences in variant counts. Here, we adapted the widely used Strelka2 and Manta somatic variant callers [8,19] for analysis against T2T-CHM13 and systematically evaluated their performance for SNVs, indels and structural variants using a long-read benchmark based on cancer cell line data [20–22]. Availability of this ground-truth somatic variant set allowed us to derive a machine learning model for refining somatic mutation calls specifically on the CHM13 assembly. Finally, we applied the resulting workflows to >100 lung, ovarian and uterine tumour-normal WGS from The Cancer Genome Atlas (TCGA) to assess how re-alignment to T2T changes somatic variant discovery in real cancer genomes, including coding and potentially cancer-relevant alterations.

## Results

We asked whether the revised, telomere-to-telomere (T2T) version of the human genome assembly CHM13 would facilitate more precise and/or more comprehensive somatic variant calls compared to the well-established human genome reference hg38. Our rationale was that the T2T assembly corrects errors in the regions that were already represented in hg38, and additionally it contains regions which were previously not covered. Thereby, the short-reads might be more completely aligned and variant calling might in principle benefit if the bioinformatics tool chain was adapted for somatic variant calling, specifically on T2T, with its increased content of repeat-rich genomic DNA. We were further encouraged by relative success of the recent analyses performing germline variant calling applied to the T2T genome assembly, which reported registering higher accuracy in certain regions and additional numbers of variants detected. Thereby we asked whether this generalizes to the somatic variant calling setting, which is a more challenging task. This is because variants can have various ploidies and clonal frequencies, and tumor samples often contain impurities which drive down somatic variant allele frequencies and thus complicate detection.

### Recalibrating Strelka2 improves somatic SNV and indel calling on T2T

We aimed to employ standard bioinformatics tools that would facilitate adoption and increase potential for reanalysis of previous cancer genomic datasets on the T2T assembly. In particular, we focussed on the somatic variant calling tool by lllumina, Strelka version 2 which is widely used in various cancer genomics efforts and has class-leading accuracy in calling somatic single nuclear variants (SNVs) and short insertions and deletions (indels). Strelka’s models that calibrate the likelihood scores for somatic variant calls, named EVS, have been trained as machine learning (Random Forest) models on a known set of true variants on the prior reference genome sequence, and their utility on the T2T reference is not clear. As ground truth sets of somatic variant calls, both SNVs and indels we employed cell lines with available sequences from the tumor cell line and a cell line from its normal counterpart tissue from the same individual and we identified the ground truth calls from long read whole-genome sequencing data both by Oxford Nanopore Technologies (ONT) and by Pacific Biosciences (PacBio) that were performed on the same cell lines (overview of our study design in Fig. 1a). Such long read WGS, when both ONT and PacBio are combined is expected to give very high genomic coverage of variant calls including in repetitive regions and the intersection of two orthogonal technologies would ensure high fidelity of these ground truth variant calls although as a flip side it doesn’t necessarily ensure absolute full coverage in the ground truth set. We consider the cell line genomes, meaning tumor-normal pairs of cell lines, from the CASTLE cell line panel, which was used for developing the DeepSomatic variant caller. In addition to these six cell lines, we also collected the WGS long-read and short read data from HG008 pancreatic cancer cell line and also COLO829 metastatic melanoma cell line and their normal counterpart data from other sources totalling eight cancer normal cell line pairs. These were tested in the scenarios of simulated 90% purity and 60% purity to span the typical range of observed cellularities in actual cancer genomes.

**Figure 1.**
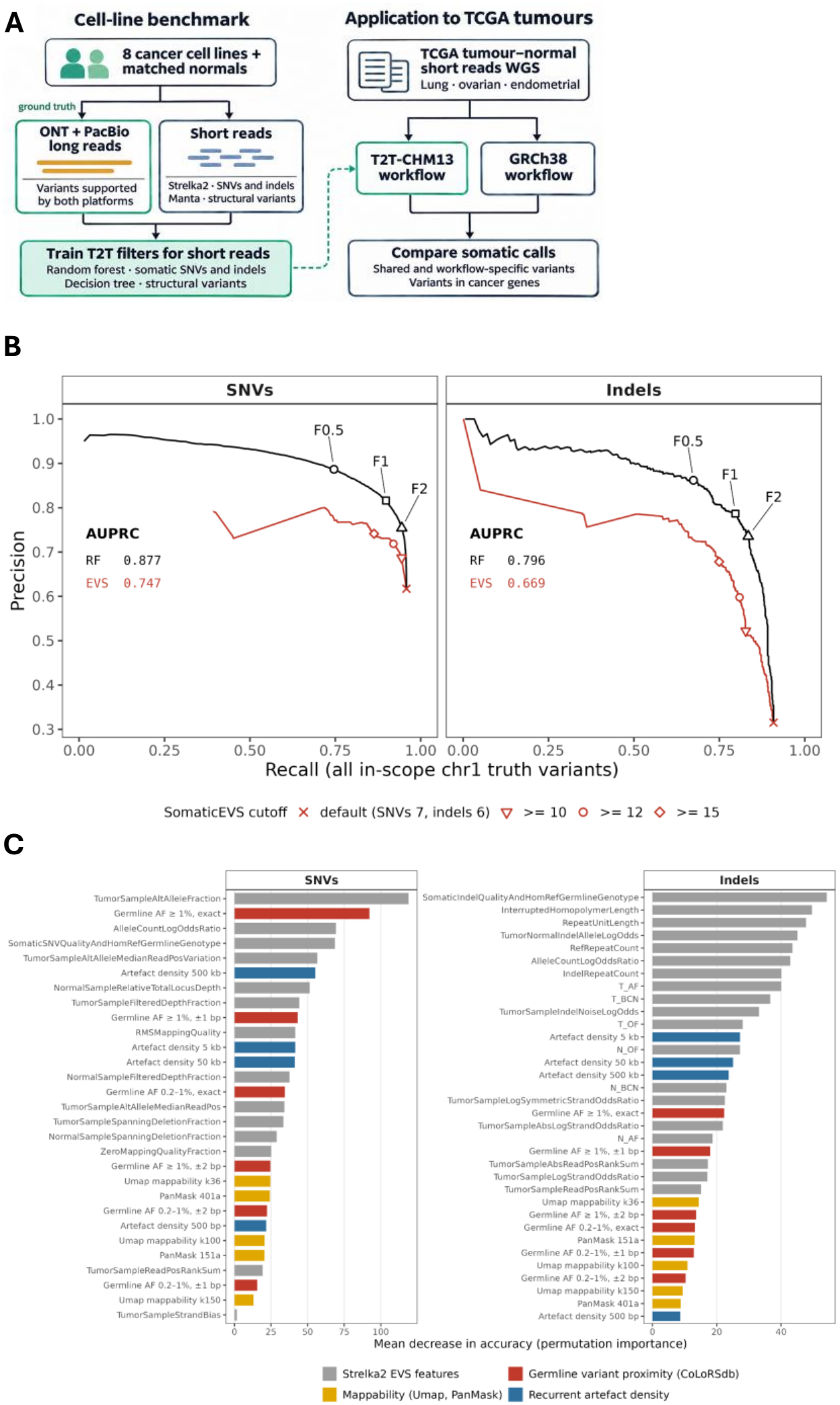
Recalibrating an EVS model for SNV and indel calling on the T2T assembly. **(A)** Schematic overview of the study. **(B)** Precision-recall curves for somatic SNVs (left) and indels (right), comparing our Random Forest T2T-EVS-RF refinement (labelled “RF”, black) with Strelka2’s default SomaticEVS score (EVS, red). Curves are pooled across eight tumour–normal cell lines at 60% and 90% purity and based on all Strelka2 PASS calls from T2T-native alignment on chromosome 1. For variants called at both purity levels, the SomaticEVS and RF features are randomly selected from one purity. Recall is measured against all chr1 ground truth variants, including those not called with Strelka2, therefore it does not reach 1.0. Black symbols mark the RF operating thresholds that maximise F0.5, F1 and F2 scores. Red symbols mark SomaticEVS cutoffs: the Strelka2 baseline for PASS variants (7 for SNVs, 6 for indels), and more stringent cutoffs of 10, 12 and 15. **(C)** Feature importance in our T2T-EVS-RF refinement model, ranking the 29 features of the SNV model (left) and the 34 features of the indel model (right), coloured by feature class. The gray-colored features were already provided in the Strelka EVS methodology, and the red/blue/yellow-colored features were newly derived herein. Importance is the mean decrease in accuracy upon permutation, as reported by the randomForest R package (default settings).

As a first test, we applied Strelka to somatic variant calling in a naive way where we realigned the short reads to the T2T (CHM13) genome reference using the standard BWA-MEM2 tool after which we ran the Strelka2 somatic caller at the default settings. Then we constructed a precision recall curve against the ground truth set of variant calls from the long-read data, pooling over the 90% and the 60% purity calls, and observed underwhelming results. In particular, at the default EVS thresholds the Strelka2 caller had been generating calls with a high recall which is about 0.958 and 0.909 for SNVs and indels respectively (Fig. 1b), broadly consistent with previous first-party and independent tests of this tool, on pre-T2T genome assemblies. However, there was not satisfactory precision (here implying one minus false discovery rate, FDR) which was 0.617 for SNVs and only 0.315 for indels. Furthermore, we considered how to increase the precision of the variant calls by varying the threshold for the EVS score by Strelka. However, this resulted only in increases of precision of up to a maximum of 0.80 (i.e. 20% FDR) and with considerable trade-offs in the recall measure in this benchmark, where in SNV the recall reduced to 72% and in indels to 60%, while still not reaching satisfactory precision. As a baseline for comparison, we consider the case where short reads are aligned to the hg38 reference genome and variants called by Strelka2 on hg38 and subsequently their coordinates simply “lifted over” to the T2T assembly to facilitate comparison with the ground truth. Indeed, we saw that the natively T2T aligned and called reads do have an advantage over this liftover benchmark, albeit a modest one (Supplementary Fig. 1a). The increases in recall possibly reflect a benefit from having additional regions covered, however the small decrease in precision over the hg38 baseline, may stem from the abundance of difficult, highly-repetitive regions in the T2T assembly with potential for false positive variant calls.

This motivated us to refine Strelka EVS variant calling filters specifically for applications to the T2T genome assembly aiming to achieve higher accuracy. We used the ground-truth variant calls from this T2T-native, long read call dataset on the 8 tumor-normal cell lines pairs, while testing on held-out chromosome 1. Because the default EVS filter cutoff has shown high recall in tests, we implemented our own T2T variant calling improvement methodology, conservatively, as a refinement step that works after standard EVS. The methodology which we name T2T-EVS-RF was inspired by Strelka2 EVS in that it employs a Random Forest model and it includes the standard EVS set of features. However, in addition to them, it includes two extra sets of features to further improve RF accuracy for recognizing the ground-truth calls in our long-read training data. The first are features concerning mappability (uniqueness) of loci, which are here measured on the T2T reference genome sequence by two methods: the Umap multi-track mappability and the PanMask score. Secondly, we include a group of features which cover occurrence of germline variants at the locus or in the close vicinity, as ascertained by long-read population sequencing in CoLoRSdb, thereby functioning akin to a panel-of-normal (PON) filtering (however, in this case the exclusion of normal loci is probabilistic via the RF classifier and not deterministic, as in typical PoN approaches). Moreover, the same panel to be filtered also includes loci which we inferred recurrently generated artifacts in the T2T genome assembly, assessed at resolutions of 0.5kb to domain-scale artefact risk at 500kb. The new sets of features we designed and combined with the standard EVS features have substantially contributed to the predictive power of the combined Random Forest mode (Fig. 1c).

Our T2T-EVS-RF variant refinement model yielded very substantial increases in accuracy over the default Strelka 2 EVS model applied to T2T genomes: the area under the precision-recall curve (AUPRC) on held-out chromosome 1 increased from 0.747 to 0.877 for SNVs, and from 0.669 to 0.796 for indels (Fig. 1b). There was some variation across the cell lines for the T2T-EVS-RF model, where SNV AUPRC ranged from 0.823 to 0.917 (Supplementary Fig. S1b) and indel from 0.547 to 0.870 (these ranges are after excluding one outlying cell line, HCC1954, with SNV and indel AUPRC of 0.679 and 0.486 respectively, Supplementary. Fig S1b). The variation in purity between the 90% and 60% settings we tested did not substantially affect the model variant calling accuracy (AUPRC 0.880 vs 0.875 for SNVs and 0.800 vs 0.799 for indels; Supplementary Fig. S1c). In the T2T-EVS-RF models, we selected three stringency presets for downstream use, corresponding to points that maximize the F0.5 (stringent), F1 (balanced) and F2 measures (permissive preset; recommended default). The improvements in false-discovery were notable. At the T2T-EVS-RF balanced, F1-maximizing preset, the SNV calls have recall 90% and precision 82% (i.e. 18% FDR), while the default Strelka2 EVS at this same recall would have only 73% precision (27% FDR; Fig. 1b), therefore our model prevented about two-fifths of false discoveries for SNVs. At the permissive F2 preset, that we use as default in subsequent analyses, these numbers are recall 94% and precision 75% (i.e. 25% FDR), versus 69% precision (i.e. 31% FDR) for default EVS at the same recall. For indels at the balanced F1 preset, T2T-EVS-RF prevented approximately half of false discoveries. At the default, permissive F2 preset, which is useful for achieving better coverage with variant calls (recall is 94% SNVs and 84% indels; Fig. 1b), the benefits from applying the T2T-EVS-RF are preventing over a quarter of false discoveries in SNVs and three-fifths in indels, which default EVS would make when naïvely applied to the T2T reference genome.

### T2T recovers additional somatic mutations in cancer cell lines, with larger gains for indels

To illustrate the benefits of applying the T2T-aware Strelka variant caller, we considered the number of called variants on individual tumor-normal cell line pairs. We compared against the standard, hg38 Strelka pipeline, compared with the T2T-aware pipeline operating on the CHM13 assembly including our T2T-EVS-RF refinement step, applied to the 60%-purity dataset (Fig 2A; the 90%-purity test data is in Supplementary Fig. S2A). As a representative example, we consider the cell line H2009 that exhibited high mutation burdens: ∼120k somatic SNVs could be called with the hg38 pipeline (regardless of if they were called on T2T or not) and were supported in the ground truth set of variants and additional ∼24k hg38 somatic SNVs were not supported in the ground truth. They are a proxy for true positives and false positives, respectively, with the understanding that our ground-truth variant set is not exhaustive, since it stringently requires agreement of two different long-read sequencing technologies. Next, we turn to the variants which were called only on the T2T-aware pipeline, which applies the T2T-EVS-RF refinement, counting only variants not called on hg38. In the H2009 cancer cell line genome, there is of 13.5k such T2T-unique somatic SNVs called at the default (F2) setting, of which 11.3k are true positives and 2.1k are false positives by the long read ground-truth set. In most of the other cell lines that we tested, the relative proportions of T2T-unique variants are similar, with about 4-10% gain in true somatic SNVs from T2T usage compared to hg38 detectable SNVs (net gain of 1-9% after accounting for hg38-unique true positives). Some cell lines showed higher relative gains with the T2T-aware pipeline (HCC1395, HCC1937, gross gain of 28.4%-30.6%) while other cell lines have lower gross gains from T2T (4.2%-5.9% gains in somatic SNVs in COLO829, Hs578T and HG008; Fig 2A). Across cell lines, T2T increased the number of true positive SNVs by 14.6% gross (8.0% net). The proportion of true positive variants within the T2T-specific somatic SNV calls varies 52% in HCC1954 to 94% in HCC1395. Notably, T2T-specific somatic SNV calls were consistently more precise than hg38-specific calls in every cell line (pooled 83.0% vs 46.2%, respectively, that validated in the ground truth) and, pooled over cell lines, were also somewhat more precise than the full set of hg38-detectable calls (pooled 78.8%; see the Venn diagram in Fig 2A), plausibly because of the use of our T2T-EVS-RF variant refinement. Conversely, when we consider only the subset of hg38-exclusive SNVs, i.e. those which were detectable only by the default hg38 Strelka2 pipeline but not with the T2T pipeline, these somatic SNVs had substantially lower precision with 46.2% validated in ground-truth (pooled counts over all cell lines in Fig 2A; this was only ≤26% in six of eight cell lines), compared with 82.9% in the shared hg38/T2T SNV calls. Thus, pooled over cell lines the T2T-specific SNV calls were validated at a rate equivalent to the shared hg38/T2T calls, indicating that the additional variants recovered by T2T are about as reliable as calls supported by both references, whereas hg38-specific calls are not.

**Figure 2.**
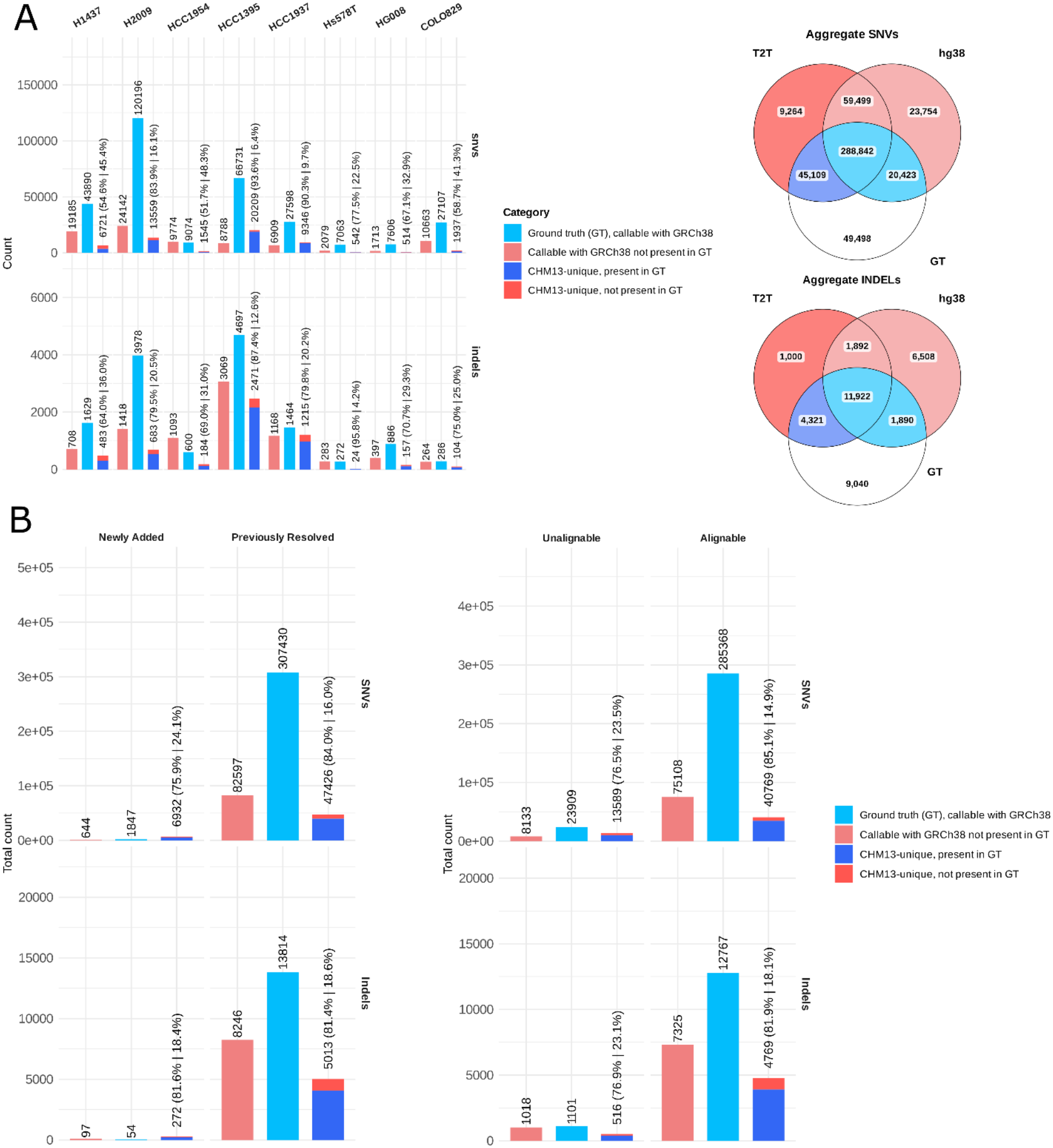
Somatic SNVs and indels supported by long-read ground truth calls in cancer cell lines. For each variant type, the first bar shows GRCh38 calls absent from the GT; the second, GT variants detected by GRCh38 calls; and the third, variants called only against T2T-CHM13 (CHM13-unique), split into those present in the GT (blue) and absent from it (red). The label above the third bar gives the number of CHM13-unique calls, followed by the percentages present in and absent from the GT. **(A)** Counts per cell line for SNVs (top) and indels (bottom). Calls were matched between references and with the GT by chromosome, position, reference and alternative allele. **(B)** Counts summed over the eight cell lines for SNVs (top) and indels (bottom), split by genomic region. Left: regions of T2T-CHM13 without synteny to GRCh38 (newly added; 238.0 Mb, 7.6% of the genome) versus the rest of the genome. Right: regions of low 75-mer GEM mappability (unalignable; 531.2 Mb, 17.0% of the genome) versus the rest of the genome.

Next, we turned to assess somatic indel calling. Here, the gains in newly-identified variants when switching to the T2T assembly were even more notable than for SNVs: in six of the eight cell lines, T2T recovered 8.5-27% additional true somatic indels compared to the hg38-detectable indels (median across all cell lines of 20.1%), when applying our T2T variant refinement pipeline at the default, F2 threshold, to the 60% purity benchmark dataset. Two cell lines exceeded this range (HCC1395 and HCC1937; Fig 2A), yielding an aggregate figure of 31.3% additional true somatic indels calls from T2T across all 8 cell lines (Venn diagram in Fig 2A). We also assessed accuracy of the calls by the agreement of the ground truth set of long-read variants. As a caveat, long-read technologies have difficulties calling indels at homopolymeric repeats, thus conservatively biasing the overall assessment of indel accuracy; we do not anticipate this to affect relative comparisons of hg38 versus T2T. The precision of T2T exclusive indels was fairly consistent across cell lines and typically above 70% with only 2 cell lines under this threshold: HCC1954, 69% and H1437, 64%. In aggregate, 81.2% of the T2T-exclusive indels were validated in long reads, which is improving over the 62.2% validation rate of all hg38-detectable indel calls using the standard hg38 pipeline (Fig 2A, Venn diagram). The hg38-exclusive indels have dismal accuracy. Therefore, considering short indel somatic mutations, the T2T benefits for variant calling are more highly pronounced than they are for SNVs.

The robustness of the additional SNV and indel variant calls enabled by T2T is supported by distributions of T2T-EVS-RF scores, an estimate of variant call reliability. In the cell line genomes, these RF scores for T2T-exclusive variants were more similar to the T2T-hg38 shared variants, than to the hg38-exclusive variants which were enriched at the low range of RF scores (Supplementary Fig S2B-D). In summary, switching from hg38 to the T2T-aware somatic variant calling pipeline entails a gain of a set of higher-accuracy SNV and indel variants and a loss of a smaller set of lowly-accurate variant calls.

### Most additional small variants lie in sequence already represented in GRCh38

Next, we considered that the T2T assembly improves accuracy of the regions that were already represented in the HG38 assembly (syntenic), but it also gives benefits in that it contains additional regions not represented in HG38 (nonsyntenic). We ask whether the extra somatic variant calls that we enable by using the T2T assembly are more prominent in these newly added regions, or they are occurring in the regions that were previously seen in the HG38. The majority of T2T-exclusive variant calls occurred in the syntenic regions (47.4k SNV and 5.0k indels summed across the 8 cell lines, using the 60% purity benchmarking data, and the F2 stringency setting, Fig 2B), consistent with their much greater length, 2.879 Gb syntenic versus 0.238 Gb for the non-syntenic regions.

However, per nucleotide, the nonsyntenic regions do contribute substantially more T2T-exclusive variants (30.3 (SNV+indel)/Mb in the 8 genomes) than the syntenic regions (18.2 (SNV+indel)/Mb in the 8 genomes). Encouragingly, the T2T-specific variants in the nonsyntenic regions showed only a modest decrease in accuracy for SNVs (75.9% vs 84.0% validated) and none for indels (81.6% vs 81.4%), relative to the T2T-specific syntenic regions calls, as assessed by our long-read calls ground truth (Fig 2B). The number of hg38-exclusive variants in the T2T-nonsyntenic regions is, expectedly, low. Because the loci revised in T2T regions would be enriched in repetitive DNA and this might affect aligning and calling properties, we explicitly tested the effects of sequence mappability. In particular, we used the GEM alignability property, which considers uniqueness of mapping of 75bp-long oligonucleotides, allowing for up to 2 nucleotide mismatches while mapping. In the less-alignable regions of the T2T assembly (0.531 Gb by our definition), we observed a somewhat higher density of the T2T-exclusive variant calls (26.6 (SNV+indel) per Mb in the 8 genomes) as in the more-alignable remainder of the T2T genome assembly (17.6 (SNV+indel) per Mb). The long-read validation rate of T2T-exclusive variants was modestly lower in the difficult, less-mappable regions than in the more-mappable regions (76.5% vs 85.1% for SNVs; 76.9% vs 81.9% for indels) (Fig. 2B).

Considered together, our T2T-aware somatic SNV and indel calling pipeline can identify many new variants in the non-syntenic genome regions and is robust to some degree of difficult sequence. However, in absolute terms, the largest part of the T2T-gained variants comes from the syntenic and mappable DNA; therefore use of the CHM13 for alignment and variant calling does improve the results also in the regions well-characterized in hg38.

### In TCGA tumours, coding indel calls differ more between workflows than SNV calls

We next applied the T2T-aware Strelka2 pipeline to primary cancer genomes to assess how it changes somatic variant discovery in existing short-read sequencing datasets. We analyzed tumour–normal WGS from 112 TCGA cases (normal-tumor pairs) spanning lung adenocarcinoma (LUAD, 39), ovarian cancer (OV, 63) and uterine corpus endometrial carcinoma (UCEC, 10). Reads were realigned to T2T, and Strelka2 calls were refined using T2T-EVS-RF at the F2 preset, as in the cell-line benchmarking analysis. For comparison, we ran Strelka2 on the existing hg38-aligned BAM files, using an EVS (Empirical Variant Score) threshold of ≥12. After transferring hg38 SNV and indel calls to T2T coordinates, we classified variants as shared between workflows, T2T-private or hg38-private. Because these tumours did not have an orthogonal long-read benchmark, this analysis measured changes in variant discovery rather than directly assessing call accuracy.

Initial comparisons identified occasional TCGA WGS samples with unusually low agreement between the two workflows and marked differences in total variant counts. For instance, these discrepancies were apparent in samples with low sequencing coverage (Supplementary Fig. S3A). We therefore established empirical QC criteria based on the BAM alignment, where we chose thresholds to retain samples with good overlap between hg38 and T2T workflows, as expected from the cell line benchmarking exercise, while excluding problematic cases. We required at least 40% of the genome to be covered at ≥30× in both tumour and normal BAMs, thereby excluding 4 of the 112 considered cases of tumor-normal pairs (Supplementary Fig. S3B with QC plots). We additionally noted two additional criteria having some relation to hg38/T2T overlap: firstly, in which chimeric read pairs mapping to different chromosomes exceeded ≥4% in the tumour or ≥3% in the normal BAM (Supplementary Fig. S3B, which would exclude 12 of the 108 remaining samples) and secondly by the duplicate-read fractions that were were required to remain ≤40% and ≤35%, respectively (Fig S3B, this would exclude no additional samples). Current analysis does not enforce the chimeric read-pair criterion nor the duplicate-read criterion All QC metrics were obtained from the existing hg38 BAM files, allowing screening before T2T realignment. These thresholds provided practical criteria for the T2T analysis of the TCGA WGS dataset, and are a reasonable starting point in applications of the T2T pipeline to future data.

In the retained samples, we examined SNV and indel variants annotated as affecting gene coding regions (Fig. 3A), with genome-wide comparisons provided in Supplementary Fig. S4. Most SNVs were shared between the two workflows, but T2T-private SNVs accounted for a median of 8.5% of the combined callset (Q1–Q3: 7.1–11.0%; Fig. 3A). The corresponding hg38-private fraction was median 8.0% (Q1-Q3: 5.9–12.5%), and the shared fraction was median 81.9% (Q1-Q3: 77.1–85.7%). Percentages were computed per sample relative to the union of both callsets, and are reported across the 108 samples passing QC based on coverage. T2T-private SNVs were observed across all three cancer types, without an obvious separation by tumour type. Their proportions varied across samples and sometimes exceeded 10%, including in samples with relatively few coding variants. The hg38-private SNV component was often comparable to or larger than the T2T-private component. Thus, T2T analysis revealed additional candidate somatic SNVs even where the total number of reliable calls remained similar or decreased.

**Figure 3.**
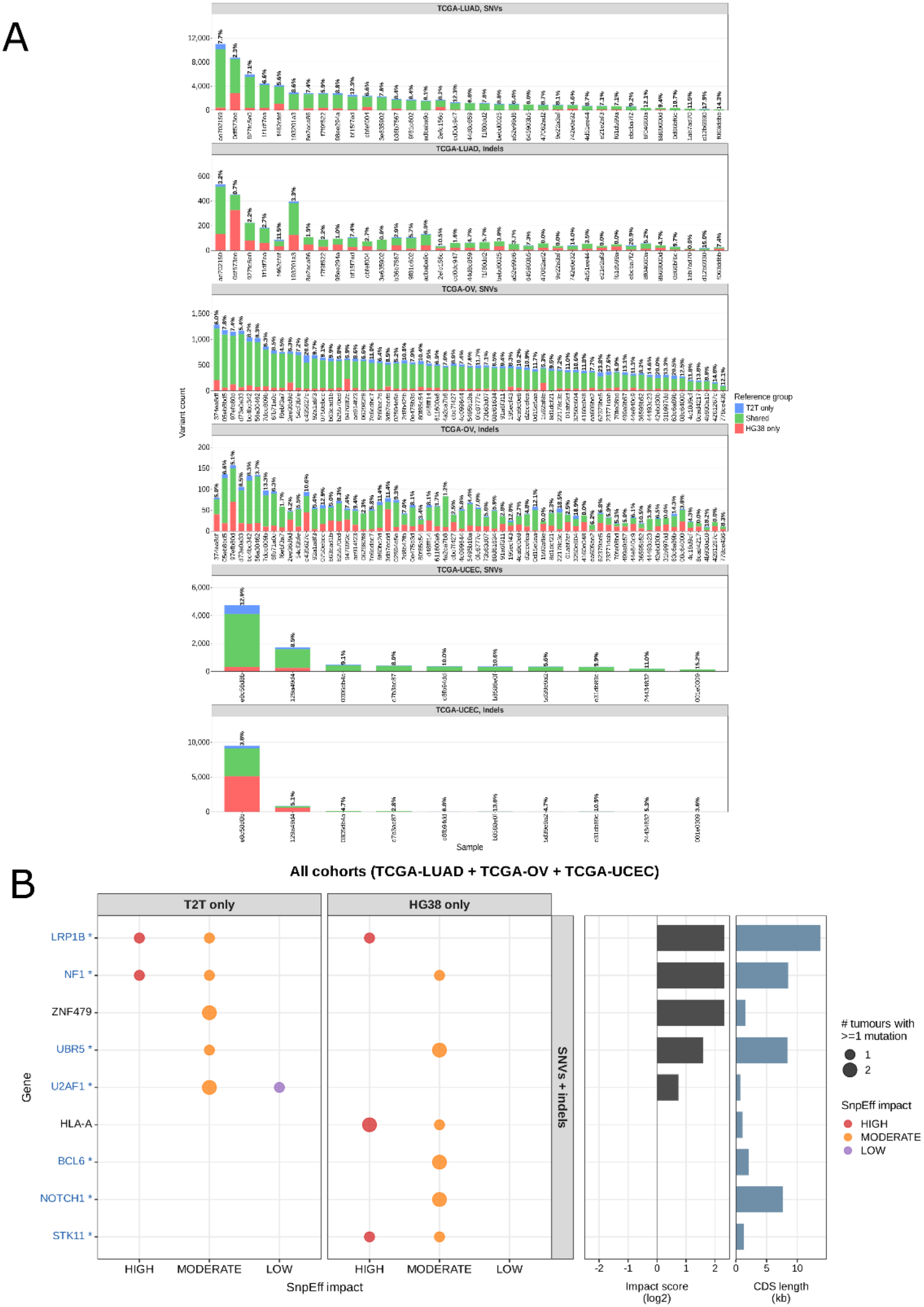
Somatic SNVs and indels called against T2T-CHM13 and GRCh38 in TCGA tumours. T2T only and HG38 only denote variants called against one reference only; Shared, variants called against both. **(A)** Number of SNVs (top) and indels (bottom) per tumour, coloured by T2T only (blue), Shared (green) and HG38 only (red). The value above each bar is the percentage of that tumour’s variants that are T2T only. Tumours are labelled by the first eight characters of their GDC case ID and ordered within each cohort by their total number of variants (SNVs and indels); the two rows have separate y-axis scales. **(B)** COSMIC Cancer Gene Census core genes (Tier 1, at least two somatic tumour types, missense, nonsense, frameshift or splice-site mutations; names in blue) or reported byMutPanning as significantly mutated (FDR ≤ 0.25) in lung adenocarcinoma, lung squamous cell carcinoma, endometrial or ovarian cancer (names in black for genes outside the CGC core set), shown when at least two of the 108 tumours, pooled across cohorts, carry a HIGH or MODERATE impact reference-private variant in the gene in either column; each gene shown is drawn in both columns. Only the annotation on each gene’s canonical transcript is used (MANE Select, mapped to T2T-CHM13 through the CAT/Liftoff annotation, or the transcript with the longest CDS where no MANE match exists). The second side panel gives the CDS length (kb) of the canonical transcript.

Indels showed a more pronounced asymmetry between the reference-specific callsets. T2T-private indels constituted a median of 5.1% of the combined callset (Q1–Q3: 2.8–8.1%), whereas the hg38-private fraction was 36.0% (19.8–50.0%); the remaining 57.9% (48.2–72.3%) were shared (Fig. 3A). In many samples, the hg38-private component of indels was substantially larger than the T2T-private component, resulting in fewer indel calls with the T2T-aware workflow despite the discovery of additional variants (Fig. 3A coding; Supplementary Fig. S4 whole-genome). This pattern occurred across the three cancer types. The lower benchmark support previously observed for hg38-private calls in the cell-line analysis suggests that some of these disappearing calls may represent artefacts. These comparisons capture the combined effects of reference choice and variant filtering.

We then asked whether reference-specific variants affected genes implicated in cancer. We focused on known driver genes represented in either the Cancer Gene Census or the MutPanning driver-gene set for lung, endometrial or ovarian cancer, and summarized variants with predicted HIGH or MODERATE impact via SnpEff categories (broadly corresponding to truncating, frameshift and splice-site changes and to missense/in-frame indels, respectively). MANE transcripts, mapped to T2T, were used for identified genes. For compactness, the main panel (Fig. 3B) displays genes affected in at least two tumours by such reference-specific variants in the analysed set of TCGA ovarian, lung and uterus cancer WGS; see Supplementary Fig. S5 and Supplementary Table S1 for additional cancer genes affected. The T2T-private variants, recurrently affecting genes, included predicted high and moderate impact changes in *NF1* and *LRP1B* and a hotspot S34F in *U2AF1* gene, found in two tumors (Fig. 3B). Conversely, hg38-private variants recurrently affected genes including *NOTCH1* or *STK11* (Fig. 3B). Variants in selected driver genes are visualized in lollipop plots in Supplementary Fig. S6. Thus, reference-specific differences extended to potentially consequential somatic variants in cancer-associated genes, with neither workflow containing every candidate identified by the other. This raises the possibility that mutated cancer gene repertoires might be more accurately elucidated via the T2T assembly, supported by the cell-line benchmark, however a parallel evaluation of hg38 and T2T callsets can help identify both additional candidates and marked discrepancies requiring investigation.

We additionally compared the SBS96 and ID83 mutational spectra of shared and T2T or hg38 reference-specific calls (Supplementary Fig. 5). For the SNV spectrum (SBS96), there were no clear differences in the principal components 1 to 4 (PC1-PC4). In the indel spectrum (ID83), in the leading PC1-PC2 components, the T2T/hg38-shared variants overlap both the T2T-private and hg38-groups, however with separation noted in PC3 and PC4 (Supplementary Fig. 5). Overall mutational spectra were broadly consistent across reference-specific calls, with possible differences for indels.

### T2T-only and shared structural variants show similar long-read support

We next asked whether adapting short-read somatic structural variant (SV) calling to the T2T assembly could similarly recover additional reliable variants. We analysed the same eight cancer–normal cell-line pairs used for SNV and indel benchmarking with the same simulated 90% purity and 60% purity tumours, constructing a long-read-supported SV benchmark from the intersection of Severus calls obtained independently from ONT and PacBio sequencing aligned to T2T. As with the small-variant benchmark, requiring agreement between technologies prioritizes reliability but may exclude genuine variants; consequently, short-read calls absent from this benchmark are not necessarily false positives. We called somatic SVs using Manta on both hg38 and T2T, transferring hg38 calls to T2T coordinates using liftoverSV for comparison with the benchmark, considering the obtained for 60% purity tumors as the central results.

The increased representation of repetitive sequence in T2T motivated us to examine whether Manta calls would benefit from additional filtering. We trained a compact decision-tree classifier to distinguish benchmark-supported from unsupported T2T calls, using Manta-reported features (to which we added distances to the nearest and second-nearest other SV breakend) and removing the variants with number of supporting split-reads SR=0 or missing. The resulting tree selected Manta’s somatic score (SS), SV type and the ratio of paired-read to split-read support (PR/SR; Fig. 4B). Deletions, duplications and inversions were retained at SS ≥45, whereas insertions and breakend calls required SS ≥60 and PR/SR ≥1.2. Thus, the model identified different filtering requirements across SV classes, with more stringent criteria for insertions and breakend calls. The relationship between read support and benchmark agreement is illustrated in Fig. 4C. Refitting the tree while leaving out each cell line in turn yielded broadly similar decision rules, suggesting that the selected features were not driven by a single cell line (Supplementary Fig. S7B).

**Figure 4.**
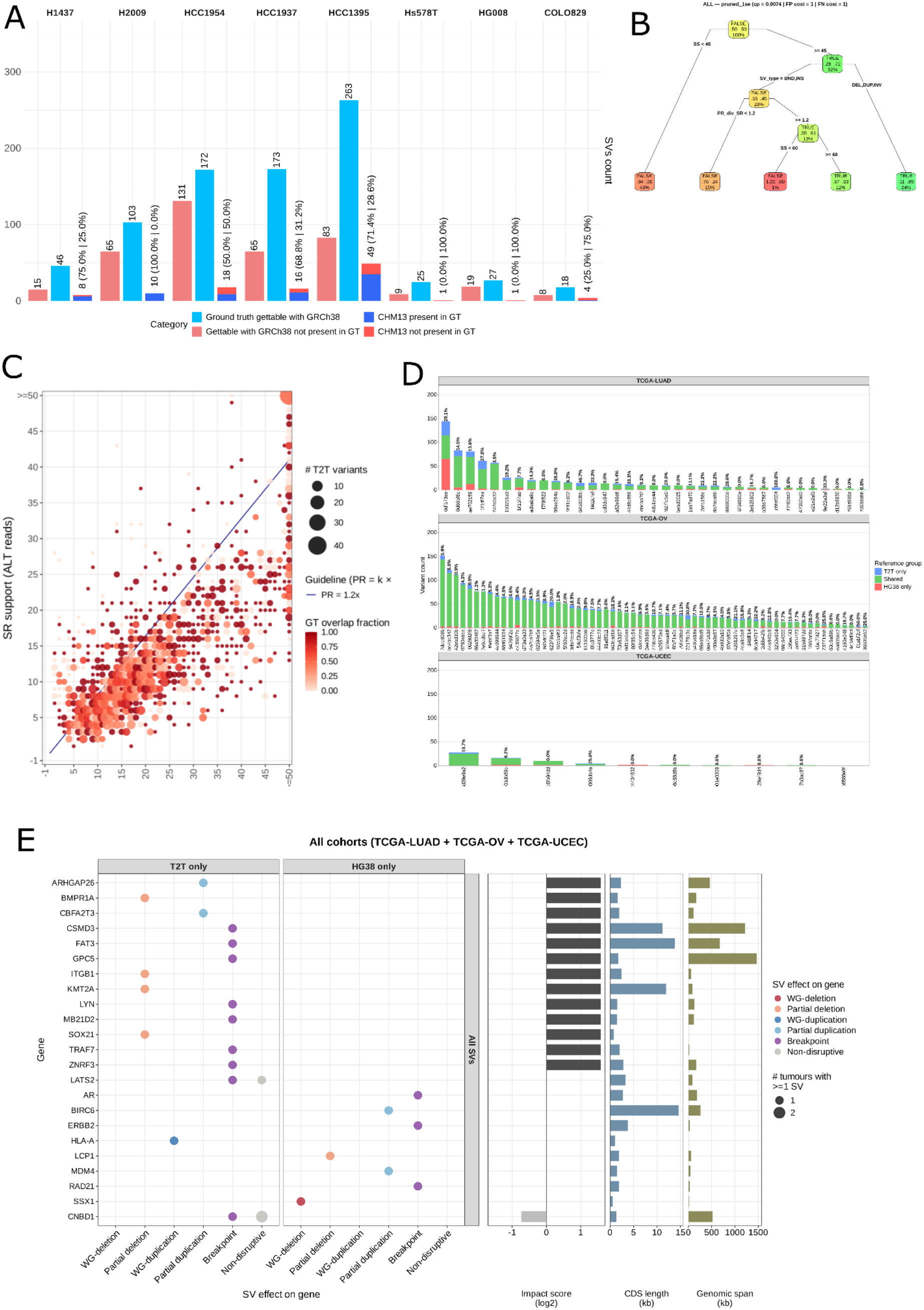
Somatic structural variants called against T2T-CHM13 and GRCh38. For (A–C), eight cancer cell lines with matched normals were used. The two mate records of a breakend (BND) count as one event throughout. **(A)** Short-read SV calls per cell line, compared with the long-read ground truth (GT). For each cell line, the first bar shows GRCh38 calls absent from the GT; the second, GT SVs recovered by GRCh38 calls; and the third, SVs called only against T2T-CHM13, split into those present in the GT (blue) and absent from it (red). The label above the third bar gives the number of T2T-only calls and the percentages present in and absent from the GT. **(B)** Decision tree for classifying T2T-CHM13 SV calls as present in the GT (TRUE) or not (FALSE). It was trained on 6,917 calls from the eight cell lines (untitrated tumours; SOMATICSCORE ≥ 30, at least one split read) Each node shows the predicted class, the class probabilities (FALSE, TRUE) and the percentage of training calls reaching it; split values are rounded. **(C)** Read support of T2T-CHM13 SV calls retained by the decision tree in (B) in the eight cell lines at 60% tumour purity. Calls are binned by paired-read (x) and split-read (y) alternative-allele counts in the tumour, with −1 marking a field Manta did not report. Bubble size is the number of calls in each bin; colour is the fraction of them present in the GT. (D, E) Reference-private SVs in TCGA tumours. 108 tumour–normal pairs were analysed, in which both tumour and normal had at least 40% of the genome covered at 30×. T2T only and HG38 only denote SVs called against one reference only; Shared, SVs called against both. **(D)** SVs per tumour, coloured by T2T only (blue), Shared (green) and HG38 only (red). Only SVs with at least one Variant Effect Predictor (VEP) consequence of HIGH or MODERATE impact are counted. The value above each bar is the percentage of that tumour’s SVs that are T2T only. **(E)** COSMIC Cancer Gene Census genes (770 genes) in which at least one tumour carries a reference-private SV with a high-impact effect on the gene’s canonical transcript, pooled across cohorts. All effects except non-disruptive are high-impact. Bubble size is the number of tumours with at least one private SV of that effect, counting each tumour once and pooling SV types. Genes are ordered by the impact score in the first side pane. The other side panels give the CDS length and the genomic span (start to end, including introns) of the canonical transcript.

We then compared the T2T and hg38 workflows, both incorporating this filter (Fig. 4A; results of different purity/filtering settings shown in Supplementary Fig. S7A). Across the eight cell lines, 1,191 SV calls were shared between workflows, representing 89.6% of the 1,329 distinct short-read calls. A further 107 calls (8.1%) were T2T-private, whereas 31 (2.3%) were hg38-private. Benchmark support among shared calls was 68.8% (819/1,191) and was similar for T2T-private SVs, at 67.3% (72/107), but lower in hg38-private SVs, at 25.8% (8/31). Consequently, replacing the hg38 workflow with the T2T workflow gained 72 benchmark-supported SVs while losing 8, increasing the total number of supported calls from 827 to 891, a net gain of 7.7%. At the same time, unsupported calls rose less (+3.0%), so that the proportion of benchmark-supported calls was slightly increased, from 67.7% (827/1,222) to 68.6% (891/1,298). Because both callsets were filtered identically (with the same decision tree described above), the imbalance between the two private sets is not explained by different filters but by the reference genome (and the liftover of hg38 calls to T2T coordinates). This comparison therefore identifies a larger set of additional, comparatively more reliable calls than the smaller set lost upon switching to T2T workflow.

Additional T2T-private SVs were detected in every cell line, although their relative abundance varied (Fig. 4A; additional settings in Supplementary Fig. S7A). Relative to the number of calls obtained with the standard hg38 workflow, the largest relative additions occurred in COLO829, with four additional calls (15.4% of 26 hg38 calls), HCC1395, with 49 (14.2% of 346), and H1437, with 8 (13.1% of 61). Smaller relative additions occurred in Hs578T, with one additional call (2.9% of 34), and HG008, with one (2.2% of 46). Across all cell lines, the T2T workflow added 107 calls (8.8% of 1,222), of which just HCC1395 contributed 49 (45.8%). These percentages represent the gross additional yield, before accounting for the hg38-private calls lost when switching from the hg38 to the T2T workflow. They also include T2T-private calls whose likely hg38 counterpart could not be lifted to T2T coordinates; accounting for these and for the other unlifted hg38 calls would reduce the aggregate addition to approximately 7.1%, and would lower it most in HCC1395. Benchmark support for the T2T-additional calls varied across cell lines: 100.0% in H2009 (10/10) and 75.0% in H1437 (6/8) but only 25.0% in COLO829 (1/4), while the single additional calls in Hs578T and HG008 were unsupported (0/1 each). Support for T2T-private calls was very similar in aggregate to the corresponding hg38 callset (67.3%, 72/107, versus 67.7%, 827/1,222) but the number of additional calls was small in several cell lines. After subtracting the supported hg38-private calls, the T2T workflow increased the number of benchmark-supported SVs in six of the eight cell lines, with no net change in Hs578T or HG008. Overall, most T2T-additional calls were supported by the benchmark, at a rate similar to that of the calls already detectable with hg38.

Additionally, the long-read benchmark revealed substantial variation not recovered by either hg38 or the T2T short-read workflow. Of its 3,024 SVs, 899 were detected by at least one short-read workflow, whereas 2,125 (70.3%) were absent from both (Fig. 4A). Thus, the benchmark contained approximately 3.36 times as many SVs as its subset recovered by short reads. Conversely, 430 short-read calls were absent from the long-read benchmark; these may include both short-read artefacts and genuine variants excluded by the stringent requirement for agreement between ONT and PacBio. Together, these results show that the T2T-aware Manta workflow recovers additional supported somatic SVs from existing short-read data, while substantial further variation is detected by long-read sequencing under the conditions examined here.

### T2T reveals additional candidate rearrangements in cancer genes across TCGA tumours

We next applied the T2T-aware Manta workflow for identifying somatic SVs to TCGA tumour–normal genomes from LUAD, OV and UCEC. T2T and hg38 calls were filtered using the decision-tree developed from the long-read-supported cell-line SV benchmark. Across the 108 tumours retained after coverage QC (LUAD n = 35, OV n = 63, UCEC n = 10), most coding-consequence SVs calls were shared between workflows, and T2T analysis identified private SVs in all three cancer types (Fig. 4D; additional, genome-wide somatic SVs tallied for every TCGA tumor in Supplementary Fig. S8). T2T-private SVs constituted a median of 6.6**%** of the combined callset (Q1–Q3: 1.3–14.7%), compared with 1.6% (0.0–7.7%) for hg38-private calls and 88.6% (77.6-95.2%) for shared calls. The T2T-private component exceeded the hg38-private component 58 of the 108 tumours. Absolute SV burdens varied substantially between samples, with OV tumours generally carrying more calls than the LUAD and UCEC tumours examined here (median 28 vs 10 and 2 coding SVs per tumour, respectively), as expected from biology of ovarian cancer. The WGS BAM files failing our QC criteria for high/uniform sequencing coverage or for chimeric reads often exhibited low overlap between T2T and hg38 SV calls, and/or unusually high or low SV counts in one of the assemblies (Supplementary Fig. S3).

We then examined whether reference-specific SVs affected known cancer genes. Both workflows identified gene-associated events absent from the other, with T2T-private calls annotated as VEP high-impact affecting genes including *KMT2A, ZNRF3* and *TRAF7 a*nd hg38-private calls affecting genes including *ERBB2* and *MDM4* (Fig. 4E). Overall, 34 cancer genes were affected by T2T-private SVs in 26 of the 108 tumours, compared with 18 genes in 8 tumours for hg38-private SVs. These findings indicate that the differences between workflows extend to candidate alterations in cancer-associated loci. However, overlap with a gene or a VEP high-impact annotation does not automatically establish functional alteration.

Thus, the T2T-aware workflow expanded the set of candidate somatic SVs available for interpretation in primary tumours. As with the TCGA small-variant analysis, these comparisons measure differences in discovery rather than directly assessing accuracy on tumor WGS. While the cell-line benchmark supports the utility of the workflow, the individual reference-specific events require further assessment before they can be considered bona fide variation or functionally consequential.

## Discussion

Our results show that T2T-CHM13 can improve somatic variant discovery from existing short-read cancer genomes when established callers are accompanied by reference-aware refinement of variant calls. By benchmarking Strelka2 and Manta against independent long-read data, we identified additional supported variants and developed filtering strategies suited to the T2T-observed error profiles. The benefits extend beyond accessing sequence absent from hg38: improved genome representation also changes variant recovery within regions shared between assemblies. This extends previous evidence from germline analysis and long-read somatic SV calling that a more complete reference can both recover overlooked variation and reduce artefactual calls [2,4,13].

An immediate application is the reanalysis of archived tumour-normal WGS without additional sequencing. Our TCGA analysis demonstrates that changing the reference and filtering workflow alters the candidate variants available for interpretation, including variants in cancer-associated genes. Additional candidates may be recovered while other calls disappear, particularly for indels. Notably, even with highly accurate long reads, a recent analysis of a hepatocellular carcinoma genome found that ∼9% and ∼7% of small variants were specific to T2T-CHM13 and GRCh38, respectively (Fig 4 in ref. [23]). The similarity to our estimates for coding SNVs in TCGA suggests that reference-dependence of somatic variant detection extends beyond short-read sequencing. Differences in variant calls could influence downstream analyses of mutational processes and candidate drivers, motivating consistent reference and filtering choices when combining cohorts.

Recent personalized-reference studies reveal a broader landscape of somatic variation than can be recovered by conventional reference-based workflows. Near-T2T donor-specific assemblies and haplotype-resolved cancer pipelines have exposed alterations in repetitive and individual-specific sequence, including regions absent from standard references [4,9,15–17,23]. Our approach offers a complementary route for the vast majority of genome sequencing datasets lacking the long-read information needed to construct such assemblies. Nevertheless, an improved reference does not eliminate the information limits of short reads: substantial numbers of long-read-supported SVs in our benchmark remained undetected by either short-read workflow. This underscores the value of long-read sequencing for somatic SV detection, which has been debated [16,20,21,24].

Reference-specific calls also require careful interpretation at individual loci. In a recent pediatric AML case study, an individual-specific pangenome removed false-positive PRSS1 calls, but projecting graph alignments onto hg38 for analysis split a WT1 driver indel into separate calls [18]. These observations illustrate how improved read placement can coexist with difficulties in variant representation and downstream analysis. Indeed, projecting alignments or lifting variants between non-linear or completed references and GRCh38 can alter variant sizes, flip reported variant types, and fragment single complex alterations into clusters of artifactual small-variant calls [3,4,9,13]. In benchmark cancer genomes, such representation discrepancies accounts for false omikli and kataegis mutation clusters, highlighting the need for assembly-native (or graph-native) somatic callers that bypass the projection step entirely [1,9].

Likewise, while our benchmarking suggests good accuracy of variants revealed by T2T, not every T2T-private variant is necessarily genuine or every hg38-private variant erroneous [2,12,16]. For selected disease gene findings, a visual inspection comparison of both alignments and orthogonal validation can help resolve disagreements [1,3,9,18]. To extend our benchmarking going forward, broader evaluation across sequencing depths, ancestries and library preparations will be helpful to establish generalizability. Additional primary-tumour benchmarks would be valuable for assessing reference-specific variants in difficult regions, particularly with long reads available for assembly-supported validation.

Finally, CHM13 represents a single human haplotype. Population pangenomes capture alternative haplotypes at complex loci and can reduce reference bias in short-read variant calling [25]. Early tumour–normal benchmarks have also shown gains in somatic variant detection, including for structural variants [4,26]. A next step is to compare pangenome-based workflows directly with short-read callers tuned for linear T2T, using independent tumour-normal benchmarks to assess sensitivity at low variant allele fractions and false positives at loci with complex germline variation. As population variant catalogues and functional annotations on CHM13 grow [2,27,28], they should also make it easier to distinguish somatic from inherited variation and to interpret alterations recovered from archived cancer genomes.

## Methods

### Benchmark tumour–normal whole-genome sequencing datasets

We used eight tumour–normal cell-line pairs for development and benchmarking of somatic variant calling against the T2T-CHM13 reference genome. Six pairs were derived from the extended CASTLE benchmark panel, comprising H1437, H2009, HCC1395, HCC1937, HCC1954 and Hs578T [6,20], and we included two additional benchmark pairs from other sources, HG008 [22] (https://ftp-trace.ncbi.nlm.nih.gov/ReferenceSamples/giab/data_somatic/) and COLO829 [21]. For each pair, Illumina short-read whole-genome sequencing (WGS) and independent Oxford Nanopore Technologies (ONT) and Pacific Biosciences (PacBio) long-read WGS data were available.

The Illumina reads, where FASTQs were extracted directly from SRA for the CASTLE panel cell lines and from pre-existing BAM files for TCGA samples cases, were independently realigned to GRCh38 (GenBank assembly GCA_000001405.15, no-alt analysis set) and T2T-CHM13 (GenBank assembly GCA_009914755.4) reference using BWA2-MEM version 2.2.1 with default parameters. Subsequent BAM processing comprised duplicate marking and removal with GATK MarkDuplicates, base recalibration with GATK BaseRecalibrator and base quality score recalibration with GATK ApplyBQSR using GATK version 4.2.6.1

### Construction of long-read somatic variant benchmark sets

ONT and PacBio reads from the benchmark tumour–normal pairs were aligned independently to CHM13v2.0 and GRCh38 assemblies, using minimap2 version 2.28-r1209. Both ONT and PacBio data were aligned using default parameters, outputting a SAM file and adding a pipe to convert to BAM, sort the file and finally indexing. Somatic SNVs and indels were called independently from the ONT and PacBio tumour–normal alignments using ClairS [29] version 0.4.0 with *–platform* option “hifi_sequel2” for Pacbio reads and “ont_r10_dorado_sup_5khz” for ONT reads, enabling indel calling with *--enable_indel_calling* option. The rest of the parameters used are the default. ClairS is a long-read somatic small-variant caller based on the Clair3 framework.

We constructed a provisional long-read-supported benchmark (“ground truth”, herein abbreviated GT) by comparing calls obtained independently from the two long-read technologies. A somatic SNV or indel was included in the benchmark when it was detected in both the ONT and PacBio callsets, where it had to be marked as PASS in at least one of ONT or PacBio, and observed quality (QUAL) values over 1.0 in both of them.

Somatic SVs were identified independently from ONT and PacBio tumour–normal data using Severus [20] version 0.1.2, with default parameters. Calls from the two sequencing technologies were reconciled using Truvari [30] version 5.4.0 with the default matching criteria adding the options *–passonly* and –*typeignore*. SVs supported by both long-read technologies were retained as the provisional SV “ground-truth” benchmark.

Because even deep long-read sequencing may not provide a complete catalogue of somatic variation, these sets were treated as high-specificity but potentially incomplete benchmarks. Thus, our interpretation is that short-read calls that are supported by the long-read GT are *bona fide* true-positives (TP), while the calls that are not present in the GT are considered provisional false-positives (FP), given the caveat that not every unmatched short-read call is necessarily biologically false. Calls present in long-read GT but absent in short-read data are proper false-negatives (FN).

### Representation of benchmark variants across reference assemblies

Long-read call GT variants and short-read calls were compared between GRCh38 and CHM13/T2T coordinates as follows. The long-reads were aligned and called against the T2T reference genome, while the short-reads were aligned and called against the hg38 and the T2T references, and the hg38 reads were lifted over to the T2T reference using picard LiftoverVcf tool for SNVs and Indels and run with the default parameters. Variants that could not be lifted were fully discarded and did not figure in the counts. For 60% purity 54,572/488,096 SNVs (11.2%) and 5,164/42,209 indels (12.2%) were not lifted and for 90% purity 63,467/538,887 (11.8%) SNVs and 7,240/55,219 indels (13.1%) were not lifted. We defined “shared” (between hg38 and T2T) somatic SNVs as those sharing the same genomic coordinate after liftover and the same reference and alternate alleles, the “shared” indels were required to have the same parameters as for SNVs: genomic coordinates (CHR and POS), reference and alternate alleles, while the remaining variants were “hg38-private” or “T2T-private”. For SVs, we applied the liftoverSV tool [31], and classified the variants into shared or T2T/hg38-private using the Truvari bench tool with default parameters and adding the condition of *–sizemin 0.* Each count considers SV events and not VCF records since the BNDs are previously resolved to match the same benchmark event. With this tool we were able to map to T2T coordinates an aggregate of 4524 calls out of 4715 (191 calls; 4.1% were unmapped) for 60% purity benchmark, and 5508 out of 5741 (233 calls; 4.1% were unmapped) for 90% purity.

### Somatic SNV and indel calling with Strelka2

Somatic SNVs and indels were called from each Illumina tumour–normal cell line pair using Strelka2 version 2.9.10 [8], independently for the GRCh38-aligned and T2T-CHM13-aligned short read data. Apart from the reference genome and the modifications described below, equivalent calling settings were used for both assemblies. Same settings were applied to cancer genomes.

Strelka2 performs empirical variant scoring (EVS) as the final stage of its somatic-calling workflow [8]. In brief, the standard somatic EVS models are random-forest classifiers that integrate features not completely captured by the underlying generative variant model, including model-based somatic variant quality, mapping quality, tumour allele fraction, strand and read-position biases, tumour–normal allele-count relationships and filtered-read fractions; the indel model additionally incorporates local repeat and sequence-context features[8]. We modified the Strelka2 workflow to retain/export the EVS predictor variables for individual somatic calls, by the command-line option --reportEVSFeatures.

We initially retained somatic variants passing the standard Strelka2 EVS filtering used in our pipeline, corresponding to EVS scores ≥7 for SNVs and ≥6 for indels. The custom filtering described below was therefore applied as a second-stage classifier, such that accepted variants formed a subset of the Strelka2 default EVS-passing calls.

### T2T-EVS-RF (Random Forest) refinement of Strelka2 calls

To improve discrimination of reliable somatic calls following alignment to T2T-CHM13, we trained additional random-forest classifiers (“T2T-EVS-RF”), separately for SNVs and indels. Candidate Strelka2 calls were matched to the ONT/PacBio benchmark described above. Calls matching a benchmark ground-truth variant were assigned a positive label, whereas benchmark-unmatched calls were assigned an operational negative label for RF model training. We note that some negatives may be genuine variants missed by the long-read benchmark variants called by ClairS. Somatic calls in the long-read benchmark are not uniformly reliable: in each cell line, some regions carry large excesses of calls that are strongly enriched for common population variants, indicating inherited variants miscalled as somatic. These regions are megabase-scale, private to each cell line, and coincide with structurally variant regions in the healthy-cell genome, which the CASTLE benchmark itself excludes from its high-confidence set [6]. We removed them by flagging 50 kb tiles for each cell line in which GT calls overlapping the ColorsDB v1.2.0 [28] common-variant list (MAF ≥ 1%) exceed 40 per Mb as well as their immediately flanking tiles. Variants falling in these regions were subsequently removed from the GT as well as training and testing sets.

The RF predictors included the somatic EVS features exported by Strelka2 together with some additional T2T reference-specific features that we added. These included: (i) Umap alignability/mappability metrics (36/100/150mer) recalculated for T2T-CHM13 that were downloaded from http://hgdownload.soe.ucsc.edu/gbdb/hs1/hoffmanMappability/ [32] and converted to binary features (unique mappability = 1). Additionally, two PanMask regions (chm13.pm151a-v2, chm13.pm401a-v1) were used (binary features, inside/outsdide masked regions) [33]; and (ii) binary features indicating overlap with loci of common population SNVs and indels variants (2 tiers: common MAF ≥ 1%, and low-frequency (0.2% ≤ AF < 1%).) from the long-read population database ColorsDB release v1.2.0 [28], and ±2 neighboring nucleotides near each variant. The latter were intended to provide panel-of-normals-like information and identify loci at which apparent somatic calls may instead reflect recurrent germline variation or mapping ambiguity. We additionally included features with regional density (at 0.5/5/50/500 kb, 50% overlapping windows)) of putative-artefact SNV and indel calls that were not supported in long-read calls, denoting loci with higher baseline chance of artefacts. Briefly, for each cell line, we calculated the density of putative artefacts across windows, then calculated an artefact trimmed mean (removing the highest and lowest values per window across cell lines). We generated all these additional EVS features only for the T2T assembly; the model is not intended for use on hg38.

Random forests were trained using tool randomForest version 4.7-1.2, with 500 trees, no class weighting, and otherwise default parameters. Training and evaluation data were separated: all T2T native variants on chr1 were used for testing. For training, only non-chr1 T2T native variants that additionally do not overlap with variants in the CHM13 lifted were used (we trained only on variants that are uniquely detected by CHM13 alignment/calling). The RF was trained exclusively from CHM13 calls, and is intended for use only on the T2T reference, and the variant calls accuracy benchmarks in Fig. 1 have the T2T-EVS-RF applied only to T2T calls; the hg38 calls were filtered using the standard Strelka2 EVS scores.

Precision and recall were calculated against the provisional long-read benchmark ground truth, in held-out data. Three operating thresholds were selected from the precision–recall curve by maximizing the (F_beta) score for beta=0.5, 1 and 2, respectively, using the standard formulae. Unless otherwise indicated, downstream analyses used the F2 threshold as the “permissive” setting; the F1 and F0.5 thresholds are offered in the T2T-EVS-RF as higher-precision (“balanced”) and highest-precision (“stringent”) alternatives, respectively. Random Forest feature importance was quantified using MeanDecreaseAccuracy computed on out-of-bag samples by randomForest itself with the importance = TRUE parameter during training.

### Comparison of GRCh38 and T2T-CHM13 small-variant calls

For generating ground-truth calls, and for benchmarking short read data calls in hg38 and T2T, the cell line WGS were considered in the 90% purity and 60% varieties, obtained by mixing reads from the normal WGS into the tumor WGS. All the BAM files for all the cell lines were generated for 90% and 60% purity mixes, starting from the 100% purity files. They were obtained given the coverage of both BAM files. The generated files were the 54x coverage Tumor and 6x coverage Normal for 90% purity and the 36x coverage Tumor and 24x coverage Normal for 60% purity and *samtools merge* version 1.18 was used to mix both BAMs. The main benchmark SNV/indel data for each cell line was the mixture of the 90% purity and 60% purity variants, where if a variant was present in both sets, we chose one purity level at random, preserving the EVS features derived from that purity. We also benchmarked by purity-levels, separately.

For each benchmark cell line pair, filtered somatic SNVs and indels were classified as shared between GRCh38 and T2T, GRCh38-specific, or T2T-specific using matching by exact genomic coordinate (CHR and POS) and the same reference and alternate allele for both SNVs and indels. Each category was independently intersected with the long-read-supported benchmark to quantify the proportion of calls supported by orthogonal sequencing. Indels were left-normalized to keep a standardized format for fair comparison. To distinguish improvements attributable to newly represented sequence from improvements within regions already represented in GRCh38, calls were stratified according to whether their loci occurred in genomic regions syntenic between GRCh38 and T2T-CHM13 (regions obtained from [2]) or in reference-specific/non-syntenic sequence. Calls were additionally stratified according to the T2T-specific alignability metric described above, using GEM tool methodology with 75bp sequence windows and considering 1.0 as perfect alignability and regions under 1.0 as low alignability regions.

### Structural variant calling and filtering

Somatic SVs were called from the Illumina tumour–normal alignments using Manta version 1.6.0 [19] with its standard somatic tumour–normal workflow and otherwise default parameters. Manta integrates paired-read and split-read evidence with local assembly and assigns a somatic quality score (SomaticScore); its default somatic filter uses a score threshold of 30 [19].

Manta SV calls from the eight benchmark pairs were matched against the Severus ONT/PacBio benchmark using Truvari version 5.4.0 [30], and default parameters including *–sizemin 0* as matching parameter. Each call was labelled as long-read-supported or unsupported and used to investigate additional predictors of call reliability. Candidate features included Manta SomaticScore (SS), SV class, split-read (SR) and paired-read (PR) support (read counts in the tumor sample) and the ratio of the two. To this we added descriptors of SV clustering: the distances to the nearest SV and second-nearest called SV breakend (features ND, ND2) were added for BND calls, however these features were finally not used in the filtering.

A simple decision-tree classifier for SVs, distinguishing whether an SV was supported in long-read calls, was trained on T2T-private SV calls and T2T/hg38 supported calls using the 100% tumour purity samples. Decision tree was fitted on all eight cell lines, using rpart with parameters maximum depth left at the rpart default of 30 (tree size instead controlled by the complexity parameter cp = 0.005, minsplit = 10, minbucket = 3, and cost-complexity pruning via 10-fold cross-validation) and symmetric 1:1 misclassification loss (FP cost = FN cost = 1). For purposes of training the decision tree, the SV calls where the split reads (SR) count was not reported or SR=0 were removed from the training dataset, while all the other calls (SR≥1) were retained. The resulting rules were represented as a deterministic post-filter for Manta T2T calls. Before classification, all SV calls were required to have non-zero split-read support (SR ≥ 1, otherwise they are dropped), so that the PR/SR ratio used by the tree is defined. Deletions (DEL), duplications (DUP) and inversions (INV) were retained when SomaticScore ≥ 45. Insertions (INS) and breakend calls (BND) were retained when SomaticScore ≥ 60 and PR/SR ≥ 1.2.

Robustness of the decision rules was evaluated using leave-one-cell-line-out (LOCO) analyses, in which the decision tree was refitted eight times, each time excluding all variants from one benchmark cell line. The final SV filtering tree, consisting of rules described above, was made on all 8 cell lines considered jointly and was used to filter both T2T and hg38 calls.

### TCGA whole-genome sequences selection and analysis

To evaluate reference-dependent somatic calling in primary tumours, we analysed matched tumour–normal WGS from The Cancer Genome Atlas (TCGA) for lung adenocarcinoma (LUAD), ovarian serous cystadenocarcinoma (OV) and uterine corpus endometrial carcinoma (UCEC), obtained through the NCI Genomic Data Commons (GDC) under dbGaP authorization. We randomly selected WGS for download from these 3 cancer types, and the final dataset comprised 39 LUAD, 63 OV and 10 UCEC tumour–normal pairs of WGS. We additionally imposed selection criteria based on quality-control metrics for WGS BAMs available via GDC Data Portal, derived from hg38 alignments.

The current analysis retained samples for which at least 40% of the normal genome BAM and at least 40% of the tumour genome were covered at ≥30×, determined using the hg38 alignment. This enforces depth of coverage and also uniformity, and results in 108 retained tumor samples across TCGA-LUAD, TCGA-OV and TCGA-UCEC). We noticed that BAMs with lower coverage result in implausibly high numbers of Strelka SNV/indel calls or Manta SV calls discordant between hg38 and T2T, and therefore we instated these thresholds for BAM coverage. We also considered filtering the chimeric reads, i.e. pairs whose two mates align to different chromosomes, which typically arise from library-preparation artefacts, DNA degradation or contamination and can mimic rearrangements. Using the proportion of reads in such pairs from the GDC alignment QC metrics, with thresholds of ≤ 4% in the tumour and ≤ 3% in the matched normal, 12 of the 108 cases passing the coverage filter would have been excluded (11 because of the normal and one because of the tumour). However, these cases showed T2T–hg38 SNV/indel concordance within the range of the remaining cases (all ≥ 55.6% shared variants), so this filter was not applied. The TCGA sample IDs and relevant QC criteria from Genomic Data Commons are provided in Supplementary Table S2.

Sequence reads were realigned independently against GRCh38 and T2T-CHM13 using the same BWA2-MEM workflow as for the benchmark cell-line samples. Somatic SNVs and indels were called using Strelka2 and filtered using the T2T-EVS-RF at the F2 threshold. SVs were called using Manta and filtered using the same decision tree-rules as described above for the cell lines benchmark.

Because orthogonal long-read sequencing was not available for the TCGA samples, analyses compared the numbers and properties of GRCh38-private, T2T-CHM13-private and hg38+T2T shared SV calls, as well as the genes whose coding regions were affected by SNVs/ID, or SVs. These coding regions variants were obtained by excluding SnpEff non-coding impacts for SNVs and indels: intergenic_regions, intron_variant, intragenic_variant, downstream_gene_variant, non_coding_transcript_exon_variant. VEP Impact annotations were used to filter these coding regions in SVs, keeping the variants that have at least one entry with HIGH or MODERATE impacts. The fraction of T2T calls in comparison to the total amount of calls is shown as a percentage in Figure 2A and it is calculated as %T2T-private = 100 x T2T-private calls / (hg38-private + shared + T2T-private).

### Functional annotation of SNV and indel variants

SNVs and indels were functionally annotated using SnpEff v5.2f with gene/transcript annotations from ENSEMBL and RefSeq for both hg38 and T2T using version GRCh38.86 for hg38 and version chm13v2.0 for T2T. Structural variants were assigned to genes according to VEP version 115.2 and using the ENSEMBL database. Reference-specific variants were analysed separately to identify genes recurrently affected by T2T-CHM13-specific or GRCh38-specific somatic variation. Known cancer genes were defined according to COSMIC Cancer Gene Catalog (GRCh38 - v105) and MutPanning cancer genes. Impactful variants are those altering gene coding regions.

For SNVs and indels, for each gene, only the annotation on its canonical transcript was used (MANE Select, mapped to T2T through the CAT/Liftoff annotation, else the longest-CDS transcript), giving each variant one impact class per gene. The panel (Fig. 3B) includes COSMIC Cancer Gene Census genes reported as significantly mutated by MutPanning in lung, endometrial or ovarian cancer (FDR ≤ 0.25), and shows a gene when at least two tumours carry a HIGH or MODERATE impact private variant in it, in either column; the gene is then drawn in both columns. Bubbles give the number of tumours with at least one private variant of each SnpEff impact class (HIGH, MODERATE, LOW), counting each tumour once and pooling SNVs and indels. Genes are ordered by an impact score, log2[(#HIGH + #MODERATE + 0.5) / (#LOW + 0.5)], computed from T2T-private tumour counts for each cohort and for all cohorts pooled. A side panel shows the CDS length of the canonical transcript.

Lollipop plots (Supplementary Fig. S5). For the driver genes shown in Fig. 3B, i.e. Cancer Gene Census core genes that MutPanning calls significant, carrying reference-private HIGH or MODERATE impact variants in at least two tumours, individual mutations from the 108 tumours passing the coverage threshold were plotted along the protein of the gene’s canonical transcript. The canonical transcript was MANE Select, or the transcript with the longest coding sequence when no MANE match was available. Variants were placed at the amino-acid position reported by SnpEff; splice-site variants without a protein position were placed at the codon of their cDNA position, and variants without a coding position (UTR or non-coding) were omitted. T2T calls are drawn above the protein and hg38 calls below it, with private variants as filled circles and shared variants as open circles on both sides. Lollipop height is the number of tumours carrying the variant, colour indicates the consequence, and labels give the protein change, or the cDNA change for splice-site variants without a protein position. Pfam domains of the same transcript were retrieved from Ensembl.

### SV variants matching and comparison across references

For SVs, private calls were taken from the truvari comparison: T2T-private SVs are T2T calls without an HG38 match (truvari false negatives) and HG38-private SVs are HG38 calls, lifted over to T2T, without a T2T match (false positives). An event with any record matched by truvari was treated as shared, even when one of its records (e.g. one breakend mate) was left unmatched. Deletions and duplications longer than 50 kb were outside truvari’s default size range and were not compared. SVs were annotated with VEP v115: T2T calls on T2T-CHM13, and HG38 calls on GRCh38 (Ensembl 115) before liftover. Only annotations on each gene’s canonical transcript were used: MANE Select v1.5, located on T2T by gene symbol and identical coding structure (GRCh38 annotations were matched to MANE Select by transcript ID), else Ensembl canonical, else the transcript with the longest CDS. Annotations whose canonical transcript did not lie on the SV’s chromosome within 5 kb of the SV in T2T coordinates were discarded, because VEP also reported genes at the same coordinates on other chromosomes.

### Annotation of SV effects on genes

A gene was considered affected when the SV overlapped its canonical transcript; a breakpoint inside the gene was not required, and upstream, downstream and intergenic annotations were discarded. Each SV–gene pair was assigned one class: whole-gene deletion (transcript ablation), partial deletion (a deletion truncating the transcript or with a coding or splice-site consequence), whole-gene duplication (transcript amplification), partial duplication (defined like a partial deletion), breakpoint (a breakend inside the transcript, an inversion with a breakpoint inside the transcript or a coding consequence, or an insertion into coding sequence) or non-disruptive (a deletion, duplication or insertion without a coding, splice-site, truncation or elongation consequence, such as one confined to introns or UTRs, or an inversion containing the whole gene). All classes except non-disruptive were considered high-impact. The two mate records of a breakend junction were counted as one event, each breakend annotated at its own position, and an event with breakends in two genes counted for both.

The panel (Fig. 4E) includes every gene of the COSMIC Cancer Gene Census (CGC v105, 770 genes) in which at least one tumour carries a high-impact private SV, in either column, with all cohorts pooled (23 genes: 16 with T2T-private and 7 with HG38-private high-impact SVs); each gene is drawn in both columns. Bubbles show the number of tumours with at least one private SV of each class, counting each tumour once and pooling SV types. Genes are ordered by log2[(#disruptive + 0.5) / (#non-disruptive + 0.5)], where #disruptive is the sum of tumour counts in all high-impact classes except whole-gene duplication (a copy gain of an intact gene, shown but not scored), with ties broken by the number of tumours and then gene name. The score is computed from T2T-private SVs only (per cohort in the per-cohort panels, all cohorts pooled in the pooled panel) before the gene filters, so a gene without a scored T2T-private SV scores 0. Side panels show the CDS length and the genomic span (transcript start to end, including introns) of the canonical transcript.

## Data and Code availability

The results published here are in whole or part based upon data generated by the TCGA Research Network and obtained through the database of Genotypes and Phenotypes (dbGaP) under accession number phs000178, accessed via the NCI Genomic Data Commons (GDC).

Whole-genome sequencing data from eight tumour–normal cell-line pairs were obtained from previously published datasets. Six pairs (H1437, H2009, HCC1395, HCC1937, HCC1954 and Hs578T) were obtained from the extended CASTLE benchmark panel [6,20], with Illumina sequencing reads retrieved from the NCBI Sequence Read Archive (SRA). Data for the HG008 pancreatic cancer cell line and its matched normal were obtained from the Genome in a Bottle (GIAB) Consortium [22] (https://ftp-trace.ncbi.nlm.nih.gov/ReferenceSamples/giab/data_somatic/), and data for the COLO829 melanoma cell line and its matched normal [21] were obtained from SMaHT Data Portal https://data.smaht.org/data/benchmarking/COLO829

Code developed in this study, including T2T variant call refinement tools for SNV and indels, is available via Zenodo at https://doi.org/10.5281/zenodo.25157847

## Acknowledgments

Group of F.S. was supported by an ERC Consolidator Grant “STRUCTOMATIC” (101088342), Horizon2020 RIA project “DECIDER” (965193), Horizon Europe project “LUCIA” (101096473), Spanish government project “REPAIRSCAPE”, CaixaResearch project “POTENT-IMMUNO” (HR22-00402), a Novo Nordisk Fonden “Start Package” grant, the Danish Cancer Society grant “AI-DRIVERS”, a DFF Project2 (5243-00072B), the SGR funding of the Catalan government, and the Severo Ochoa Centers of Excellence award to the IRB Barcelona. LLM tools were used for language editing of manuscript text, for assisting in literature research, and for generating the schematic illustration in Fig 1a.

## Notes

https://doi.org/10.5281/zenodo.25157847

### Competing Interest Statement

The authors have declared no competing interest.

