## Supplementary Figures S1-S9 for "Revisiting cancer genomes with T2T-aware somatic variant calling"

### Supplementary Figures for Modrego-Bravo*, Munteanu*, Naro & Supek (2026)

A

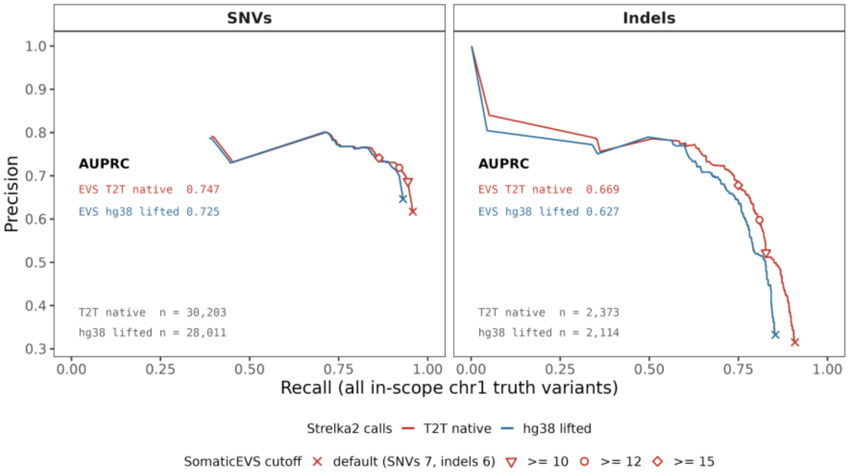


B

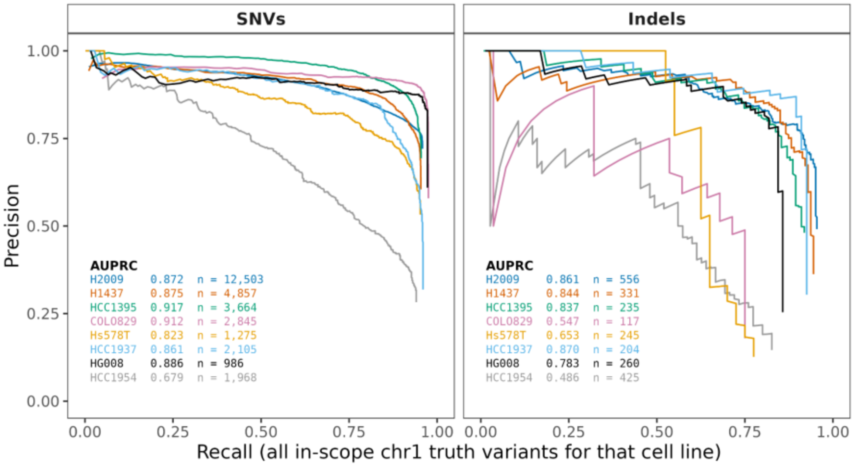


C

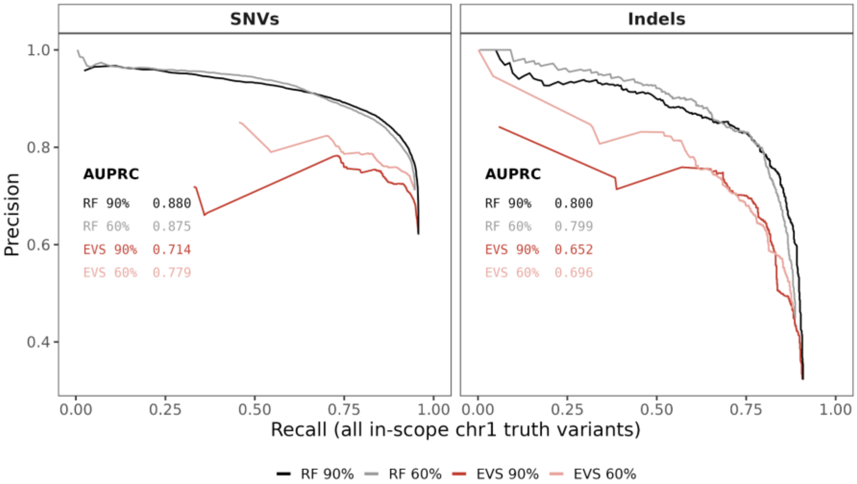

**Supplementary Figure S1. Evaluating accuracy of SNV and indel calls on hg38 versus T2T assembly, including our Random Forest post-filtering.** Precision-recall curves for somatic SNVs (left) and indels (right) based on Strelka2 calls on chromosome 1. Unless indicated, curves include calls pools across eight tumour-normal cell times at 60% and 90% purity. Recall is measured against all chr1 ground truth variants, including those not called with Strelka2. **(A)** Comparison of T2T-native (red) and T2T-lifted (blue) calls at different SomaticEVS thresholds, marked by symbols. **(B)** Comparison of T2T-native RF-filtered calls across eight cell lines; n indicates the number of distinct PASS calls on chr1 per cell line, pooling 60% and 90% purities. **(C)** Comparison of the Random Forest post-filter (T2T-EVS-RF, here labelled RF: black for 90%, grey for 60%) with Strelka2's SomaticEVS score (EVS: red for 90%, pink for 60%) across two purities, treated separately.

A

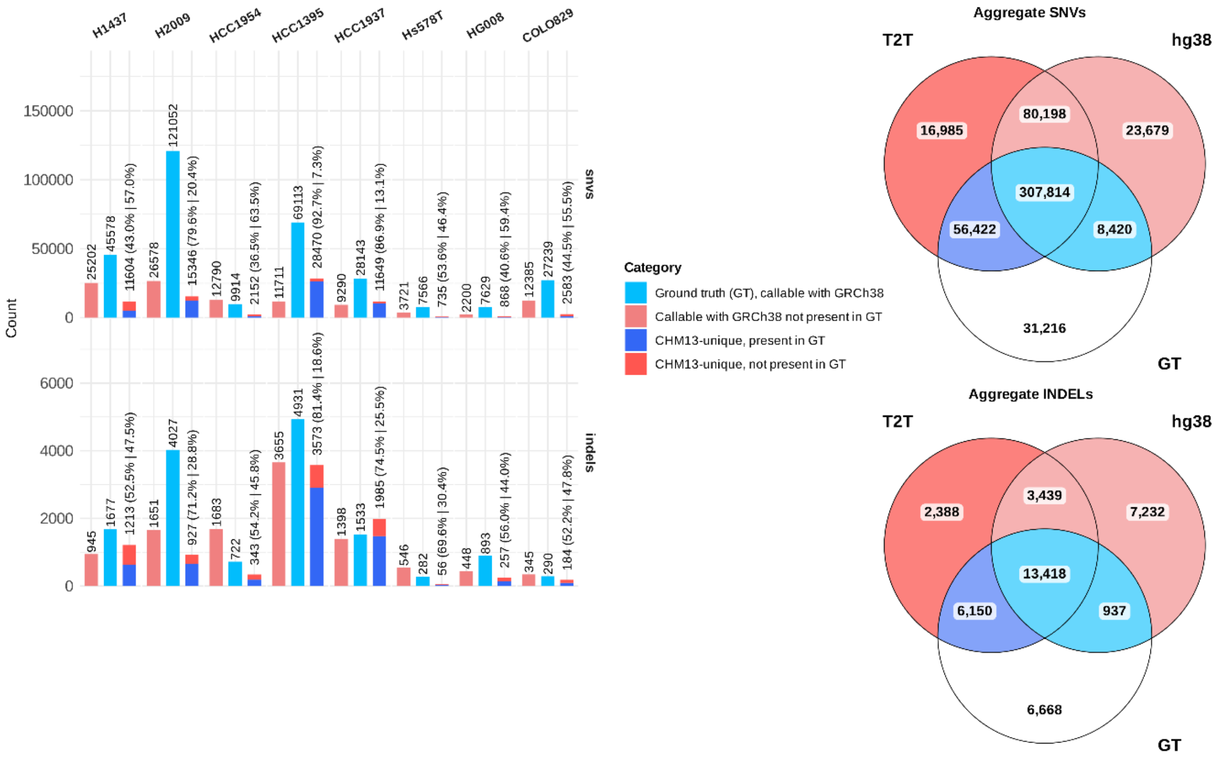

H1437
H2009
HCC1954
HCC1395
HCC1937
Hs578T
HG008
COLO829
Count
snvs
150000
100000
50000
0
25202
45578
11604 (43.0% | 57.0%)
26578
121052
15346 (79.6% | 20.4%)
12790
9914
2152 (36.5% | 63.5%)
11711
69113
28470 (92.7% | 7.3%)
9290
28143
11649 (86.9% | 13.1%)
3721
7566
735 (53.6% | 46.4%)
2200
7629
868 (40.6% | 59.4%)
12385
27239
2583 (44.5% | 55.5%)
indels
6000
4000
2000
0
945
1677
1213 (52.5% | 47.5%)
1651
4027
927 (71.2% | 28.8%)
1683
722
343 (54.2% | 45.8%)
3655
4931
3573 (81.4% | 18.6%)
1398
1533
1985 (74.5% | 25.5%)
546
282
56 (69.6% | 30.4%)
448
893
257 (56.0% | 44.0%)
345
290
184 (52.2% | 47.8%)
Category
Ground truth (GT), callable with GRCh38
Callable with GRCh38 not present in GT
CHM13-unique, present in GT
CHM13-unique, not present in GT
Aggregate SNVs
T2T
hg38
16,985
80,198
23,679
307,814
56,422
8,420
31,216
GT
Aggregate INDELs
T2T
hg38
2,388
3,439
7,232
13,418
6,150
937
6,668
GT

B

#### 60% purity

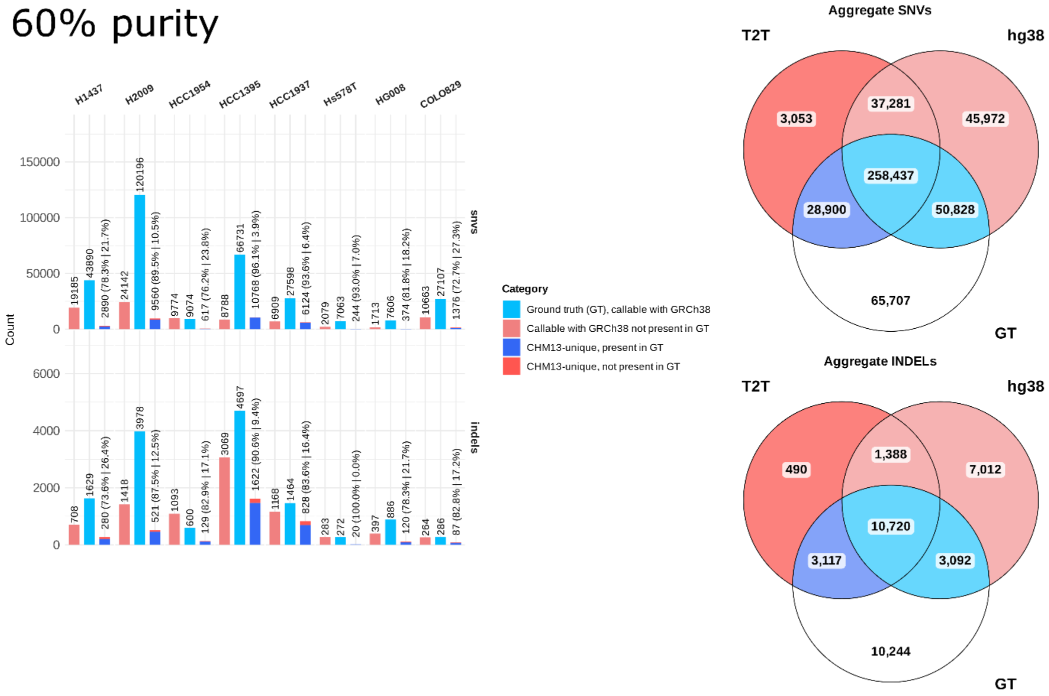


#### 90% purity

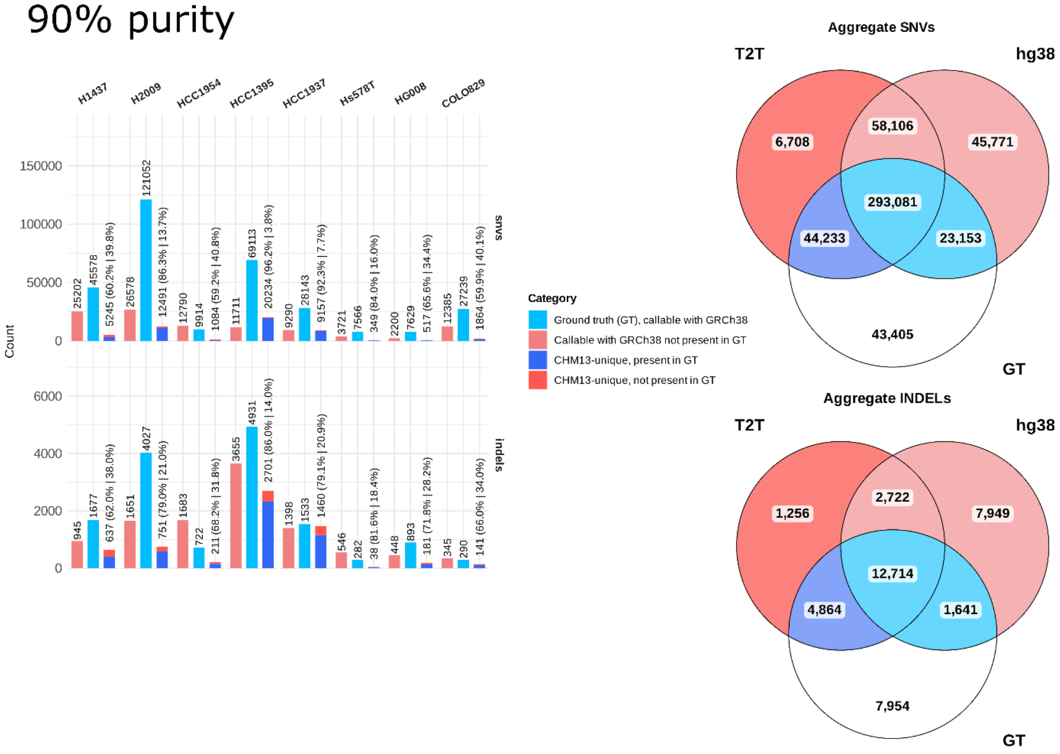

C

#### 60% purity

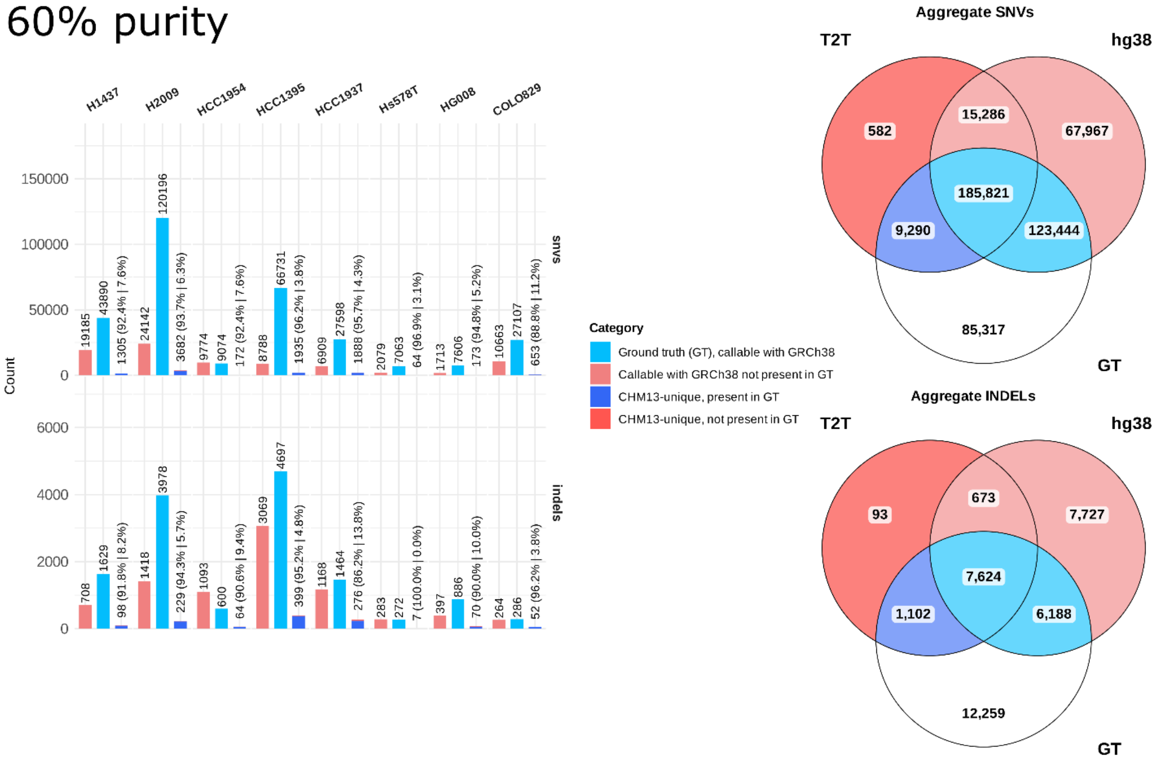



#### 90% purity

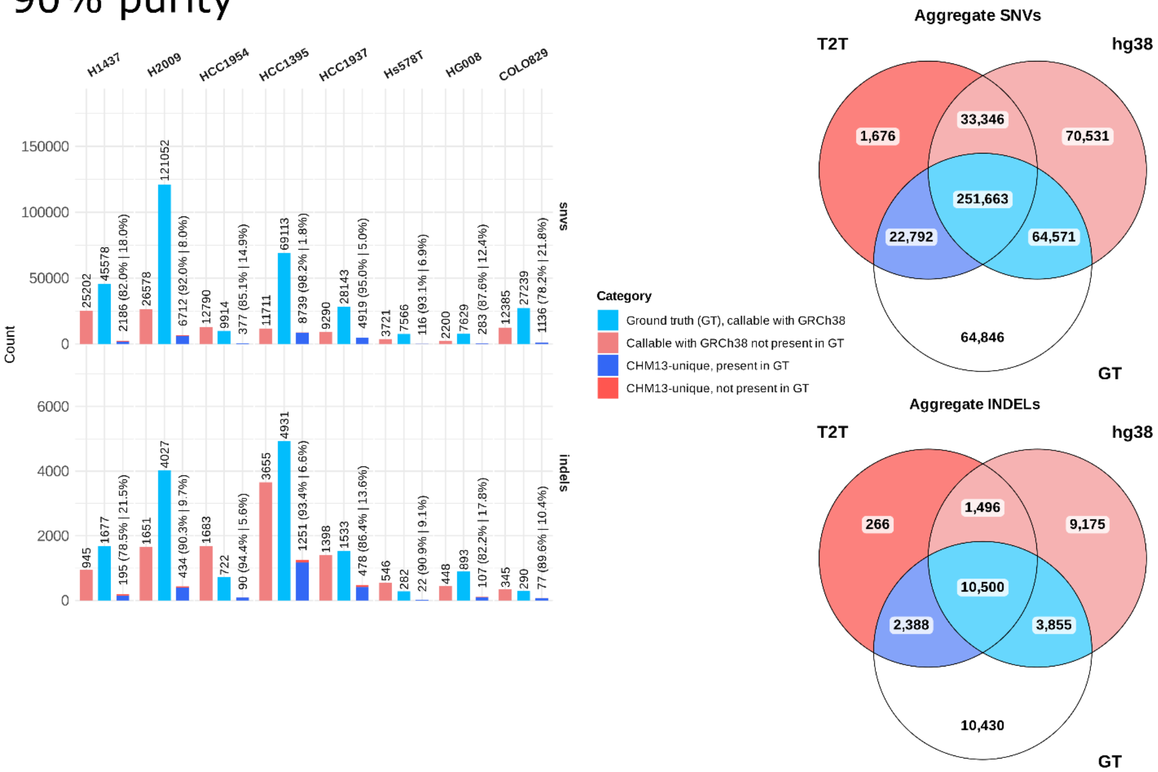

D

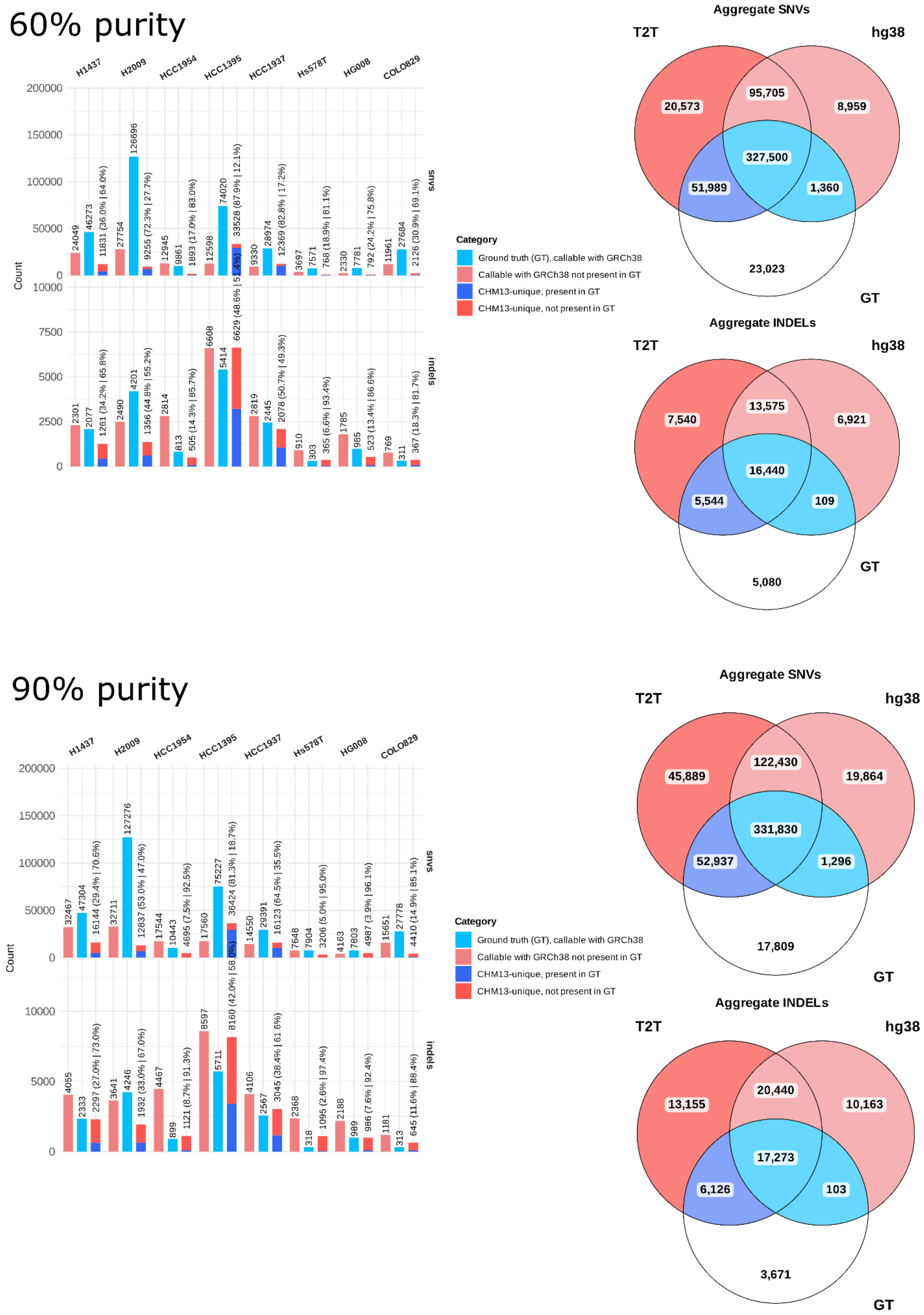

60% purity
H1437
H2009
HCC1954
HCC1395
HCC1937
Hs578T
HG008
COLO829
Count
snvs
200000
150000
100000
50000
0
24049
46273
11831 (36.0% | 64.0%)
27754
126696
9255 (72.3% | 27.7%)
12945
9861
1893 (17.0% | 83.0%)
12598
74020
33528 (87.9% | 12.1%)
9330
28974
12369 (82.8% | 17.2%)
3697
7571
768 (18.9% | 81.1%)
2330
7781
792 (24.2% | 75.8%)
11961
27684
2126 (30.9% | 69.1%)
indels
10000
7500
5000
2500
0
2301
2077
1261 (34.2% | 65.8%)
2490
4201
1356 (44.8% | 55.2%)
2814
813
505 (14.3% | 85.7%)
6608
5414
6629 (48.6% | 51.4%)
2819
2445
2078 (50.7% | 49.3%)
910
303
365 (6.6% | 93.4%)
1785
985
523 (13.4% | 86.6%)
769
311
367 (18.3% | 81.7%)
Category
Ground truth (GT), callable with GRCh38
Callable with GRCh38 not present in GT
CHM13-unique, present in GT
CHM13-unique, not present in GT
Aggregate SNVs
T2T
hg38
GT
20,573
95,705
8,959
327,500
51,989
1,360
23,023
Aggregate INDELs
T2T
hg38
GT
7,540
13,575
6,921
16,440
5,544
109
5,080
90% purity
H1437
H2009
HCC1954
HCC1395
HCC1937
Hs578T
HG008
COLO829
Count
snvs
200000
150000
100000
50000
0
32467
47304
16144 (29.4% | 70.6%)
32711
127276
12837 (53.0% | 47.0%)
17544
10443
4695 (7.5% | 92.5%)
17560
75227
36424 (81.3% | 18.7%)
14550
29391
16123 (64.5% | 35.5%)
7648
7904
3206 (5.0% | 95.0%)
4163
7803
4987 (3.9% | 96.1%)
15651
27778
4410 (14.9% | 85.1%)
indels
10000
5000
0
4055
2333
2297 (27.0% | 73.0%)
3641
4246
1932 (33.0% | 67.0%)
4467
899
1121 (8.7% | 91.3%)
8597
5711
8160 (42.0% | 58.0%)
4106
2567
3045 (38.4% | 61.6%)
2368
318
1095 (2.6% | 97.4%)
2188
989
986 (7.6% | 92.4%)
1181
313
645 (11.6% | 88.4%)
Category
Ground truth (GT), callable with GRCh38
Callable with GRCh38 not present in GT
CHM13-unique, present in GT
CHM13-unique, not present in GT
Aggregate SNVs
T2T
hg38
GT
45,889
122,430
19,864
331,830
52,937
1,296
17,809
Aggregate INDELs
T2T
hg38
GT
13,155
20,440
10,163
17,273
6,126
103
3,671

E.

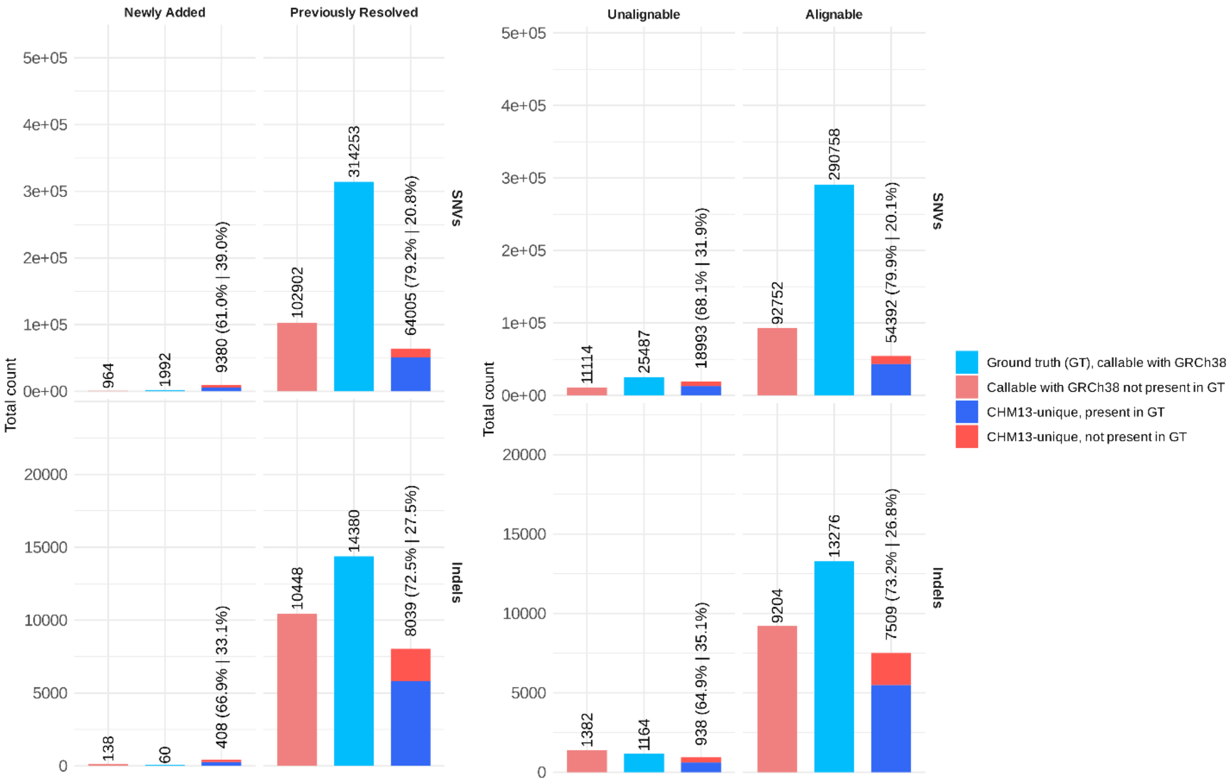


**Supplementary Figure S2. Somatic SNVs and indels in the eight cancer cell lines.** For each variant type, the first bar shows GRCh38 calls absent from the GT, whether or not they were also called against T2T-CHM13; the second, GT variants detected by GRCh38 calls; and the third, variants called against T2T-CHM13 but not GRCh38 (CHM13-unique), split into those present in the GT (blue) and absent from it (red). The label above the third bar gives the number of CHM13-unique calls, followed by the percentages present in and absent from the GT. Effect of tumour purity and of the variant filters on the comparison. Each set shows counts per cell line for SNVs (top) and indels (bottom), alongside Venn diagrams of the T2T-CHM13 calls (T2T), GRCh38 calls (hg38) and GT variants, summed over the eight cell lines. **(A)** 90% purity, with T2T-CHM13 calls filtered by the Random Forest classifier at the F2-optimised threshold. **(B)** 60% and 90% purity, F1-optimised threshold. **(C)** 60% and 90% purity, F0.5-optimised threshold. In **(A)–(C)**, GRCh38 calls were kept if they passed Strelka2 filters (FILTER = PASS) and had SomaticEVS ≥ 12. **(D)** 60% and 90% purity, with no Random Forest or SomaticEVS filtering: all PASS calls from both references. Venn regions are coloured as the bar segments; the white region (GT variants detected by neither workflow) is not shown in the bars. **(E)** Counts summed over the eight cell lines for SNVs (top) and indels (bottom) at 90% tumour purity, with T2T-CHM13 calls filtered at the F2-optimised Random Forest threshold and GRCh38 calls filtered by PASS and SomaticEVS ≥ 12, split by genomic region. Left: regions of T2T-CHM13 without synteny to GRCh38 (newly added; 238.0 Mb, 7.6% of the genome) versus the rest of the genome (previously resolved). Right: regions of low 75-mer GEM mappability, i.e. not uniquely mappable (unalignable; 531.2 Mb, 17.0% of the genome), versus the rest of the genome (alignable).

A

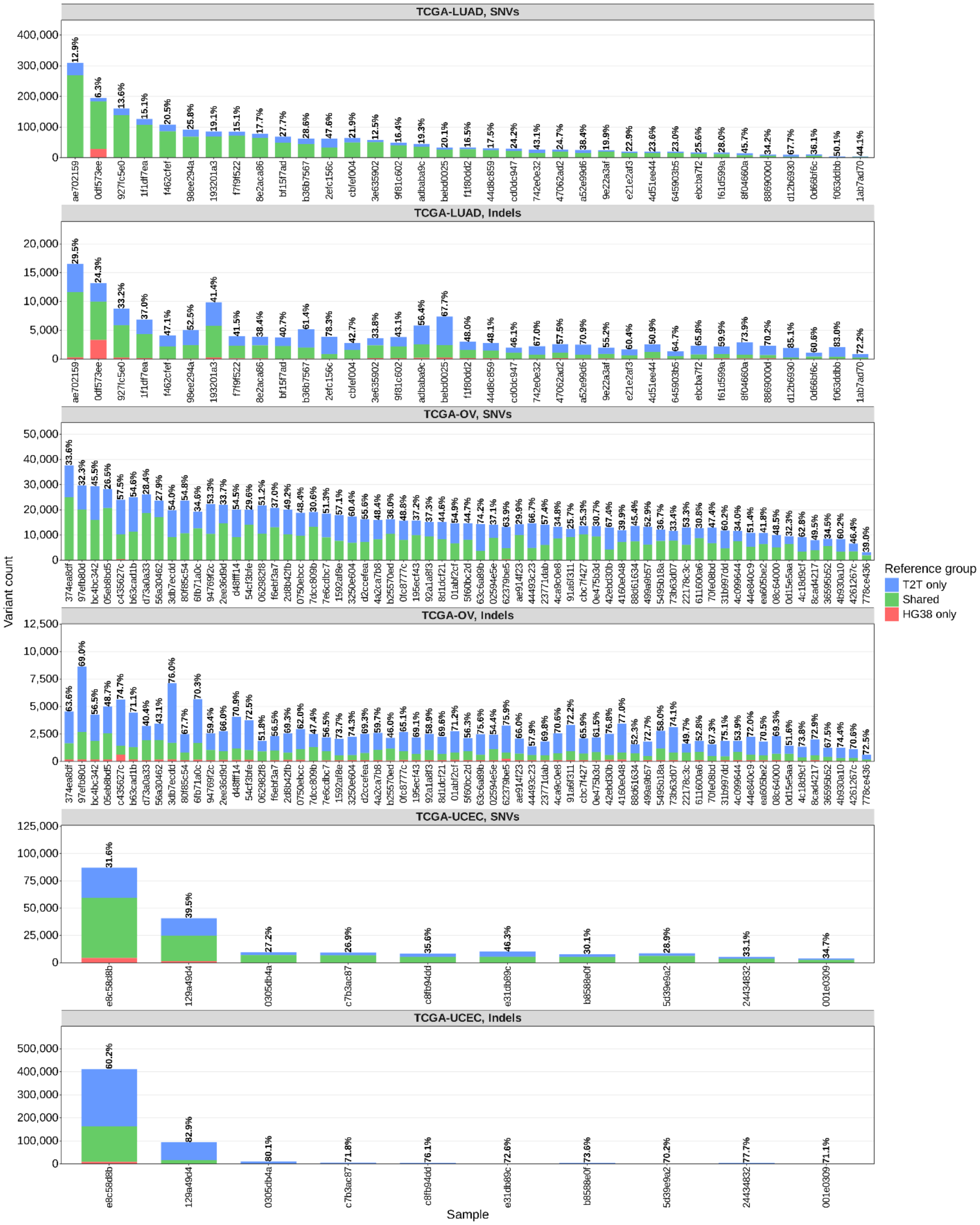

Variant count
TCGA-LUAD, SNVs
400,000 300,000 200,000 100,000 0
12.9% 6.3% 13.6% 15.1% 20.5% 25.8% 19.1% 15.1% 17.7% 27.7% 28.6% 47.6% 21.9% 12.5% 16.4% 19.3% 20.1% 16.5% 17.5% 24.2% 43.1% 24.7% 38.4% 19.9% 22.9% 23.6% 23.0% 25.6% 28.0% 45.7% 34.2% 67.7% 36.1% 50.1% 44.1%
ae702159 0df573ee 927fc5e0 1f1df7ea f462cfef 98ee294a 193201a3 f7f9f522 8e2aca86 bf15f7ad b36b7567 2efc156c cbfef004 3e635902 9f81c602 adbaba9c bebd0025 f1f80dd2 44d8c859 cd0dc947 742e0e32 47062ad2 a52e99d6 9e22a3af e21e2af3 4d51ee44 645903b5 ebcba7f2 f61d599a 8f04660a 8869000d d12b6930 0d66bf6c f063ddbb 1ab7ad70
TCGA-LUAD, Indels
20,000 15,000 10,000 5,000 0
29.5% 24.3% 33.2% 37.0% 47.1% 52.5% 41.4% 41.5% 38.4% 40.7% 61.4% 78.3% 42.7% 33.8% 43.1% 56.4% 67.7% 48.0% 48.1% 46.1% 67.0% 57.5% 70.9% 55.2% 60.4% 50.9% 64.7% 65.8% 59.9% 73.9% 70.2% 85.1% 60.6% 83.0% 72.2%
ae702159 0df573ee 927fc5e0 1f1df7ea f462cfef 98ee294a 193201a3 f7f9f522 8e2aca86 bf15f7ad b36b7567 2efc156c cbfef004 3e635902 9f81c602 adbaba9c bebd0025 f1f80dd2 44d8c859 cd0dc947 742e0e32 47062ad2 a52e99d6 9e22a3af e21e2af3 4d51ee44 645903b5 ebcba7f2 f61d599a 8f04660a 8869000d d12b6930 0d66bf6c f063ddbb 1ab7ad70
TCGA-OV, SNVs
50,000 40,000 30,000 20,000 10,000 0
33.6% 32.3% 45.5% 26.5% 57.5% 54.6% 28.4% 27.9% 54.0% 54.8% 34.6% 53.3% 33.7% 54.5% 29.6% 51.2% 37.0% 49.2% 48.4% 30.6% 51.3% 57.1% 60.4% 55.6% 48.4% 36.0% 48.8% 37.2% 37.3% 44.6% 54.9% 44.7% 74.2% 37.1% 63.9% 29.9% 66.7% 57.4% 34.8% 25.7% 25.3% 30.7% 67.4% 39.9% 45.4% 52.9% 36.7% 33.4% 53.3% 30.8% 47.4% 60.2% 34.0% 51.4% 41.8% 48.5% 32.3% 62.8% 49.5% 34.5% 60.2% 46.4% 39.0%
374ea8df 97efb80d bc4bc342 05eb8bd5 c435627c b63cad1b d73a0a33 56a30462 3db7ecdd 80f85c54 6fb71a0c 94769f2c 2ee36d9d d48fff14 54cf3bfe 062982f8 f6ebf3a7 2d8b42fb 0750ebcc 7dcc809b 7e6cdbc7 1592af8e 3250e604 d2ccefea 4a2ca7b8 b25570ed 0fc8777c 195ecf43 92a1a8f3 8d1dcf21 01abf2cf 5f60bc2d 63c6a89b 02594e5e 62379be5 ae914f23 44493c23 23771dab 4ca9c0e8 91a6f311 cbc7f427 0e475b3d 42ebd30b 4160e048 88d61634 499a9b57 5495b18a 73b63d07 22178c3c 611600a6 70fe08bd 31b997dd 4c099644 44e840c9 ea605be2 08c64000 0d15e5aa 4c18d9cf 8cad4217 36595b52 4b930a10 4261267c 778ce436
TCGA-OV, Indels
12,500 10,000 7,500 5,000 2,500 0
63.6% 69.0% 56.5% 48.7% 74.7% 71.1% 40.4% 43.1% 76.0% 67.7% 70.3% 59.4% 66.0% 70.9% 72.5% 51.8% 56.5% 69.3% 62.0% 47.4% 56.5% 73.7% 74.3% 69.3% 59.7% 46.0% 65.1% 69.1% 58.9% 69.6% 71.2% 56.3% 75.6% 54.4% 75.9% 66.0% 57.9% 69.8% 70.6% 72.2% 65.9% 61.5% 76.8% 77.0% 52.3% 72.7% 58.0% 74.1% 49.7% 52.8% 67.3% 75.1% 53.9% 72.0% 70.5% 69.3% 51.6% 73.8% 72.9% 67.5% 74.4% 70.6% 72.5%
374ea8df 97efb80d bc4bc342 05eb8bd5 c435627c b63cad1b d73a0a33 56a30462 3db7ecdd 80f85c54 6fb71a0c 94769f2c 2ee36d9d d48fff14 54cf3bfe 062982f8 f6ebf3a7 2d8b42fb 0750ebcc 7dcc809b 7e6cdbc7 1592af8e 3250e604 d2ccefea 4a2ca7b8 b25570ed 0fc8777c 195ecf43 92a1a8f3 8d1dcf21 01abf2cf 5f60bc2d 63c6a89b 02594e5e 62379be5 ae914f23 44493c23 23771dab 4ca9c0e8 91a6f311 cbc7f427 0e475b3d 42ebd30b 4160e048 88d61634 499a9b57 5495b18a 73b63d07 22178c3c 611600a6 70fe08bd 31b997dd 4c099644 44e840c9 ea605be2 08c64000 0d15e5aa 4c18d9cf 8cad4217 36595b52 4b930a10 4261267c 778ce436
TCGA-UCEC, SNVs
125,000 100,000 75,000 50,000 25,000 0
31.6% 39.5% 27.2% 26.9% 35.6% 46.3% 30.1% 28.9% 33.1% 34.7%
e8c58d8b 129a49d4 0305db4a c7b3ac87 c8fb94dd e31db89c b8588e0f 5d39e9a2 24434832 001e0309
TCGA-UCEC, Indels
500,000 400,000 300,000 200,000 100,000 0
60.2% 82.9% 80.1% 71.8% 76.1% 72.6% 73.6% 70.2% 77.7% 71.1%
e8c58d8b 129a49d4 0305db4a c7b3ac87 c8fb94dd e31db89c b8588e0f 5d39e9a2 24434832 001e0309
Sample
Reference group
T2T only
Shared
HG38 only

B

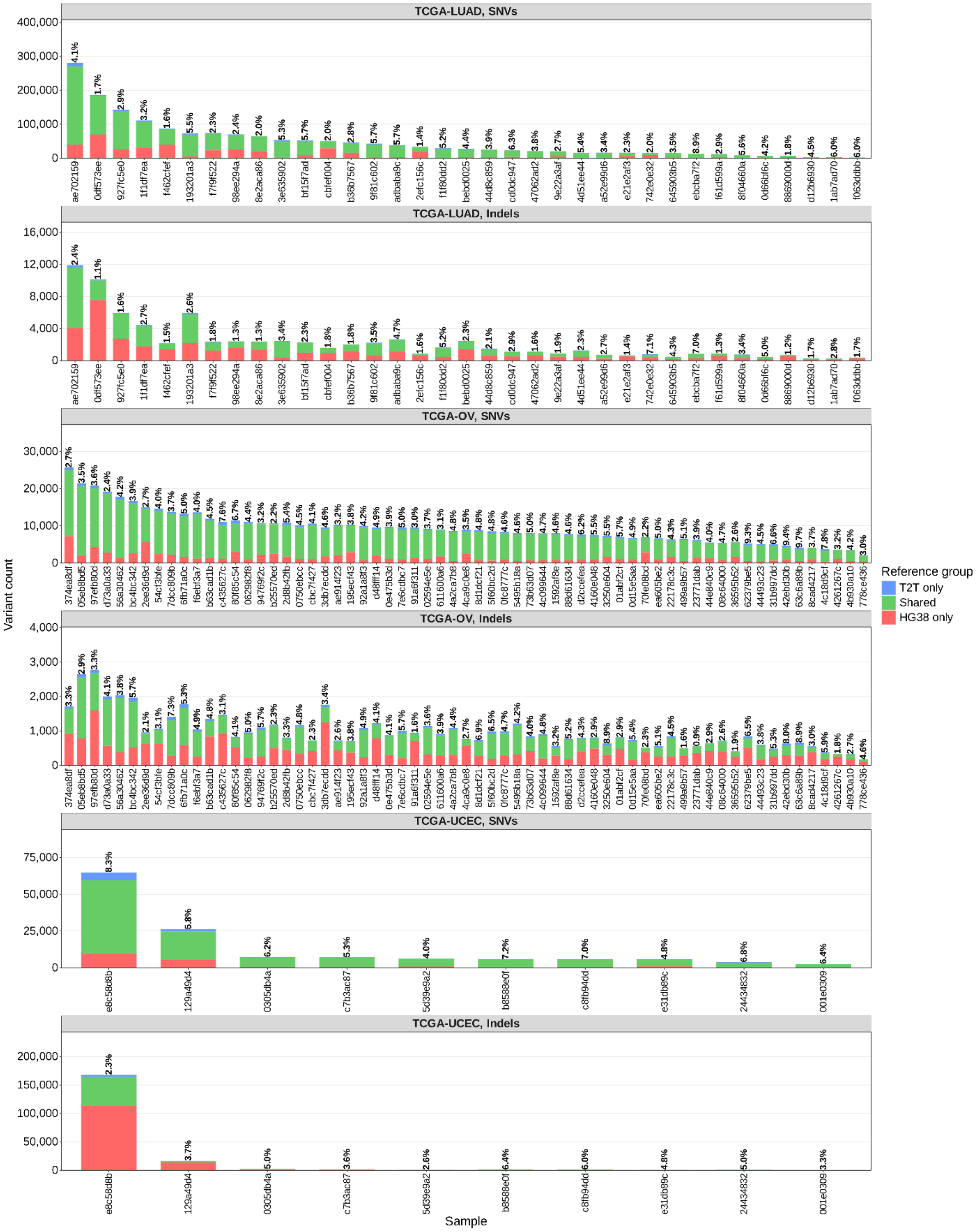

Variant count
TCGA-LUAD, SNVs
400,000 300,000 200,000 100,000 0
4.1% 1.7% 2.9% 3.2% 1.6% 5.5% 2.3% 2.4% 2.0% 5.3% 5.7% 2.0% 2.8% 5.7% 5.7% 1.4% 5.2% 4.4% 3.9% 6.3% 3.8% 2.7% 5.4% 3.4% 2.3% 2.0% 3.5% 8.9% 2.9% 5.6% 4.2% 1.8% 4.5% 6.0% 6.0%
ae702159 0df573ee 927fc5e0 1f1df7ea f462cfef 193201a3 f7f9f522 98ee294a 8e2aca86 3e635902 bf15f7ad cbfef004 b36b7567 9f81c602 adbaba9c 2efc156c f1f80dd2 bebd0025 44d8c859 cd0dc947 47062ad2 9e22a3af 4d51ee44 a52e99d6 e21e2af3 742e0e32 645903b5 ebcba7f2 f61d599a 8f04660a 0d66bf6c 8869000d d12b6930 1ab7ad70 f063ddbb
TCGA-LUAD, Indels
16,000 12,000 8,000 4,000 0
2.4% 1.1% 1.6% 2.7% 1.5% 2.6% 1.8% 1.3% 1.3% 3.4% 2.3% 1.8% 1.8% 3.5% 4.7% 1.6% 5.2% 2.3% 2.1% 2.9% 1.6% 1.9% 2.3% 2.7% 1.4% 7.1% 4.3% 7.0% 1.3% 3.4% 5.0% 1.2% 1.7% 2.8% 1.7%
ae702159 0df573ee 927fc5e0 1f1df7ea f462cfef 193201a3 f7f9f522 98ee294a 8e2aca86 3e635902 bf15f7ad cbfef004 b36b7567 9f81c602 adbaba9c 2efc156c f1f80dd2 bebd0025 44d8c859 cd0dc947 47062ad2 9e22a3af 4d51ee44 a52e99d6 e21e2af3 742e0e32 645903b5 ebcba7f2 f61d599a 8f04660a 0d66bf6c 8869000d d12b6930 1ab7ad70 f063ddbb
TCGA-OV, SNVs
30,000 20,000 10,000 0
2.7% 3.5% 3.6% 2.4% 4.2% 3.9% 2.7% 4.0% 3.7% 5.0% 4.0% 4.5% 7.6% 6.7% 4.4% 3.2% 2.2% 5.4% 4.5% 4.1% 4.6% 3.2% 3.8% 4.2% 4.9% 3.9% 5.0% 3.0% 3.7% 3.1% 4.8% 3.5% 4.8% 4.8% 4.6% 4.6% 5.0% 4.7% 4.6% 4.6% 6.2% 5.5% 5.5% 5.7% 4.9% 2.2% 5.0% 4.3% 5.1% 3.9% 4.0% 4.7% 2.6% 9.3% 4.5% 6.6% 9.4% 9.7% 3.7% 7.8% 3.2% 4.2% 3.0%
374ea8df 05eb8bd5 97efb80d d73a0a33 56a30462 bc4bc342 2ee36d9d 54cf3bfe 7dcc809b 6fb71a0c f6ebf3a7 b63cad1b c435627c 80f85c54 062982f8 94769f2c b25570ed 2d8b42fb 0750ebcc cbc7f427 3db7ecdd ae914f23 195ecf43 92a1a8f3 d48fff14 0e475b3d 7e6cdbc7 91a6f311 02594e5e 611600a6 4a2ca7b8 4ca9c0e8 8d1dcf21 5f60bc2d 0fc8777c 5495b18a 73b63d07 4c099644 1592af8e 88d61634 d2ccefea 4160e048 3250e604 01abf2cf 0d15e5aa 70fe08bd ea605be2 22178c3c 499a9b57 23771dab 44e840c9 08c64000 36595b52 62379be5 44493c23 31b997dd 42ebd30b 63c6a89b 8cad4217 4c18d9cf 4261267c 4b930a10 778ce436
TCGA-OV, Indels
4,000 3,000 2,000 1,000 0
3.3% 2.9% 3.3% 4.1% 3.8% 5.7% 2.1% 3.1% 7.3% 5.3% 4.9% 4.8% 3.1% 4.1% 5.0% 5.7% 2.3% 3.3% 4.8% 2.3% 3.4% 2.6% 3.8% 4.9% 4.1% 4.1% 5.7% 1.6% 3.6% 3.9% 4.4% 2.7% 6.9% 6.5% 4.7% 4.2% 4.0% 4.8% 3.2% 5.2% 4.3% 2.9% 8.9% 2.9% 5.4% 2.3% 5.1% 4.5% 1.6% 0.9% 2.9% 2.6% 1.9% 6.5% 3.8% 5.3% 8.0% 8.9% 3.0% 5.9% 1.8% 2.7% 4.6%
374ea8df 05eb8bd5 97efb80d d73a0a33 56a30462 bc4bc342 2ee36d9d 54cf3bfe 7dcc809b 6fb71a0c f6ebf3a7 b63cad1b c435627c 80f85c54 062982f8 94769f2c b25570ed 2d8b42fb 0750ebcc cbc7f427 3db7ecdd ae914f23 195ecf43 92a1a8f3 d48fff14 0e475b3d 7e6cdbc7 91a6f311 02594e5e 611600a6 4a2ca7b8 4ca9c0e8 8d1dcf21 5f60bc2d 0fc8777c 5495b18a 73b63d07 4c099644 1592af8e 88d61634 d2ccefea 4160e048 3250e604 01abf2cf 0d15e5aa 70fe08bd ea605be2 22178c3c 499a9b57 23771dab 44e840c9 08c64000 36595b52 62379be5 44493c23 31b997dd 42ebd30b 63c6a89b 8cad4217 4c18d9cf 4261267c 4b930a10 778ce436
TCGA-UCEC, SNVs
75,000 50,000 25,000 0
8.3% 5.8% 6.2% 5.3% 4.0% 7.2% 7.0% 4.8% 6.8% 6.4%
e8c58d8b 129a49d4 0305db4a c7b3ac87 5d39e9a2 b8588e0f c8fb94dd e31db89c 24434832 001e0309
TCGA-UCEC, Indels
200,000 150,000 100,000 50,000 0
2.3% 3.7% 5.0% 3.6% 2.6% 6.4% 6.0% 4.8% 5.0% 3.3%
e8c58d8b 129a49d4 0305db4a c7b3ac87 5d39e9a2 b8588e0f c8fb94dd e31db89c 24434832 001e0309
Sample
Reference group
T2T only
Shared
HG38 only

C

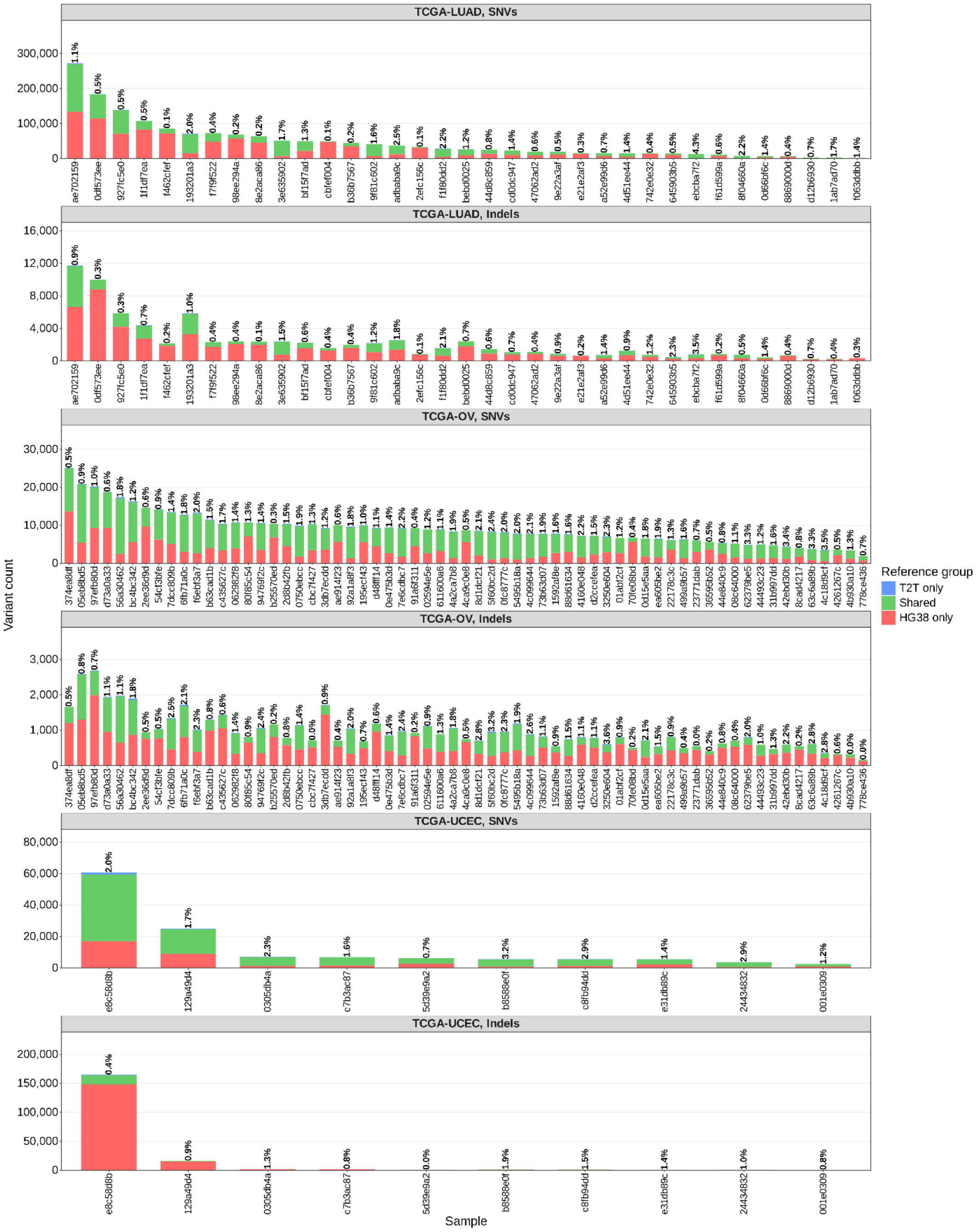


Variant count
TCGA-LUAD, SNVs
300,000 200,000 100,000 0
1.1% 0.5% 0.5% 0.5% 0.1% 2.0% 0.4% 0.2% 0.2% 1.7% 1.3% 0.1% 0.2% 1.6% 2.5% 0.1% 2.2% 1.2% 0.8% 1.4% 0.6% 0.5% 0.3% 0.7% 1.4% 0.4% 0.5% 4.3% 0.6% 2.2% 1.4% 0.4% 0.7% 1.7% 1.4%
ae702159 0df573ee 927fc5e0 1f1df7ea f462cfef 193201a3 f7f9f522 98ee294a 8e2aca86 3e635902 bf15f7ad cbfef004 b36b7567 9f81c602 adbaba9c 2efc156c f1f80dd2 bebd0025 44d8c859 cd0dc947 47062ad2 9e22a3af e21e2af3 a52e99d6 4d51ee44 742e0e32 645903b5 ebcba7f2 f61d599a 8f04660a 0d66bf6c 8869000d d12b6930 1ab7ad70 f063ddbb
TCGA-LUAD, Indels
16,000 12,000 8,000 4,000 0
0.9% 0.3% 0.3% 0.7% 0.2% 1.0% 0.4% 0.4% 0.1% 1.5% 0.6% 0.4% 0.4% 1.2% 1.8% 0.1% 2.1% 0.7% 0.6% 0.7% 0.4% 0.9% 0.2% 1.4% 0.9% 1.2% 2.3% 3.5% 0.2% 0.5% 1.4% 0.4% 0.7% 0.4% 0.3%
ae702159 0df573ee 927fc5e0 1f1df7ea f462cfef 193201a3 f7f9f522 98ee294a 8e2aca86 3e635902 bf15f7ad cbfef004 b36b7567 9f81c602 adbaba9c 2efc156c f1f80dd2 bebd0025 44d8c859 cd0dc947 47062ad2 9e22a3af e21e2af3 a52e99d6 4d51ee44 742e0e32 645903b5 ebcba7f2 f61d599a 8f04660a 0d66bf6c 8869000d d12b6930 1ab7ad70 f063ddbb
TCGA-OV, SNVs
30,000 20,000 10,000 0
0.5% 0.9% 1.0% 0.6% 1.8% 1.2% 0.6% 0.9% 1.4% 1.8% 2.0% 1.5% 1.7% 1.4% 1.3% 1.4% 0.3% 1.5% 1.9% 1.3% 1.2% 0.6% 1.8% 1.0% 1.1% 1.4% 2.2% 0.4% 1.2% 1.1% 1.9% 0.5% 2.1% 2.4% 2.0% 2.0% 2.1% 1.9% 1.6% 1.6% 2.2% 1.5% 2.3% 1.2% 0.4% 1.8% 1.9% 1.3% 1.6% 0.7% 0.5% 0.8% 1.1% 3.3% 1.2% 1.6% 3.4% 0.8% 3.3% 3.5% 0.5% 1.3% 0.7%
374ea8df 05eb8bd5 97efb80d d73a0a33 56a30462 bc4bc342 2ee36d9d 54cf3bfe 7dcc809b 6fb71a0c f6ebf3a7 b63cad1b c435627c 062982f8 80f85c54 94769f2c b25570ed 2d8b42fb 0750ebcc cbc7f427 3db7ecdd ae914f23 92a1a8f3 195ecf43 d48fff14 0e475b3d 7e6cdbc7 91a6f311 02594e5e 611600a6 4a2ca7b8 4ca9c0e8 8d1dcf21 5f60bc2d 0fc8777c 5495b18a 4c099644 73b63d07 1592af8e 88d61634 4160e048 d2ccefea 3250e604 01abf2cf 70fe08bd 0d15e5aa ea605be2 22178c3c 499a9b57 23771dab 36595b52 44e840c9 08c64000 62379be5 44493c23 31b997dd 42ebd30b 8cad4217 63c6a89b 4c18d9cf 4261267c 4b930a10 778ce436
TCGA-OV, Indels
3,000 2,000 1,000 0
0.5% 0.8% 0.7% 1.1% 1.1% 1.8% 0.5% 0.5% 2.5% 2.1% 2.3% 0.8% 0.6% 1.4% 0.9% 2.4% 0.2% 0.8% 1.4% 0.0% 0.9% 0.4% 2.0% 0.7% 0.6% 1.4% 2.4% 0.2% 0.9% 1.3% 1.8% 0.5% 2.8% 3.2% 2.3% 1.9% 2.6% 1.1% 0.9% 1.5% 1.1% 1.1% 3.6% 0.9% 0.2% 2.1% 1.5% 0.9% 0.4% 0.0% 0.2% 0.8% 0.4% 2.0% 1.0% 1.3% 2.2% 0.2% 2.8% 2.8% 0.6% 0.0% 0.0%
374ea8df 05eb8bd5 97efb80d d73a0a33 56a30462 bc4bc342 2ee36d9d 54cf3bfe 7dcc809b 6fb71a0c f6ebf3a7 b63cad1b c435627c 062982f8 80f85c54 94769f2c b25570ed 2d8b42fb 0750ebcc cbc7f427 3db7ecdd ae914f23 92a1a8f3 195ecf43 d48fff14 0e475b3d 7e6cdbc7 91a6f311 02594e5e 611600a6 4a2ca7b8 4ca9c0e8 8d1dcf21 5f60bc2d 0fc8777c 5495b18a 4c099644 73b63d07 1592af8e 88d61634 4160e048 d2ccefea 3250e604 01abf2cf 70fe08bd 0d15e5aa ea605be2 22178c3c 499a9b57 23771dab 36595b52 44e840c9 08c64000 62379be5 44493c23 31b997dd 42ebd30b 8cad4217 63c6a89b 4c18d9cf 4261267c 4b930a10 778ce436
TCGA-UCEC, SNVs
80,000 60,000 40,000 20,000 0
2.0% 1.7% 2.3% 1.6% 0.7% 3.2% 2.9% 1.4% 2.9% 1.2%
e8c58d8b 129a49d4 0305db4a c7b3ac87 5d39e9a2 b8588e0f c8fb94dd e31db89c 24434832 001e0309
TCGA-UCEC, Indels
200,000 150,000 100,000 50,000 0
0.4% 0.9% 1.3% 0.8% 0.0% 1.9% 1.5% 1.4% 1.0% 0.8%
e8c58d8b 129a49d4 0305db4a c7b3ac87 5d39e9a2 b8588e0f c8fb94dd e31db89c 24434832 001e0309
Sample
Reference group
T2T only
Shared
HG38 only

D

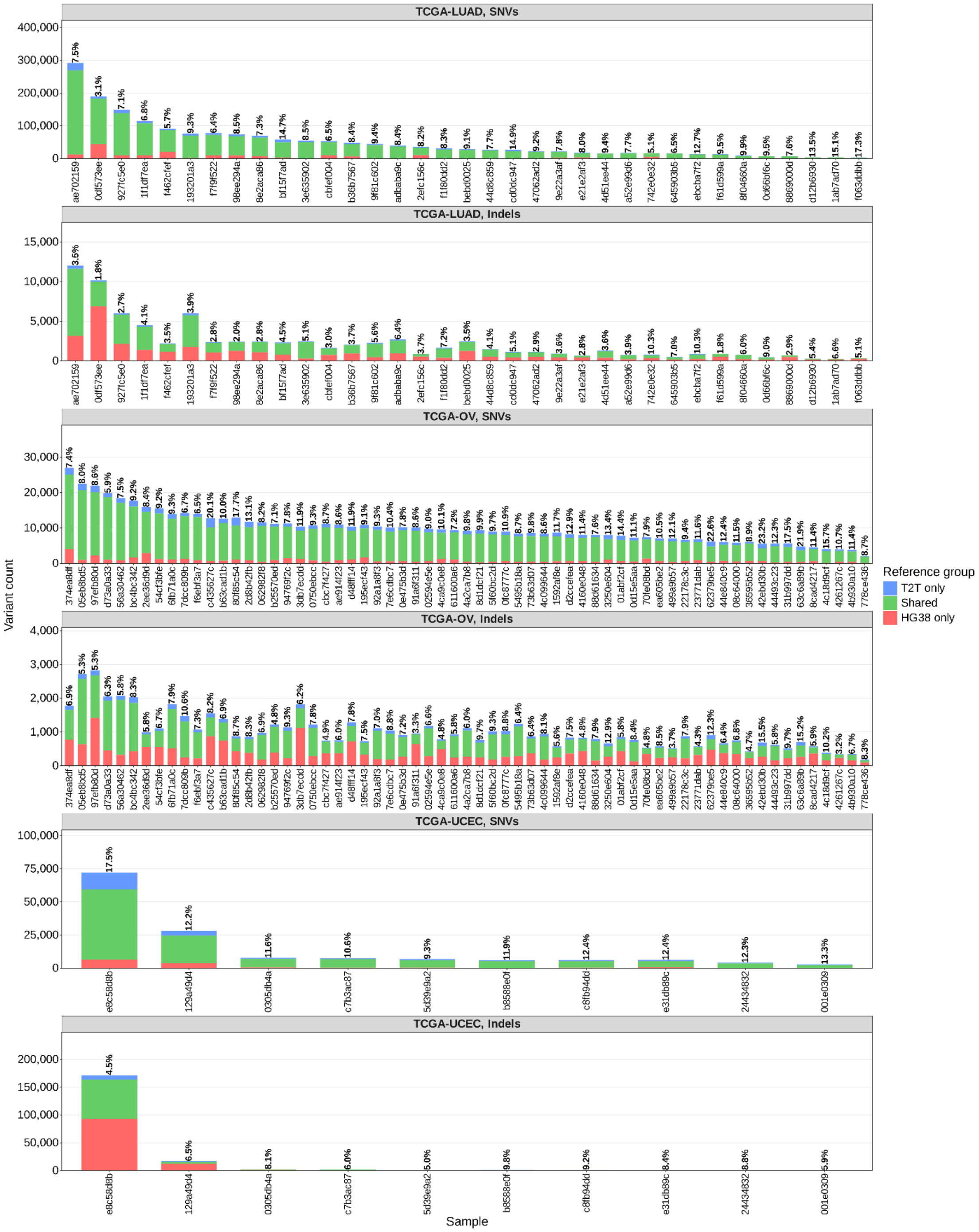

Variant count
TCGA-LUAD, SNVs
400,000
300,000
200,000
100,000
0
7.5% 3.1% 7.1% 6.8% 5.7% 9.3% 6.4% 8.5% 7.3% 14.7% 8.5% 6.5% 8.4% 9.4% 8.4% 8.2% 8.3% 9.1% 7.7% 14.9% 9.2% 7.8% 8.0% 9.4% 7.7% 5.1% 6.5% 12.7% 9.5% 9.9% 9.5% 7.6% 13.5% 15.1% 17.3%
ae702159 0df573ee 927fc5e0 1f1df7ea f462cfef 193201a3 f7f9f522 98ee294a 8e2aca86 bf15f7ad 3e635902 cbfef004 b36b7567 9f81c602 adbaba9c 2efc156c f1f80dd2 bebd0025 44d8c859 cd0dc947 47062ad2 9e22a3af e21e2af3 4d51ee44 a52e99d6 742e0e32 645903b5 ebcba7f2 f61d599a 8f04660a 0d66bf6c 8869000d d12b6930 1ab7ad70 f063ddbb
TCGA-LUAD, Indels
15,000
10,000
5,000
0
3.5% 1.8% 2.7% 4.1% 3.5% 3.9% 2.8% 2.0% 2.8% 4.5% 5.1% 3.0% 3.7% 5.6% 6.4% 3.7% 7.2% 3.5% 4.1% 5.1% 2.9% 3.6% 2.8% 3.6% 3.9% 10.3% 7.0% 10.3% 1.8% 6.0% 9.0% 2.9% 5.4% 6.6% 5.1%
ae702159 0df573ee 927fc5e0 1f1df7ea f462cfef 193201a3 f7f9f522 98ee294a 8e2aca86 bf15f7ad 3e635902 cbfef004 b36b7567 9f81c602 adbaba9c 2efc156c f1f80dd2 bebd0025 44d8c859 cd0dc947 47062ad2 9e22a3af e21e2af3 4d51ee44 a52e99d6 742e0e32 645903b5 ebcba7f2 f61d599a 8f04660a 0d66bf6c 8869000d d12b6930 1ab7ad70 f063ddbb
TCGA-OV, SNVs
30,000
20,000
10,000
0
7.4% 8.0% 8.6% 5.9% 7.5% 9.2% 8.4% 9.2% 9.3% 6.7% 6.5% 20.1% 10.0% 17.7% 13.1% 8.2% 7.1% 7.8% 11.9% 9.3% 8.7% 8.6% 11.9% 9.1% 9.3% 10.4% 7.8% 8.6% 9.0% 10.1% 7.2% 9.8% 9.9% 9.7% 10.9% 8.7% 9.8% 8.6% 11.7% 12.9% 11.4% 7.6% 13.4% 14.4% 11.1% 7.9% 10.5% 12.1% 9.4% 11.6% 22.6% 12.4% 11.5% 8.9% 23.2% 12.3% 17.5% 21.9% 11.4% 15.7% 10.7% 11.4% 8.7%
374ea8df 05eb8bd5 97efb80d d73a0a33 56a30462 bc4bc342 2ee36d9d 54cf3bfe 6fb71a0c 7dcc809b f6ebf3a7 c435627c b63cad1b 80f85c54 2d8b42fb 062982f8 b25570ed 94769f2c 3db7ecdd 0750ebcc cbc7f427 ae914f23 d48fff14 195ecf43 92a1a8f3 7e6cdbc7 0e475b3d 91a6f311 02594e5e 4ca9c0e8 611600a6 4a2ca7b8 8d1dcf21 5f60bc2d 0fc8777c 5495b18a 73b63d07 4c099644 1592af8e d2ccefea 4160e048 88d61634 3250e604 01abf2cf 0d15e5aa 70fe08bd ea605be2 499a9b57 22178c3c 23771dab 62379be5 44e840c9 08c64000 36595b52 42ebd30b 44493c23 31b997dd 63c6a89b 8cad4217 4c18d9cf 4261267c 4b930a10 778ce436
TCGA-OV, Indels
4,000
3,000
2,000
1,000
0
6.9% 5.3% 5.3% 6.3% 5.8% 8.3% 5.8% 6.7% 7.9% 10.6% 7.3% 8.2% 6.9% 8.7% 8.3% 6.9% 4.8% 9.3% 6.2% 7.8% 4.9% 6.0% 7.8% 7.5% 7.0% 8.8% 7.2% 3.3% 6.6% 4.8% 5.8% 6.0% 9.7% 9.3% 8.8% 6.4% 6.4% 8.1% 5.6% 7.5% 4.8% 7.9% 12.9% 5.8% 8.4% 4.8% 8.5% 3.7% 7.9% 4.3% 12.3% 6.4% 6.8% 4.7% 15.5% 5.8% 9.7% 15.2% 5.9% 10.2% 3.2% 6.7% 8.3%
374ea8df 05eb8bd5 97efb80d d73a0a33 56a30462 bc4bc342 2ee36d9d 54cf3bfe 6fb71a0c 7dcc809b f6ebf3a7 c435627c b63cad1b 80f85c54 2d8b42fb 062982f8 b25570ed 94769f2c 3db7ecdd 0750ebcc cbc7f427 ae914f23 d48fff14 195ecf43 92a1a8f3 7e6cdbc7 0e475b3d 91a6f311 02594e5e 4ca9c0e8 611600a6 4a2ca7b8 8d1dcf21 5f60bc2d 0fc8777c 5495b18a 73b63d07 4c099644 1592af8e d2ccefea 4160e048 88d61634 3250e604 01abf2cf 0d15e5aa 70fe08bd ea605be2 499a9b57 22178c3c 23771dab 62379be5 44e840c9 08c64000 36595b52 42ebd30b 44493c23 31b997dd 63c6a89b 8cad4217 4c18d9cf 4261267c 4b930a10 778ce436
TCGA-UCEC, SNVs
100,000
75,000
50,000
25,000
0
17.5% 12.2% 11.6% 10.6% 9.3% 11.9% 12.4% 12.4% 12.3% 13.3%
e8c58d8b 129a49d4 0305db4a c7b3ac87 5d39e9a2 b8588e0f c8fb94dd e31db89c 24434832 001e0309
TCGA-UCEC, Indels
200,000
150,000
100,000
50,000
0
4.5% 6.5% 8.1% 6.0% 5.0% 9.8% 9.2% 8.4% 8.8% 5.9%
e8c58d8b 129a49d4 0305db4a c7b3ac87 5d39e9a2 b8588e0f c8fb94dd e31db89c 24434832 001e0309
Sample
Reference group
T2T only
Shared
HG38 only

E

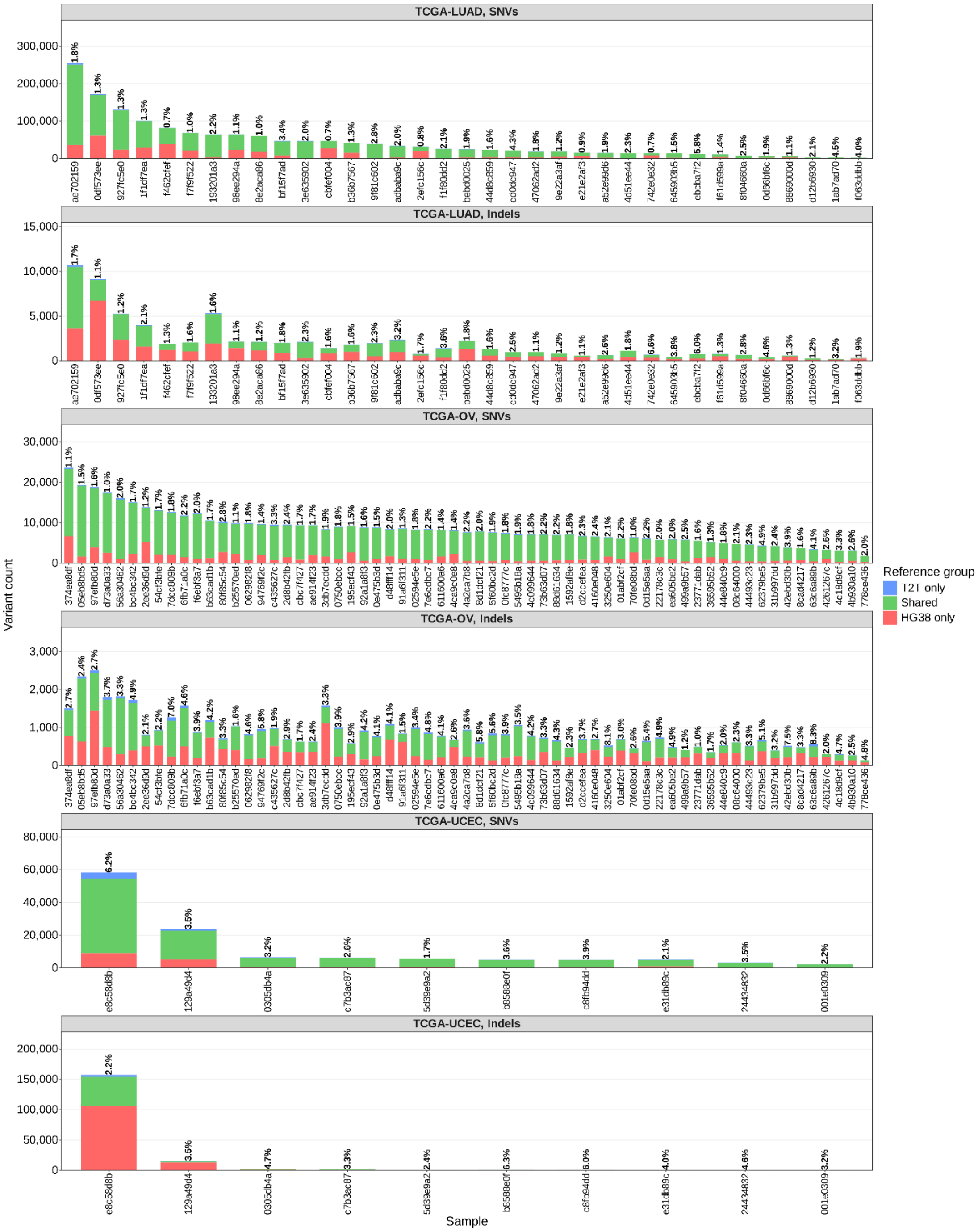

Variant count
TCGA-LUAD, SNVs
300,000 200,000 100,000 0
1.8% 1.3% 1.3% 1.3% 0.7% 1.0% 2.2% 1.1% 1.0% 3.4% 2.0% 0.7% 1.3% 2.8% 2.0% 0.8% 2.1% 1.9% 1.6% 4.3% 1.8% 1.2% 0.9% 1.9% 2.3% 0.7% 1.5% 5.8% 1.4% 2.5% 1.9% 1.1% 2.1% 4.5% 4.0%
ae702159 0df573ee 927fc5e0 1f1df7ea f462cfef f7f9f522 193201a3 98ee294a 8e2aca86 bf15f7ad 3e635902 cbfef004 b36b7567 9f81c602 adbaba9c 2efc156c f1f80dd2 bebd0025 44d8c859 cd0dc947 47062ad2 9e22a3af e21e2af3 a52e99d6 4d51ee44 742e0e32 645903b5 ebcba7f2 f61d599a 8f04660a 0d66bf6c 8869000d d12b6930 1ab7ad70 f063ddbb
TCGA-LUAD, Indels
15,000 10,000 5,000 0
1.7% 1.1% 1.2% 2.1% 1.3% 1.6% 1.6% 1.1% 1.2% 1.8% 2.3% 1.6% 1.6% 2.3% 3.2% 1.7% 3.6% 1.8% 1.6% 2.5% 1.1% 1.2% 1.1% 2.6% 1.8% 6.6% 3.8% 6.0% 1.3% 2.8% 4.6% 1.3% 1.2% 3.2% 1.9%
ae702159 0df573ee 927fc5e0 1f1df7ea f462cfef f7f9f522 193201a3 98ee294a 8e2aca86 bf15f7ad 3e635902 cbfef004 b36b7567 9f81c602 adbaba9c 2efc156c f1f80dd2 bebd0025 44d8c859 cd0dc947 47062ad2 9e22a3af e21e2af3 a52e99d6 4d51ee44 742e0e32 645903b5 ebcba7f2 f61d599a 8f04660a 0d66bf6c 8869000d d12b6930 1ab7ad70 f063ddbb
TCGA-OV, SNVs
30,000 20,000 10,000 0
1.1% 1.5% 1.6% 1.0% 2.0% 1.7% 1.2% 1.7% 1.8% 2.2% 2.0% 1.7% 2.8% 1.1% 1.8% 1.4% 3.3% 2.4% 1.7% 1.7% 1.9% 1.8% 1.5% 1.6% 1.5% 2.0% 1.3% 1.8% 2.2% 1.4% 1.4% 2.2% 2.0% 1.9% 1.8% 1.9% 1.8% 2.2% 2.2% 1.8% 2.3% 2.4% 2.1% 2.2% 1.0% 2.2% 2.0% 2.0% 2.5% 1.6% 1.3% 1.8% 2.1% 2.3% 4.9% 2.4% 3.9% 1.6% 4.1% 2.6% 3.3% 2.6% 2.0%
374ea8df 05eb8bd5 97efb80d d73a0a33 56a30462 bc4bc342 2ee36d9d 54cf3bfe 7dcc809b 6fb71a0c f6ebf3a7 b63cad1b 80f85c54 b25570ed 062982f8 94769f2c c435627c 2d8b42fb cbc7f427 ae914f23 3db7ecdd 0750ebcc 195ecf43 92a1a8f3 0e475b3d d48fff14 91a6f311 02594e5e 7e6cdbc7 611600a6 4ca9c0e8 4a2ca7b8 8d1dcf21 5f60bc2d 0fc8777c 5495b18a 4c099644 73b63d07 88d61634 1592af8e d2ccefea 4160e048 3250e604 01abf2cf 70fe08bd 0d15e5aa 22178c3c ea605be2 499a9b57 23771dab 36595b52 44e840c9 08c64000 44493c23 62379be5 31b997dd 42ebd30b 8cad4217 63c6a89b 4261267c 4c18d9cf 4b930a10 778ce436
TCGA-OV, Indels
3,000 2,000 1,000 0
2.7% 2.4% 2.7% 3.7% 3.3% 4.9% 2.1% 2.2% 7.0% 4.6% 3.9% 4.2% 3.3% 1.6% 4.6% 5.8% 1.9% 2.9% 1.7% 2.4% 3.3% 3.9% 2.9% 4.2% 4.1% 4.1% 1.5% 3.4% 4.8% 4.1% 2.6% 3.6% 5.8% 5.6% 3.9% 3.5% 4.2% 3.3% 4.3% 2.3% 3.7% 2.7% 8.1% 3.0% 2.6% 5.4% 4.9% 4.9% 1.2% 1.0% 1.7% 2.0% 2.3% 3.3% 5.1% 3.2% 7.5% 3.3% 8.3% 2.0% 4.7% 2.5% 4.8%
374ea8df 05eb8bd5 97efb80d d73a0a33 56a30462 bc4bc342 2ee36d9d 54cf3bfe 7dcc809b 6fb71a0c f6ebf3a7 b63cad1b 80f85c54 b25570ed 062982f8 94769f2c c435627c 2d8b42fb cbc7f427 ae914f23 3db7ecdd 0750ebcc 195ecf43 92a1a8f3 0e475b3d d48fff14 91a6f311 02594e5e 7e6cdbc7 611600a6 4ca9c0e8 4a2ca7b8 8d1dcf21 5f60bc2d 0fc8777c 5495b18a 4c099644 73b63d07 88d61634 1592af8e d2ccefea 4160e048 3250e604 01abf2cf 70fe08bd 0d15e5aa 22178c3c ea605be2 499a9b57 23771dab 36595b52 44e840c9 08c64000 44493c23 62379be5 31b997dd 42ebd30b 8cad4217 63c6a89b 4261267c 4c18d9cf 4b930a10 778ce436
TCGA-UCEC, SNVs
80,000 60,000 40,000 20,000 0
6.2% 3.5% 3.2% 2.6% 1.7% 3.6% 3.9% 2.1% 3.5% 2.2%
e8c58d8b 129a49d4 0305db4a c7b3ac87 5d39e9a2 b8588e0f c8fb94dd e31db89c 24434832 001e0309
TCGA-UCEC, Indels
200,000 150,000 100,000 50,000 0
2.2% 3.5% 4.7% 3.3% 2.4% 6.3% 6.0% 4.0% 4.6% 3.2%
e8c58d8b 129a49d4 0305db4a c7b3ac87 5d39e9a2 b8588e0f c8fb94dd e31db89c 24434832 001e0309
Sample
Reference group
T2T only
Shared
HG38 only

F

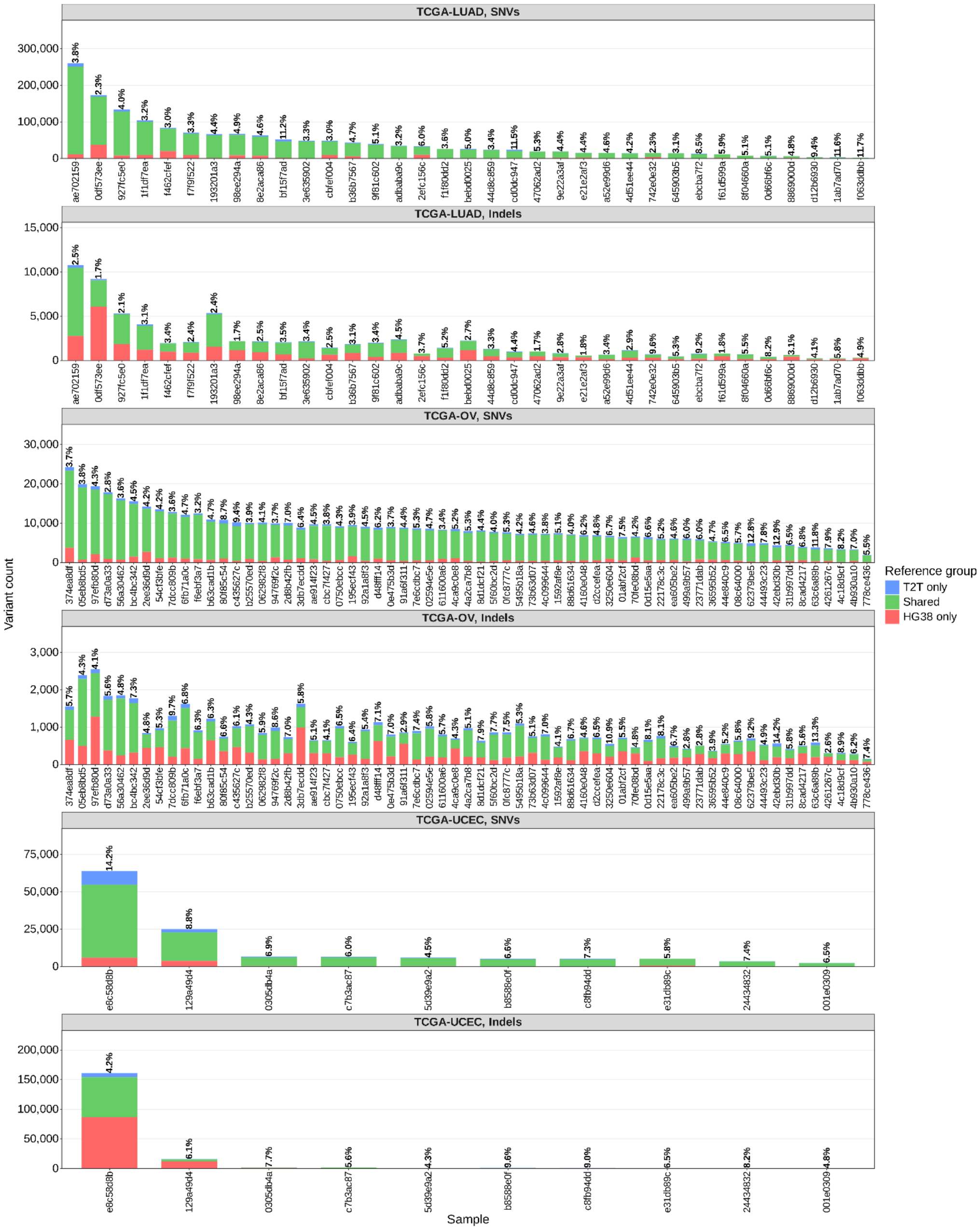

Variant count
TCGA-LUAD, SNVs
300,000
200,000
100,000
0
3.8% 2.3% 4.0% 3.2% 3.0% 3.3% 4.4% 4.9% 4.6% 11.2% 3.3% 3.0% 4.7% 5.1% 3.2% 6.0% 3.6% 5.0% 3.4% 11.5% 5.3% 4.4% 4.4% 4.6% 4.2% 2.3% 3.1% 8.5% 5.9% 5.1% 5.1% 4.8% 9.4% 11.6% 11.7%
ae702159 0df573ee 927fc5e0 1f1df7ea f462cfef f7f9f522 193201a3 98ee294a 8e2aca86 bf15f7ad 3e635902 cbfef004 b36b7567 9f81c602 adbaba9c 2efc156c f1f80dd2 bebd0025 44d8c859 cd0dc947 47062ad2 9e22a3af e21e2af3 a52e99d6 4d51ee44 742e0e32 645903b5 ebcba7f2 f61d599a 8f04660a 0d66bf6c 8869000d d12b6930 1ab7ad70 f063ddbb
TCGA-LUAD, Indels
15,000
10,000
5,000
0
2.5% 1.7% 2.1% 3.1% 3.4% 2.4% 2.4% 1.7% 2.5% 3.5% 3.4% 2.5% 3.1% 3.4% 4.5% 3.7% 5.2% 2.7% 3.3% 4.4% 1.7% 2.8% 1.8% 3.4% 2.9% 9.6% 5.3% 9.2% 1.8% 5.5% 8.2% 3.1% 4.1% 5.8% 4.9%
ae702159 0df573ee 927fc5e0 1f1df7ea f462cfef f7f9f522 193201a3 98ee294a 8e2aca86 bf15f7ad 3e635902 cbfef004 b36b7567 9f81c602 adbaba9c 2efc156c f1f80dd2 bebd0025 44d8c859 cd0dc947 47062ad2 9e22a3af e21e2af3 a52e99d6 4d51ee44 742e0e32 645903b5 ebcba7f2 f61d599a 8f04660a 0d66bf6c 8869000d d12b6930 1ab7ad70 f063ddbb
TCGA-OV, SNVs
30,000
20,000
10,000
0
3.7% 3.8% 4.3% 2.8% 3.6% 4.5% 4.2% 4.2% 3.6% 4.7% 3.2% 4.7% 8.7% 9.4% 3.9% 4.1% 3.7% 7.0% 6.4% 4.5% 3.8% 4.3% 3.9% 4.5% 6.2% 3.7% 4.4% 5.3% 4.7% 3.4% 5.2% 5.3% 4.4% 4.0% 5.3% 4.2% 4.6% 3.8% 5.1% 4.0% 6.2% 4.8% 6.7% 7.5% 4.2% 6.6% 5.2% 4.6% 6.0% 6.0% 4.7% 6.5% 5.7% 12.8% 7.8% 12.9% 6.5% 6.8% 11.8% 7.9% 8.2% 7.0% 5.5%
374ea8df 05eb8bd5 97efb80d d73a0a33 56a30462 bc4bc342 2ee36d9d 54cf3bfe 7dcc809b 6fb71a0c f6ebf3a7 b63cad1b 80f85c54 c435627c b25570ed 062982f8 94769f2c 2d8b42fb 3db7ecdd ae914f23 cbc7f427 0750ebcc 195ecf43 92a1a8f3 d48fff14 0e475b3d 91a6f311 7e6cdbc7 02594e5e 611600a6 4ca9c0e8 4a2ca7b8 8d1dcf21 5f60bc2d 0fc8777c 5495b18a 73b63d07 4c099644 1592af8e 88d61634 4160e048 d2ccefea 3250e604 01abf2cf 70fe08bd 0d15e5aa 22178c3c ea605be2 499a9b57 23771dab 36595b52 44e840c9 08c64000 62379be5 44493c23 42ebd30b 31b997dd 8cad4217 63c6a89b 4261267c 4c18d9cf 4b930a10 778ce436
TCGA-OV, Indels
3,000
2,000
1,000
0
5.7% 4.3% 4.1% 5.6% 4.8% 7.3% 4.8% 5.3% 9.7% 6.8% 6.3% 6.3% 6.6% 6.1% 4.3% 5.9% 8.6% 7.0% 5.8% 5.1% 4.1% 6.5% 6.4% 5.4% 7.1% 7.0% 2.9% 7.4% 5.8% 5.7% 4.3% 5.1% 7.9% 7.7% 7.5% 5.3% 5.1% 7.0% 4.1% 6.7% 4.6% 6.5% 10.9% 5.5% 4.8% 8.1% 8.1% 6.7% 2.8% 2.8% 3.9% 5.2% 5.8% 9.2% 4.9% 14.2% 5.8% 5.6% 13.3% 2.6% 8.9% 6.2% 7.4%
374ea8df 05eb8bd5 97efb80d d73a0a33 56a30462 bc4bc342 2ee36d9d 54cf3bfe 7dcc809b 6fb71a0c f6ebf3a7 b63cad1b 80f85c54 c435627c b25570ed 062982f8 94769f2c 2d8b42fb 3db7ecdd ae914f23 cbc7f427 0750ebcc 195ecf43 92a1a8f3 d48fff14 0e475b3d 91a6f311 7e6cdbc7 02594e5e 611600a6 4ca9c0e8 4a2ca7b8 8d1dcf21 5f60bc2d 0fc8777c 5495b18a 73b63d07 4c099644 1592af8e 88d61634 4160e048 d2ccefea 3250e604 01abf2cf 70fe08bd 0d15e5aa 22178c3c ea605be2 499a9b57 23771dab 36595b52 44e840c9 08c64000 62379be5 44493c23 42ebd30b 31b997dd 8cad4217 63c6a89b 4261267c 4c18d9cf 4b930a10 778ce436
TCGA-UCEC, SNVs
75,000
50,000
25,000
0
14.2% 8.8% 6.9% 6.0% 4.5% 6.6% 7.3% 5.8% 7.4% 6.5%
e8c58d8b 129a49d4 0305db4a c7b3ac87 5d39e9a2 b8588e0f c8fb94dd e31db89c 24434832 001e0309
TCGA-UCEC, Indels
200,000
150,000
100,000
50,000
0
4.2% 6.1% 7.7% 5.6% 4.3% 9.6% 9.0% 6.5% 8.2% 4.8%
e8c58d8b 129a49d4 0305db4a c7b3ac87 5d39e9a2 b8588e0f c8fb94dd e31db89c 24434832 001e0309
Sample
Reference group
T2T only
Shared
HG38 only

G

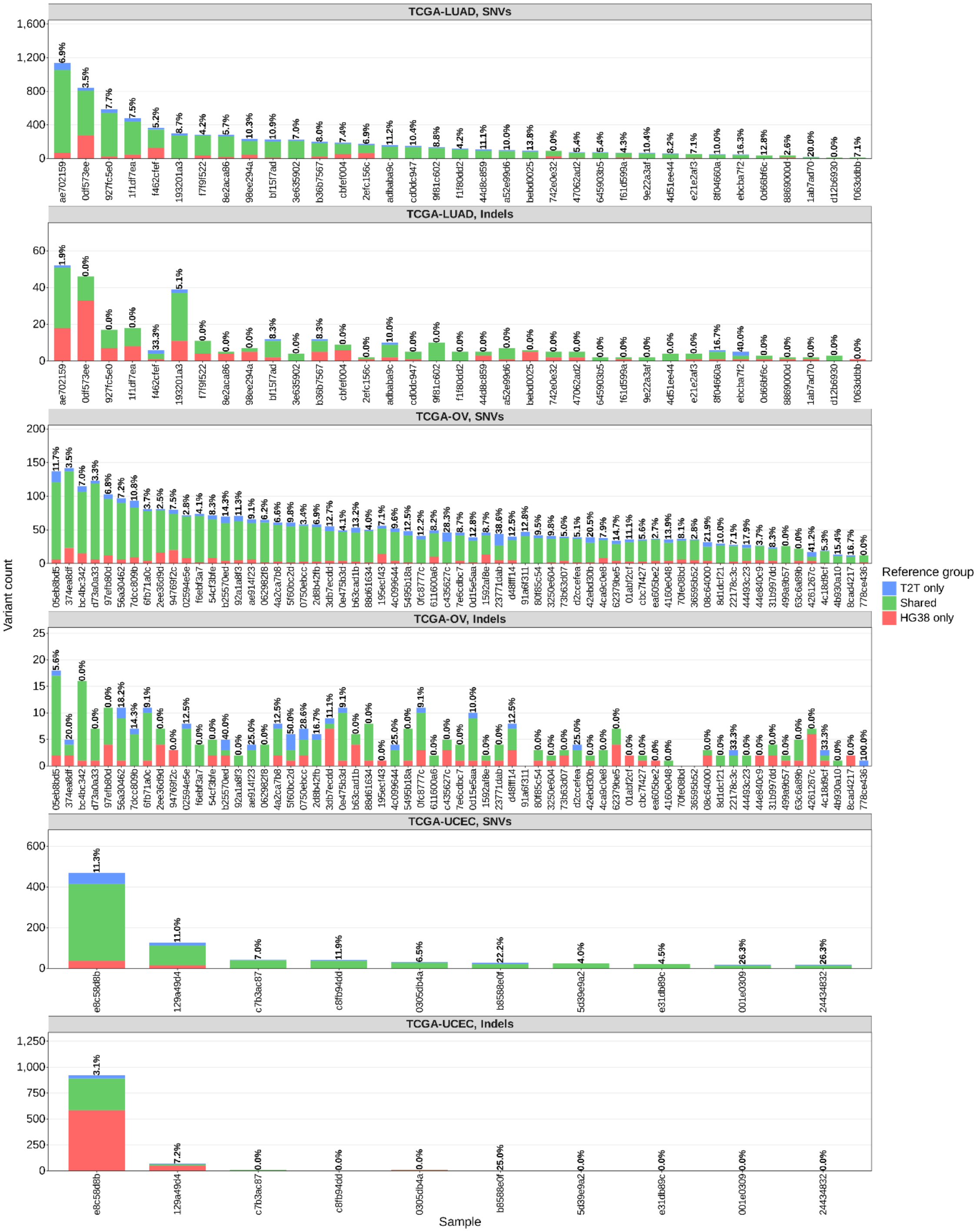

Variant count
Sample
TCGA-LUAD, SNVs
1,600 1,200 800 400 0
6.9% 3.5% 7.7% 7.5% 5.2% 8.7% 4.2% 5.7% 10.3% 10.9% 7.0% 8.0% 7.4% 6.9% 11.2% 10.4% 8.8% 4.2% 11.1% 10.0% 13.8% 0.0% 5.4% 5.4% 4.3% 10.4% 8.2% 7.1% 10.0% 16.3% 12.8% 2.6% 20.0% 0.0% 7.1%
ae702159 0df573ee 927fc5e0 1f1df7ea f462cfef 193201a3 f7f9f522 8e2aca86 98ee294a bf15f7ad 3e635902 b36b7567 cbfef004 2efc156c adbaba9c cd0dc947 9f81c602 f1f80dd2 44d8c859 a52e99d6 bebd0025 742e0e32 47062ad2 645903b5 f61d599a 9e22a3af 4d51ee44 e21e2af3 8f04660a ebcba7f2 0d66bf6c 8869000d 1ab7ad70 d12b6930 f063ddbb
TCGA-LUAD, Indels
60 40 20 0
1.9% 0.0% 0.0% 0.0% 33.3% 5.1% 0.0% 0.0% 0.0% 8.3% 0.0% 8.3% 0.0% 0.0% 10.0% 0.0% 0.0% 0.0% 0.0% 0.0% 0.0% 0.0% 0.0% 0.0% 0.0% 0.0% 0.0% 0.0% 16.7% 40.0% 0.0% 0.0% 0.0% 0.0% 0.0%
ae702159 0df573ee 927fc5e0 1f1df7ea f462cfef 193201a3 f7f9f522 8e2aca86 98ee294a bf15f7ad 3e635902 b36b7567 cbfef004 2efc156c adbaba9c cd0dc947 9f81c602 f1f80dd2 44d8c859 a52e99d6 bebd0025 742e0e32 47062ad2 645903b5 f61d599a 9e22a3af 4d51ee44 e21e2af3 8f04660a ebcba7f2 0d66bf6c 8869000d 1ab7ad70 d12b6930 f063ddbb
TCGA-OV, SNVs
200 150 100 50 0
11.7% 3.5% 7.0% 3.3% 6.8% 7.2% 10.8% 3.7% 2.5% 7.5% 2.8% 4.1% 8.3% 14.3% 11.3% 9.1% 6.2% 6.6% 9.8% 3.4% 6.9% 12.7% 4.1% 13.2% 4.0% 7.1% 9.6% 12.5% 12.2% 8.2% 28.3% 8.7% 12.8% 8.7% 38.6% 12.5% 12.8% 9.5% 9.8% 5.0% 5.1% 20.5% 7.9% 14.7% 11.1% 5.6% 2.7% 13.9% 8.1% 2.8% 21.9% 10.0% 7.1% 17.9% 3.7% 8.3% 0.0% 0.0% 41.2% 5.3% 15.4% 16.7% 0.0%
05eb8bd5 374ea8df bc4bc342 d73a0a33 97efb80d 56a30462 7dcc809b 6fb71a0c 2ee36d9d 94769f2c 02594e5e f6ebf3a7 54cf3bfe b25570ed 92a1a8f3 ae914f23 062982f8 4a2ca7b8 5f60bc2d 0750ebcc 2d8b42fb 3db7ecdd 0e475b3d b63cad1b 88d61634 195ecf43 4c099644 5495b18a 0fc8777c 611600a6 c435627c 7e6cdbc7 0d15e5aa 1592af8e 23771dab d48fff14 91a6f311 80f85c54 3250e604 73b63d07 d2ccefea 42ebd30b 4ca9c0e8 62379be5 01abf2cf cbc7f427 ea605be2 4160e048 70fe08bd 36595b52 08c64000 8d1dcf21 22178c3c 44493c23 44e840c9 31b997dd 499a9b57 63c6a89b 4261267c 4c18d9cf 4b930a10 8cad4217 778ce436
TCGA-OV, Indels
25 20 15 10 5 0
5.6% 20.0% 0.0% 0.0% 0.0% 18.2% 14.3% 9.1% 0.0% 0.0% 12.5% 0.0% 0.0% 40.0% 0.0% 25.0% 0.0% 12.5% 50.0% 28.6% 16.7% 11.1% 9.1% 0.0% 0.0% 0.0% 25.0% 0.0% 9.1% 0.0% 0.0% 0.0% 10.0% 0.0% 0.0% 12.5% 0.0% 0.0% 0.0% 25.0% 0.0% 0.0% 0.0% 0.0% 0.0% 0.0% 0.0% 0.0% 0.0% 33.3% 0.0% 0.0% 0.0% 0.0% 0.0% 0.0% 33.3% 0.0% 0.0% 100.0%
05eb8bd5 374ea8df bc4bc342 d73a0a33 97efb80d 56a30462 7dcc809b 6fb71a0c 2ee36d9d 94769f2c 02594e5e f6ebf3a7 54cf3bfe b25570ed 92a1a8f3 ae914f23 062982f8 4a2ca7b8 5f60bc2d 0750ebcc 2d8b42fb 3db7ecdd 0e475b3d b63cad1b 88d61634 195ecf43 4c099644 5495b18a 0fc8777c 611600a6 c435627c 7e6cdbc7 0d15e5aa 1592af8e 23771dab d48fff14 91a6f311 80f85c54 3250e604 73b63d07 d2ccefea 42ebd30b 4ca9c0e8 62379be5 01abf2cf cbc7f427 ea605be2 4160e048 70fe08bd 36595b52 08c64000 8d1dcf21 22178c3c 44493c23 44e840c9 31b997dd 499a9b57 63c6a89b 4261267c 4c18d9cf 4b930a10 8cad4217 778ce436
TCGA-UCEC, SNVs
600 400 200 0
11.3% 11.0% 7.0% 11.9% 6.5% 22.2% 4.0% 4.5% 26.3% 26.3%
e8c58d8b 129a49d4 c7b3ac87 c8fb94dd 0305db4a b8588e0f 5d39e9a2 e31db89c 001e0309 24434832
TCGA-UCEC, Indels
1,250 1,000 750 500 250 0
3.1% 7.2% 0.0% 0.0% 0.0% 25.0% 0.0% 0.0% 0.0% 0.0%
e8c58d8b 129a49d4 c7b3ac87 c8fb94dd 0305db4a b8588e0f 5d39e9a2 e31db89c 001e0309 24434832
Reference group
T2T only
Shared
HG38 only

H

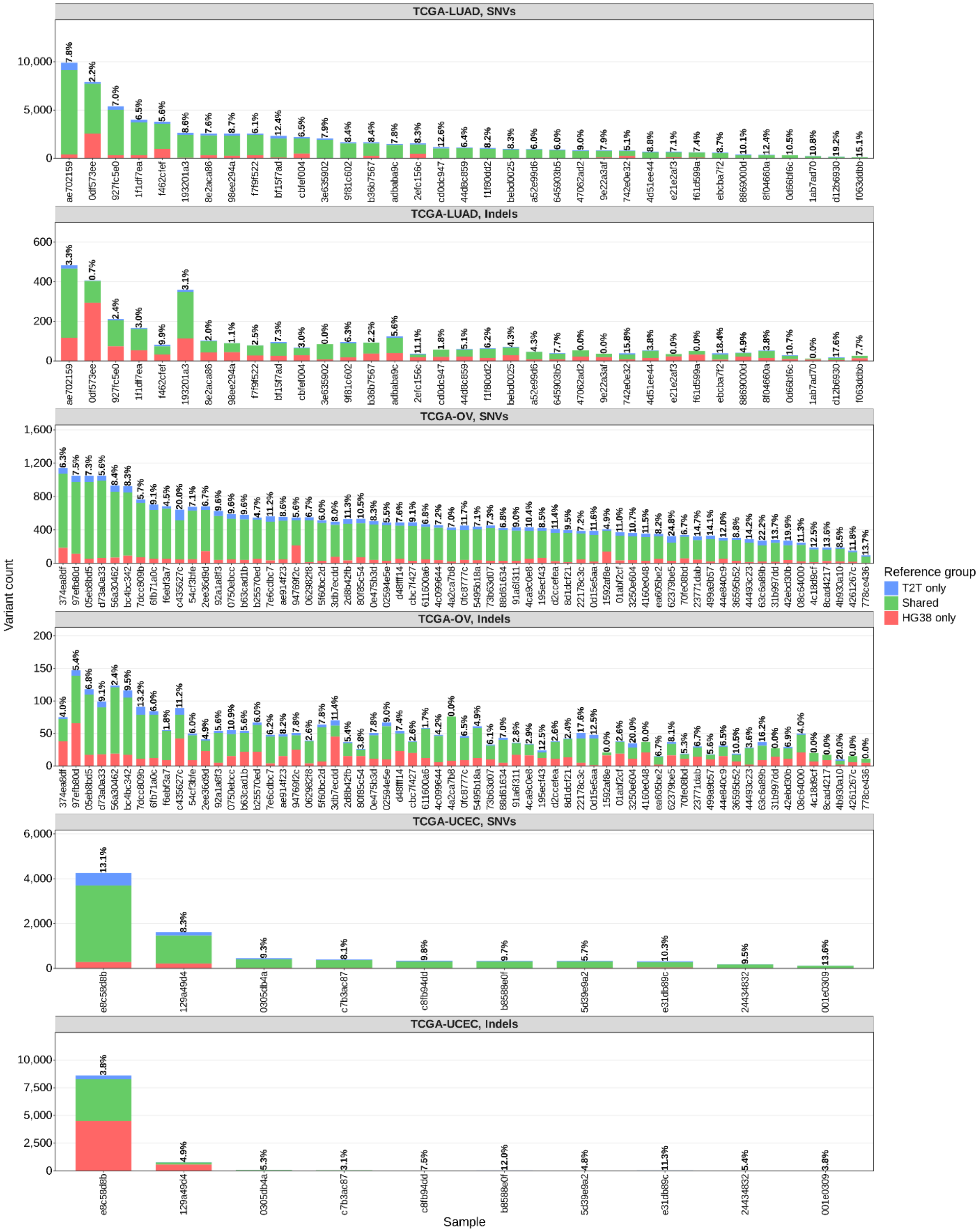

Variant count
Sample
Reference group
T2T only
Shared
HG38 only
TCGA-LUAD, SNVs
10,000 5,000 0
7.8% 2.2% 7.0% 6.5% 5.6% 8.6% 7.6% 8.7% 6.1% 12.4% 6.5% 7.9% 8.4% 8.4% 7.8% 8.3% 12.6% 6.4% 8.2% 8.3% 6.0% 6.0% 9.0% 7.9% 5.1% 8.8% 7.1% 7.4% 8.7% 10.1% 12.4% 10.5% 10.8% 19.2% 15.1%
ae702159 0df573ee 927fc5e0 1f1df7ea f462cfef 193201a3 8e2aca86 98ee294a f7f9f522 bf15f7ad cbfef004 3e635902 9f81c602 b36b7567 adbaba9c 2efc156c cd0dc947 44d8c859 f1f80dd2 bebd0025 a52e99d6 645903b5 47062ad2 9e22a3af 742e0e32 4d51ee44 e21e2af3 f61d599a ebcba7f2 8869000d 8f04660a 0d66bf6c 1ab7ad70 d12b6930 f063ddbb
TCGA-LUAD, Indels
600 400 200 0
3.3% 0.7% 2.4% 3.0% 9.9% 3.1% 2.0% 1.1% 2.5% 7.3% 3.0% 0.0% 6.3% 2.2% 5.6% 11.1% 1.8% 5.1% 6.2% 4.3% 4.3% 7.7% 0.0% 0.0% 15.8% 3.8% 0.0% 0.0% 18.4% 4.9% 3.8% 10.7% 0.0% 17.6% 7.7%
ae702159 0df573ee 927fc5e0 1f1df7ea f462cfef 193201a3 8e2aca86 98ee294a f7f9f522 bf15f7ad cbfef004 3e635902 9f81c602 b36b7567 adbaba9c 2efc156c cd0dc947 44d8c859 f1f80dd2 bebd0025 a52e99d6 645903b5 47062ad2 9e22a3af 742e0e32 4d51ee44 e21e2af3 f61d599a ebcba7f2 8869000d 8f04660a 0d66bf6c 1ab7ad70 d12b6930 f063ddbb
TCGA-OV, SNVs
1,600 1,200 800 400 0
6.3% 7.5% 7.3% 5.6% 8.4% 8.3% 5.7% 9.1% 4.5% 20.0% 7.1% 6.7% 9.6% 9.6% 9.6% 4.7% 11.2% 8.6% 5.6% 6.7% 6.0% 8.0% 11.3% 10.5% 8.3% 5.5% 7.6% 9.1% 6.8% 7.2% 7.0% 11.7% 7.1% 7.3% 6.8% 9.0% 10.4% 8.5% 11.4% 9.5% 7.2% 11.6% 4.9% 11.0% 10.7% 11.5% 8.2% 24.8% 6.7% 14.7% 14.1% 12.0% 8.8% 14.2% 22.2% 13.7% 19.9% 11.3% 12.5% 13.6% 8.5% 11.8% 13.7%
374ea8df 97efb80d 05eb8bd5 d73a0a33 56a30462 bc4bc342 7dcc809b 6fb71a0c f6ebf3a7 c435627c 54cf3bfe 2ee36d9d 92a1a8f3 0750ebcc b63cad1b b25570ed 7e6cdbc7 ae914f23 94769f2c 062982f8 5f60bc2d 3db7ecdd 2d8b42fb 80f85c54 0e475b3d 02594e5e d48fff14 cbc7f427 611600a6 4c099644 4a2ca7b8 0fc8777c 5495b18a 73b63d07 88d61634 91a6f311 4ca9c0e8 195ecf43 d2ccefea 8d1dcf21 22178c3c 0d15e5aa 1592af8e 01abf2cf 3250e604 4160e048 ea605be2 62379be5 70fe08bd 23771dab 499a9b57 44e840c9 36595b52 44493c23 63c6a89b 31b997dd 42ebd30b 08c64000 4c18d9cf 8cad4217 4b930a10 4261267c 778ce436
TCGA-OV, Indels
200 150 100 50 0
4.0% 5.4% 6.8% 9.1% 2.4% 9.5% 13.2% 6.0% 1.8% 11.2% 6.0% 4.9% 5.6% 10.9% 5.6% 6.0% 6.2% 8.2% 7.8% 2.6% 7.8% 11.4% 5.4% 3.8% 7.8% 9.0% 7.4% 2.6% 1.7% 4.2% 0.0% 6.5% 4.9% 6.1% 7.0% 2.8% 2.9% 12.5% 2.6% 2.4% 17.6% 12.5% 0.0% 2.6% 20.0% 0.0% 6.7% 8.1% 5.3% 6.7% 5.6% 6.5% 10.5% 3.6% 16.2% 0.0% 6.9% 4.0% 0.0% 0.0% 20.0% 0.0% 0.0%
374ea8df 97efb80d 05eb8bd5 d73a0a33 56a30462 bc4bc342 7dcc809b 6fb71a0c f6ebf3a7 c435627c 54cf3bfe 2ee36d9d 92a1a8f3 0750ebcc b63cad1b b25570ed 7e6cdbc7 ae914f23 94769f2c 062982f8 5f60bc2d 3db7ecdd 2d8b42fb 80f85c54 0e475b3d 02594e5e d48fff14 cbc7f427 611600a6 4c099644 4a2ca7b8 0fc8777c 5495b18a 73b63d07 88d61634 91a6f311 4ca9c0e8 195ecf43 d2ccefea 8d1dcf21 22178c3c 0d15e5aa 1592af8e 01abf2cf 3250e604 4160e048 ea605be2 62379be5 70fe08bd 23771dab 499a9b57 44e840c9 36595b52 44493c23 63c6a89b 31b997dd 42ebd30b 08c64000 4c18d9cf 8cad4217 4b930a10 4261267c 778ce436
TCGA-UCEC, SNVs
6,000 4,000 2,000 0
13.1% 8.3% 9.3% 8.1% 9.8% 9.7% 5.7% 10.3% 9.5% 13.6%
e8c58d8b 129a49d4 0305db4a c7b3ac87 c8fb94dd b8588e0f 5d39e9a2 e31db89c 24434832 001e0309
TCGA-UCEC, Indels
10,000 7,500 5,000 2,500 0
3.8% 4.9% 5.3% 3.1% 7.5% 12.0% 4.8% 11.3% 5.4% 3.8%
e8c58d8b 129a49d4 0305db4a c7b3ac87 c8fb94dd b8588e0f 5d39e9a2 e31db89c 24434832 001e0309

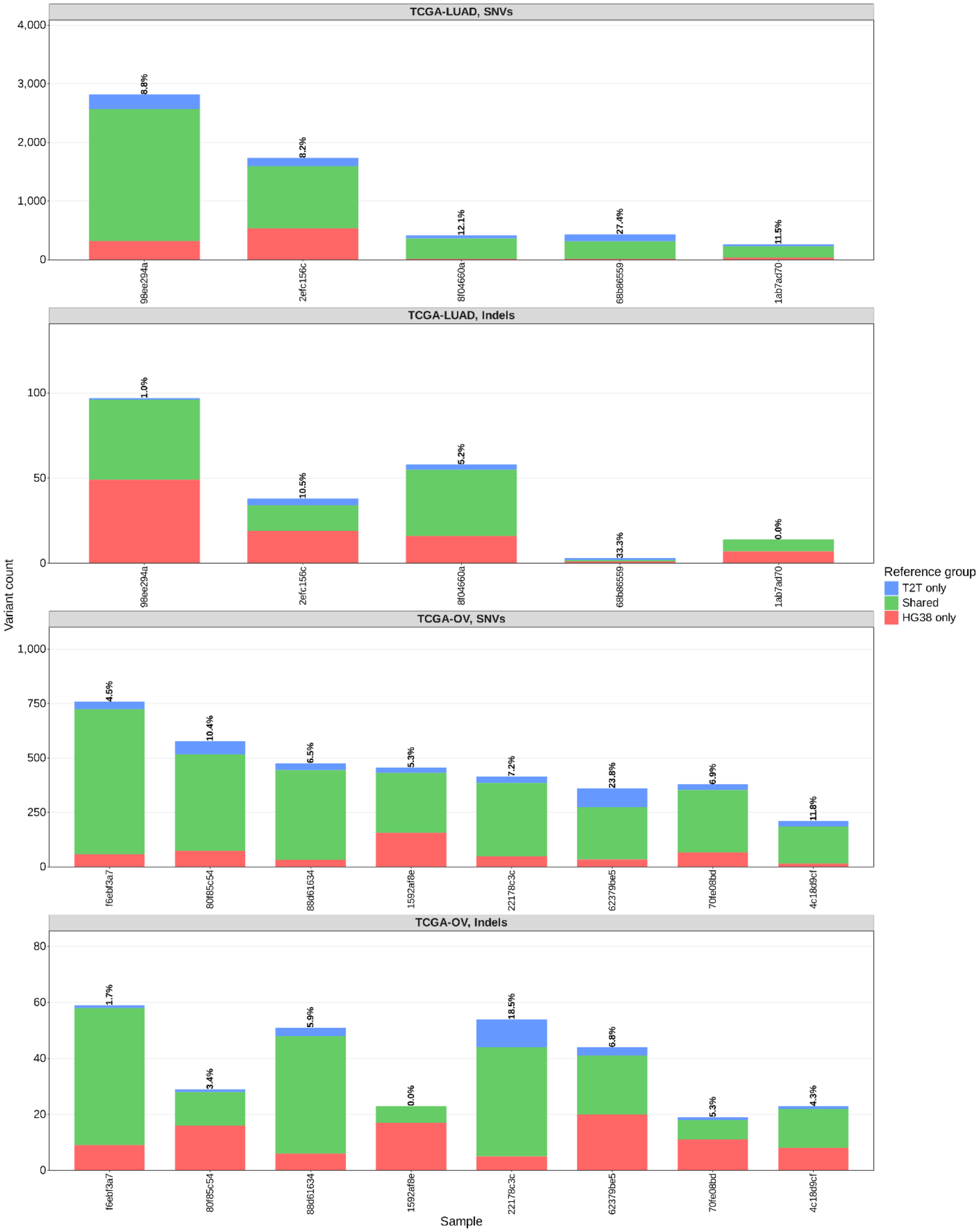

TCGA-LUAD, SNVs
4,000
3,000
2,000
1,000
0
8.8%
8.2%
12.1%
27.4%
11.5%
98ee294a
2efc156c
8f04660a
68b86559
1ab7ad70
TCGA-LUAD, Indels
100
50
0
1.0%
10.5%
5.2%
33.3%
0.0%
98ee294a
2efc156c
8f04660a
68b86559
1ab7ad70
TCGA-OV, SNVs
1,000
750
500
250
0
4.5%
10.4%
6.5%
5.3%
7.2%
23.8%
6.9%
11.8%
f6ebf3a7
80f85c54
88d61634
1592af8e
22178c3c
62379be5
70fe08bd
4c18d9cf
TCGA-OV, Indels
80
60
40
20
0
1.7%
3.4%
5.9%
0.0%
18.5%
6.8%
5.3%
4.3%
f6ebf3a7
80f85c54
88d61634
1592af8e
22178c3c
62379be5
70fe08bd
4c18d9cf
Variant count
Sample
Reference group
T2T only
Shared
HG38 only

J

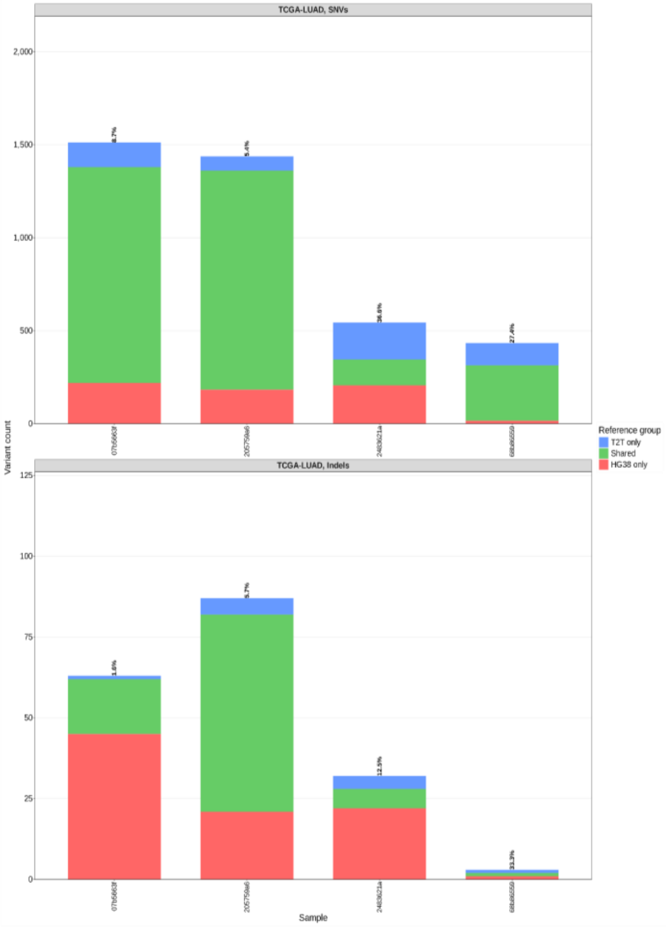


**Supplementary Figure S3. Tally of somatic SNVs and indels called against T2T-CHM13 and GRCh38 in TCGA tumours.** T2T only and HG38 only denote variants called against one reference only; Shared, variants called against both. Number of SNVs (top) and indels (bottom) per tumour across the whole genome and for all predicted effects, coloured by T2T only (blue), Shared (green) and HG38 only (red). GRCh38 calls were kept if they passed Strelka2 filters (FILTER = PASS) and had SomaticEVS $\geq 12$. T2T-CHM13 calls were **(A)** all PASS calls, without Random Forest filtering, or calls filtered by the Random Forest classifier at the **(B)** F1-, **(C)** F0.5- or **(D)** F2-optimised threshold. Only the 108 tumours in which both the tumour and the matched normal sample had at least 40% of bases covered at ≥30× are shown. The value above each bar is the percentage of that tumour's SNVs or indels, respectively, that are T2T only. **(E)-(F)** As in the previous figures, but restricted to alignable regions, with T2T-CHM13 calls filtered by the Random Forest classifier at the **(E)** F1-optimised or **(F)** F2-optimised threshold. Variants were removed from both callsets, before comparison, if any base of their reference allele overlapped a region of low 75-mer GEM mappability (not uniquely mappable; 531.2 Mb, 17.0% of the T2T-CHM13 genome). GRCh38 calls were removed after liftover to T2T-CHM13 coordinates, using the same regions. **(G)-(H)** As in the previous figures, with T2T-CHM13 calls filtered by the Random Forest classifier at the F2-optimised threshold, restricted to variants with a coding impact and shown separately for **(G)** chromosome 1 and **(H)** for all other chromosomes. **(I)-(J)** As in the previous figures, with T2T-CHM13 calls filtered at the F2-optimised threshold and restricted to variants with a coding impact, for tumours failing quality-control thresholds. **(I)** The 13 tumours (5 LUAD, 8 OV) failing the chimeric read-pair threshold, i.e. with more than 3% of reads in the normal or more than 4% in the tumour belonging to pairs mapped to different chromosomes. **(J)** The 4 LUAD tumours failing the coverage threshold, i.e. with less than 40% of bases covered at ≥30× in the tumour or the matched normal.

A

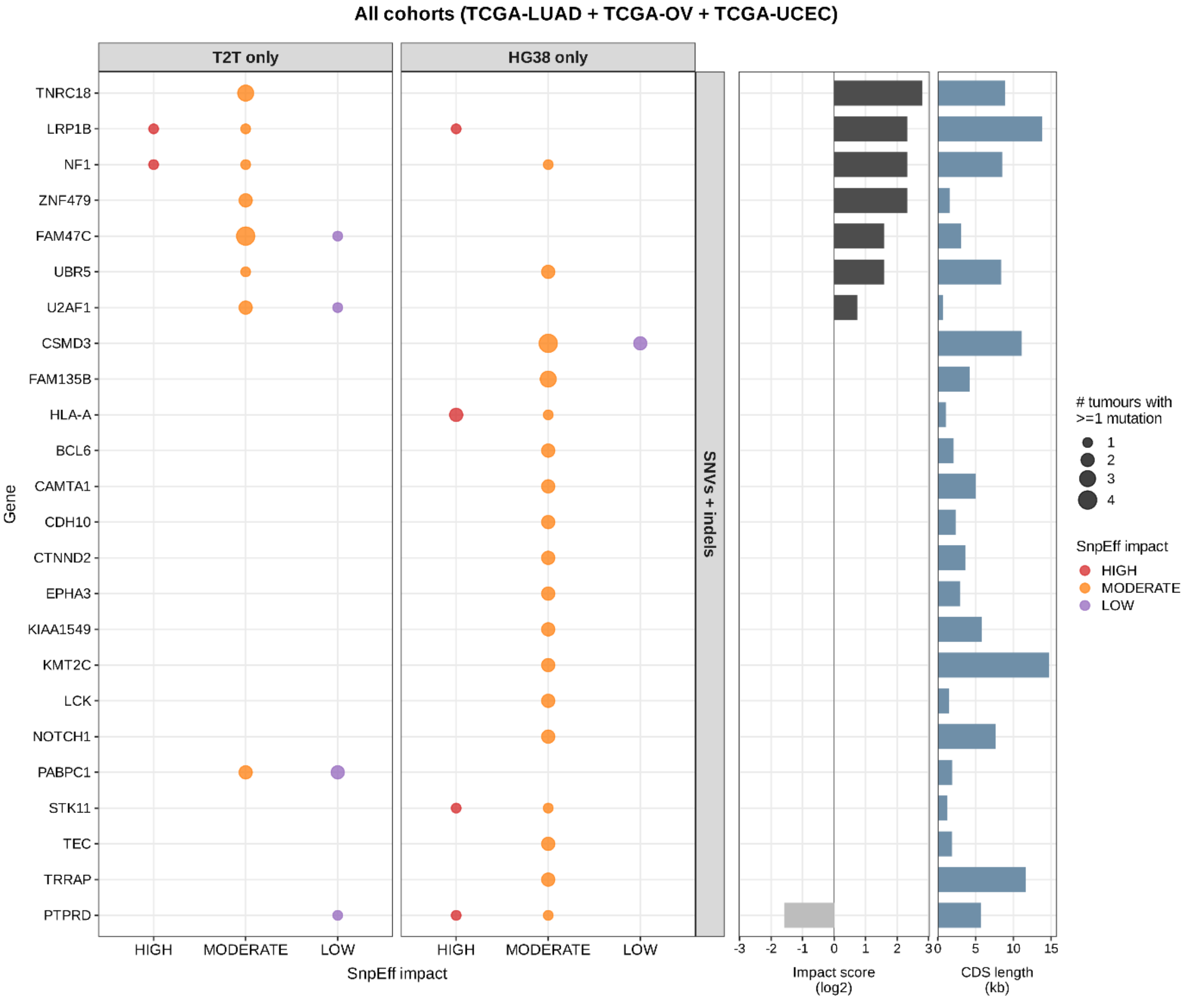

All cohorts (TCGA-LUAD + TCGA-OV + TCGA-UCEC)
T2T only
HG38 only
SNVs + indels
Gene
TNRC18
LRP1B
NF1
ZNF479
FAM47C
UBR5
U2AF1
CSMD3
FAM135B
HLA-A
BCL6
CAMTA1
CDH10
CTNND2
EPHA3
KIAA1549
KMT2C
LCK
NOTCH1
PABPC1
STK11
TEC
TRRAP
PTPRD
HIGH MODERATE LOW
HIGH MODERATE LOW
SnpEff impact
-3 -2 -1 0 1 2 3
Impact score (log2)
0 5 10 15
CDS length (kb)
### tumours with >=1 mutation
1
2
3
4
SnpEff impact
HIGH
MODERATE
LOW

B

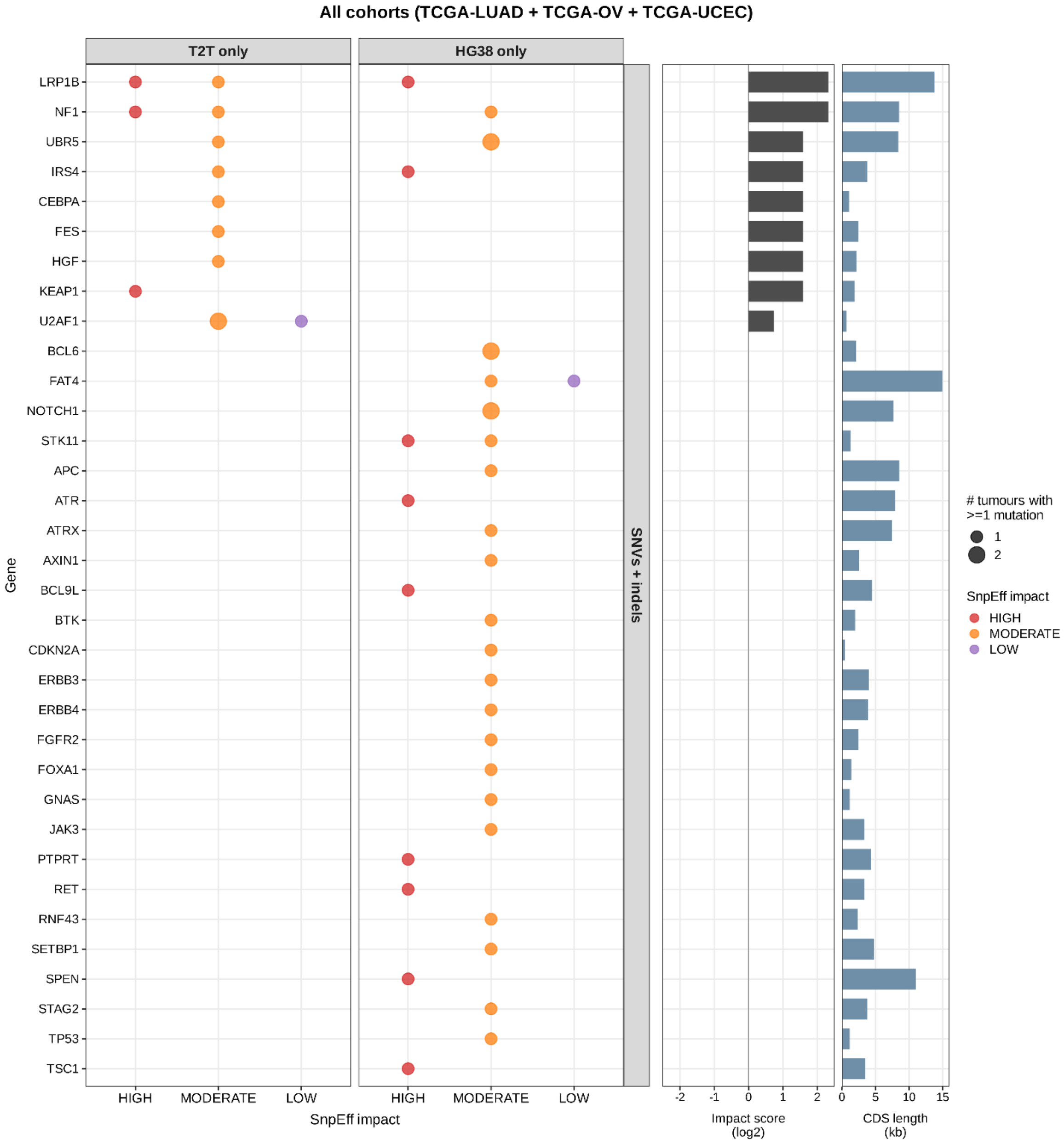

All cohorts (TCGA-LUAD + TCGA-OV + TCGA-UCEC)
T2T only
HG38 only
SNVs + indels
Gene
LRP1B
NF1
UBR5
IRS4
CEBPA
FES
HGF
KEAP1
U2AF1
BCL6
FAT4
NOTCH1
STK11
APC
ATR
ATRX
AXIN1
BCL9L
BTK
CDKN2A
ERBB3
ERBB4
FGFR2
FOXA1
GNAS
JAK3
PTPRT
RET
RNF43
SETBP1
SPEN
STAG2
TP53
TSC1
HIGH MODERATE LOW
HIGH MODERATE LOW
SnpEff impact
-2 -1 0 1 2
Impact score (log2)
0 5 10 15
CDS length (kb)
### tumours with >=1 mutation
1
2
SnpEff impact
HIGH
MODERATE
LOW

C

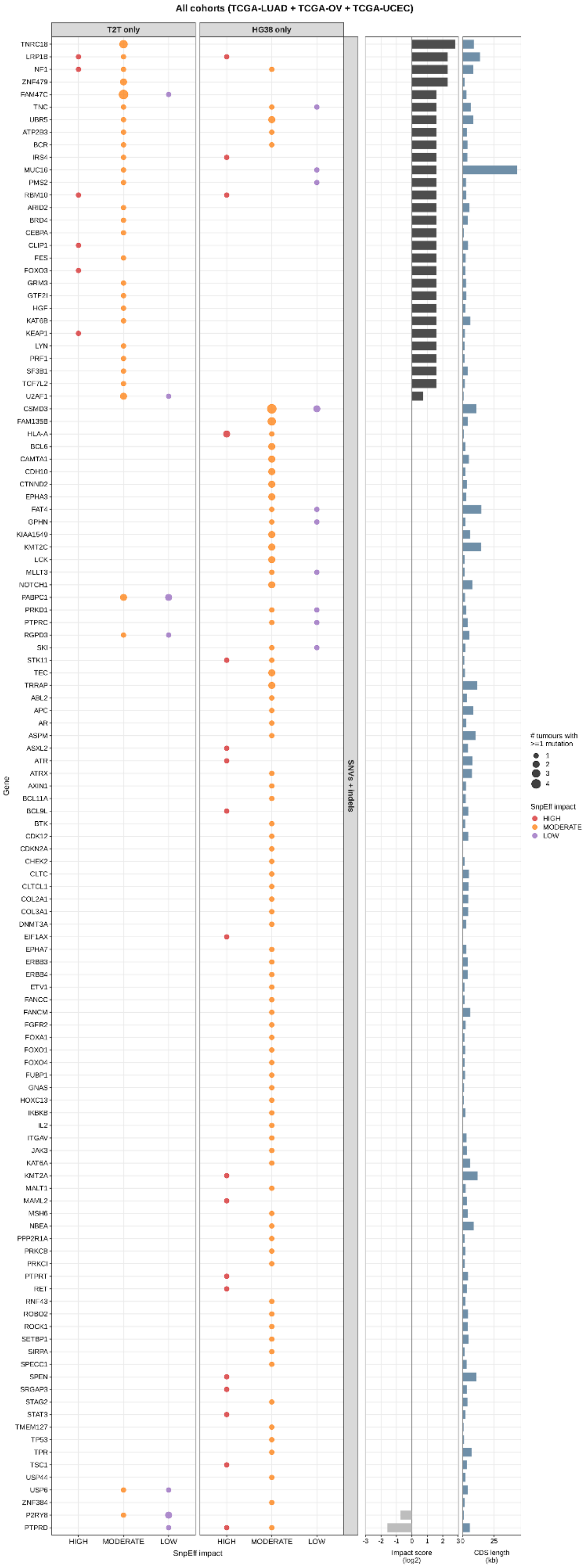

All cohorts (TCGA-LUAD + TCGA-OV + TCGA-UCEC)
T2T only
HG38 only
Gene
TNRC18
LRP1B
NF1
ZNF479
FAM47C
TNC
UBR5
ATP2B3
BCR
IRS4
MUC16
PMS2
RBM10
ARID2
BRD4
CEBPA
CLIP1
FES
FOXO3
GRM3
GTF2I
HGF
KAT6B
KEAP1
LYN
PRF1
SF3B1
TCF7L2
U2AF1
CSMD3
FAM135B
HLA-A
BCL6
CAMTA1
CDH10
CTNND2
EPHA3
FAT4
GPHN
KIAA1549
KMT2C
LCK
MLLT3
NOTCH1
PABPC1
PRKD1
PTPRC
RGPD3
SKI
STK11
TEC
TRRAP
ABL2
APC
AR
ASPM
ASXL2
ATR
ATRX
AXIN1
BCL11A
BCL9L
BTK
CDK12
CDKN2A
CHEK2
CLTC
CLTCL1
COL2A1
COL3A1
DNMT3A
EIF1AX
EPHA7
ERBB3
ERBB4
ETV1
FANCC
FANCM
FGFR2
FOXA1
FOXO1
FOXO4
FUBP1
GNAS
HOXC13
IKBKB
IL2
ITGAV
JAK3
KAT6A
KMT2A
MALT1
MAML2
MSH6
NBEA
PPP2R1A
PRKCB
PRKCI
PTPRT
RET
RNF43
ROBO2
ROCK1
SETBP1
SIRPA
SPECC1
SPEN
SRGAP3
STAG2
STAT3
TMEM127
TP53
TPR
TSC1
USP44
USP6
ZNF384
P2RY8
PTPRD
SNVs + indels
HIGH MODERATE LOW
HIGH MODERATE LOW
SnpEff impact
-3 -2 -1 0 1 2 3
Impact score (log2)
0 25
CDS length (kb)
### tumours with >=1 mutation
1
2
3
4
SnpEff impact
HIGH
MODERATE
LOW

D

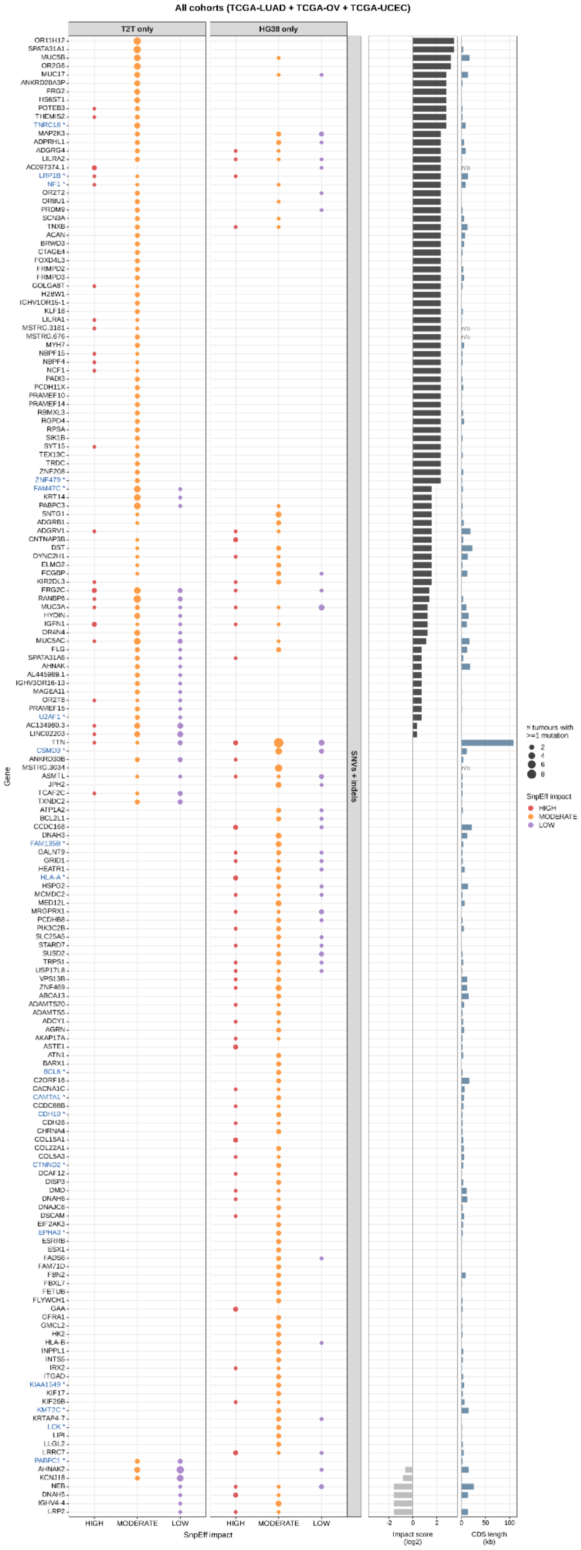


All cohorts (TCGA-LUAD + TCGA-OV + TCGA-UCEC)
T2T only
HG38 only
SNVs + indels
Gene
OR11H12
SPATA31A1
MUC5B
OR2G6
MUC17
ANKRD20A3P
FRG2
HS6ST1
POTEB3
THEMIS2
TNRC18 *
MAP2K3
ADPRHL1
ADGRG4
LILRA2
AC097374.1 n/a
LRP1B *
NF1 *
OR2T2
OR8U1
PRDM9
SCN3A
TNXB
ACAN
BRWD3
CTAGE4
FOXD4L3
FRMPD2
FRMPD3
GOLGA8T
H2BW1
IGHV1OR15-1
KLF18
LILRA1
MSTRG.3181 n/a
MSTRG.676 n/a
MYH7
NBPF15
NBPF4
NCF1
PADI3
PCDH11X
PRAMEF10
PRAMEF14
RBMXL3
RGPD4
RPSA
SIK1B
SYT15
TEX13C
TRDC
ZNF208
ZNF479 *
FAM47C *
KRT14
PABPC3
SNTG1
ADGRB1
ADGRV1
CNTNAP3B
DST
DYNC2H1
ELMO2
FCGBP
KIR2DL3
FRG2C
RANBP6
MUC3A
HYDIN
IGFN1
OR4N4
MUC5AC
FLG
SPATA31A6
AHNAK
AL445989.1
IGHV3OR16-13
MAGEA11
OR2T8
PRAMEF15
U2AF1 *
AC134980.3
LINC02203
TTN
CSMD3 *
ANKRD30B
MSTRG.3034 n/a
ASMTL
JPH2
TCAF2C
TXNDC2
ATP1A2
BCL2L1
CCDC168
DNAH3
FAM135B *
GALNT9
GRID1
HEATR1
HLA-A *
HSPG2
MCMDC2
MED12L
MRGPRX1
PCDHB8
PIK3C2B
SLC25A5
STARD7
SUSD2
TRPS1
USP17L8
VPS13B
ZNF469
ABCA13
ADAMTS20
ADAMTS5
ADCY1
AGRN
AKAP17A
ASTE1
ATN1
BARX1
BCL6 *
C2ORF16
CACNA1C
CAMTA1 *
CCDC88B
CDH10 *
CDH26
CHRNA4
COL15A1
COL22A1
COL5A3
CTNND2 *
DCAF12
DISP3
DMD
DNAH6
DNAJC6
DSCAM
EIF2AK3
EPHA3 *
ESRRB
ESX1
FADS6
FAM71D
FBN2
FBXL7
FETUB
FLYWCH1
GAA
GFRA1
GMCL2
HK2
HLA-B
INPPL1
INTS5
IRX2
ITGAD
KIAA1549 *
KIF17
KIF26B
KMT2C *
KRTAP4-7
LCK *
LIPI
LLGL2
LRRC7
PABPC1 *
AHNAK2
KCNJ18
NEB
DNAH5
IGHV4-4
LRP2
HIGH MODERATE LOW
HIGH MODERATE LOW
SnpEff impact
-2 0 2
Impact score (log2)
0 50 100
CDS length (kb)
### tumours with >=1 mutation
2
4
6
8
SnpEff impact
HIGH
MODERATE
LOW

**Supplementary Figure S4. Genes affected by somatic SNVs and indels called against T2T-CHM13 and GRCh38 in TCGA tumours.** Genes carrying reference-exclusive SNVs or indels, pooled across the three TCGA cohorts (108 tumours passing the coverage threshold; T2T-CHM13 calls filtered at the F2-optimised threshold, GRCh38 calls by PASS and SomaticEVS $\geq 12$). For each gene, bubbles give the number of tumours carrying at least one T2T only (left) or HG38 only (right) variant of each SnpEff impact (HIGH, red; MODERATE, orange; LOW, purple). Impacts were taken from a single transcript per gene: the MANE Select transcript mapped to T2T-CHM13, or the transcript with the longest coding sequence when there was no MANE match. Genes were shown when at least the indicated number of tumours carried a HIGH or MODERATE exclusive variant in either column. **(A)** All COSMIC Cancer Gene Census (CGC) genes, at least two tumours. **(B)** CGC core genes (Tier 1, with missense, nonsense, frameshift or splice-site mutations among the listed mutation types, and at least two somatic tumour types), at least one tumour. **(C)** All CGC genes, at least one tumour. **(D)** All genes, at least two tumours; for each column, the 100 genes with the most affected tumours were kept.

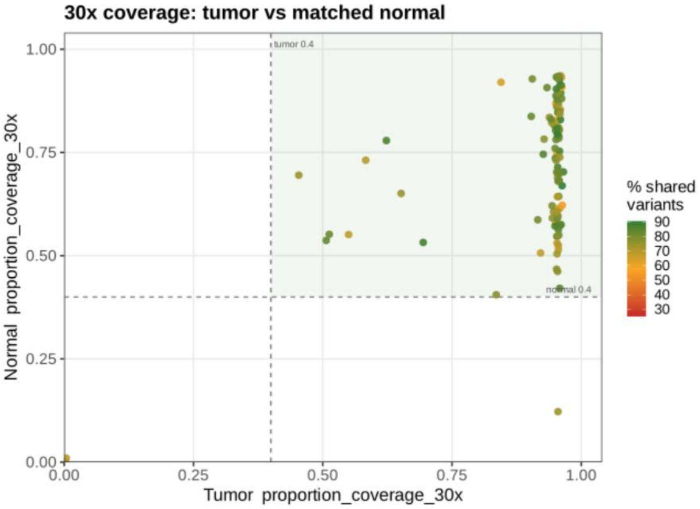

30x coverage: tumor vs matched normal
Normal proportion_coverage_30x
1.00
0.75
0.50
0.25
0.00
tumor 0.4
normal 0.4
0.00
0.25
0.50
0.75
1.00
Tumor proportion_coverage_30x
% shared variants
90
80
70
60
50
40
30


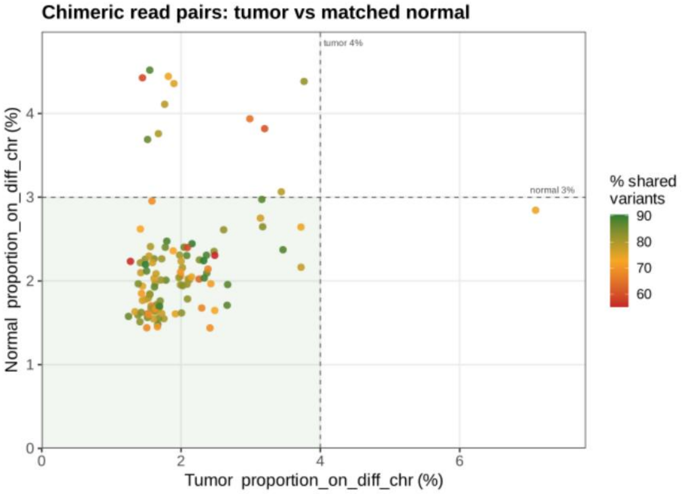

Chimeric read pairs: tumor vs matched normal
Normal proportion_on_diff_chr (%)
4
3
2
1
0
tumor 4%
normal 3%
0
2
4
6
Tumor proportion_on_diff_chr (%)
% shared variants
90
80
70
60


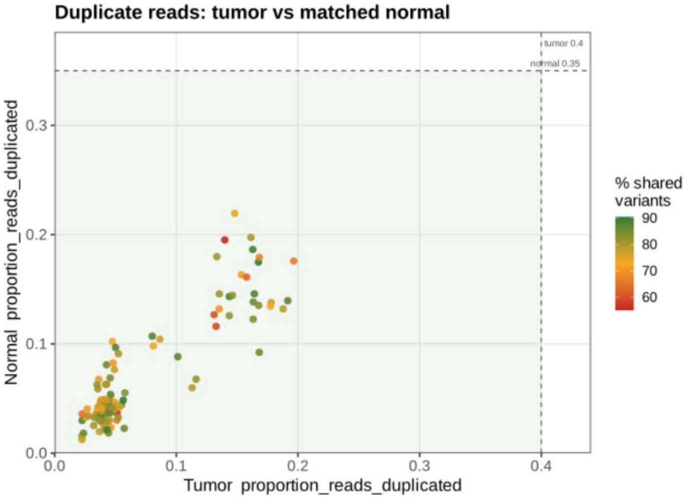

Duplicate reads: tumor vs matched normal
Normal proportion_reads_duplicated
0.3
0.2
0.1
0.0
tumor 0.4
normal 0.35
0.0
0.1
0.2
0.3
0.4
Tumor proportion_reads_duplicated
% shared variants
90
80
70
60

**Supplementary Figure S5.** Sequencing quality of the tumour–normal pairs and agreement between references, from GDC alignment metrics. Each pair coloured by the percentage of its SNVs and indels shared between references. Fraction of the genome covered at 30× in the tumour (x) and the matched normal (y) for all 112 sequenced pairs. Pairs below 0.4 in either sample (dashed lines) were excluded from all analyses. The shaded area marks the passing region. In the other 2 figures, each point is one TCGA tumour–normal pair passing the coverage threshold, with metrics taken from the GDC alignment QC. Points are coloured by the percentage of the pair's coding SNVs and indels that are Shared. The colour scale is centred on the median (80.2%) and is the same in all panels. T2T-CHM13 calls were filtered at the F2-optimised Random Forest threshold; GRCh38 by PASS and SomaticEVS ≥ 12 and restricted to coding impacts. Dashed lines mark the QC thresholds, and the shaded box contains the pairs within both. Top: percentage of reads in pairs mapped to different chromosomes (chimeric read pairs) in the tumour (x) and matched normal (y); thresholds 4% (tumour) and 3% (normal). Bottom: fraction of duplicate reads in the tumour (x) and matched normal (y); thresholds 0.40 (tumour) and 0.35 (normal). Top: all 108 pairs. Bottom: only the pairs within both thresholds (96 for chimeric read pairs, all 108 for duplicate reads), with axes zoomed to these pairs.

A

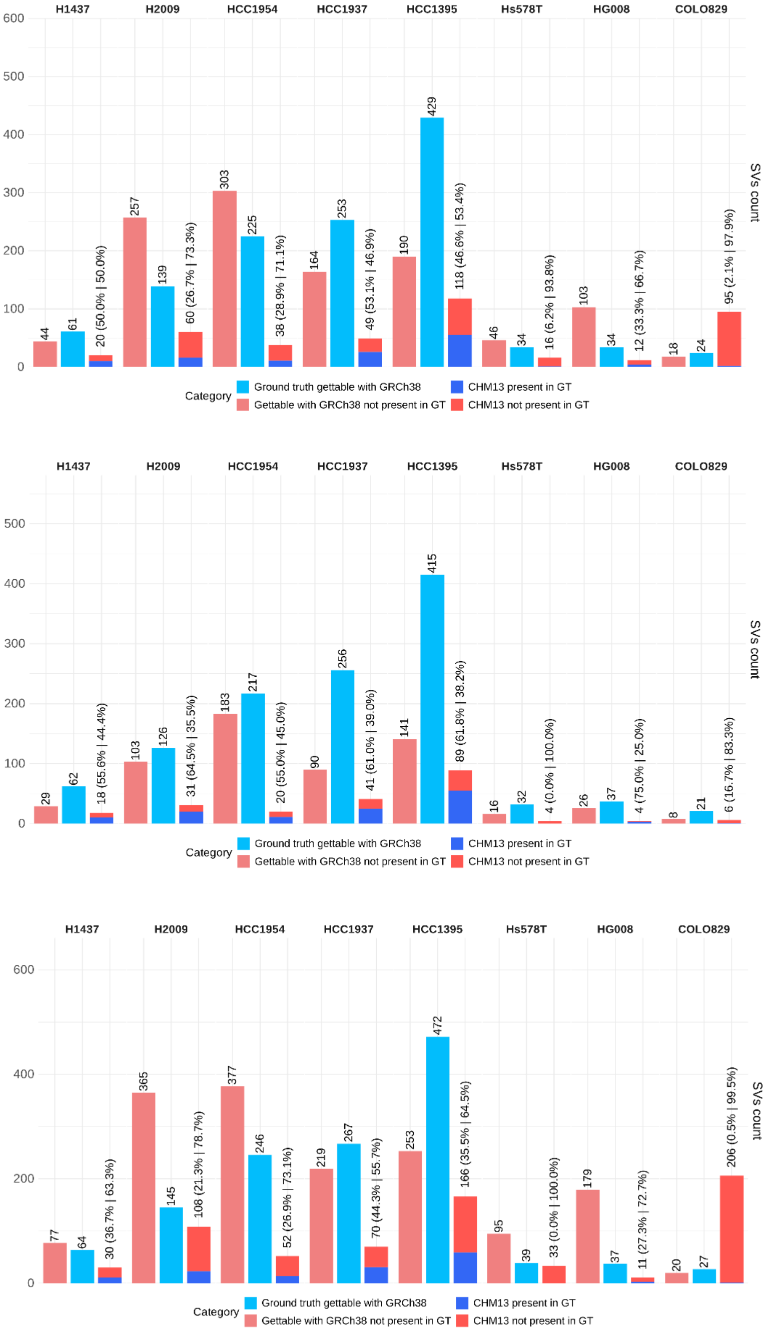

H1437
H2009
HCC1954
HCC1937
HCC1395
Hs578T
HG008
COLO829
600
500
400
300
200
100
0
SVs count
44
61
20 (50.0% | 50.0%)
257
139
60 (26.7% | 73.3%)
303
225
38 (28.9% | 71.1%)
164
253
49 (53.1% | 46.9%)
190
429
118 (46.6% | 53.4%)
46
34
16 (6.2% | 93.8%)
103
34
12 (33.3% | 66.7%)
18
24
95 (2.1% | 97.9%)
Category
Ground truth gettable with GRCh38
Gettable with GRCh38 not present in GT
CHM13 present in GT
CHM13 not present in GT
H1437
H2009
HCC1954
HCC1937
HCC1395
Hs578T
HG008
COLO829
500
400
300
200
100
0
SVs count
29
62
18 (55.6% | 44.4%)
103
126
31 (64.5% | 35.5%)
183
217
20 (55.0% | 45.0%)
90
256
41 (61.0% | 39.0%)
141
415
89 (61.8% | 38.2%)
16
32
4 (0.0% | 100.0%)
26
37
4 (75.0% | 25.0%)
8
21
6 (16.7% | 83.3%)
Category
Ground truth gettable with GRCh38
Gettable with GRCh38 not present in GT
CHM13 present in GT
CHM13 not present in GT
H1437
H2009
HCC1954
HCC1937
HCC1395
Hs578T
HG008
COLO829
600
400
200
0
SVs count
77
64
30 (36.7% | 63.3%)
365
145
108 (21.3% | 78.7%)
377
246
52 (26.9% | 73.1%)
219
267
70 (44.3% | 55.7%)
253
472
166 (35.5% | 64.5%)
95
39
33 (0.0% | 100.0%)
179
37
11 (27.3% | 72.7%)
20
27
206 (0.5% | 99.5%)
Category
Ground truth gettable with GRCh38
Gettable with GRCh38 not present in GT
CHM13 present in GT
CHM13 not present in GT

B

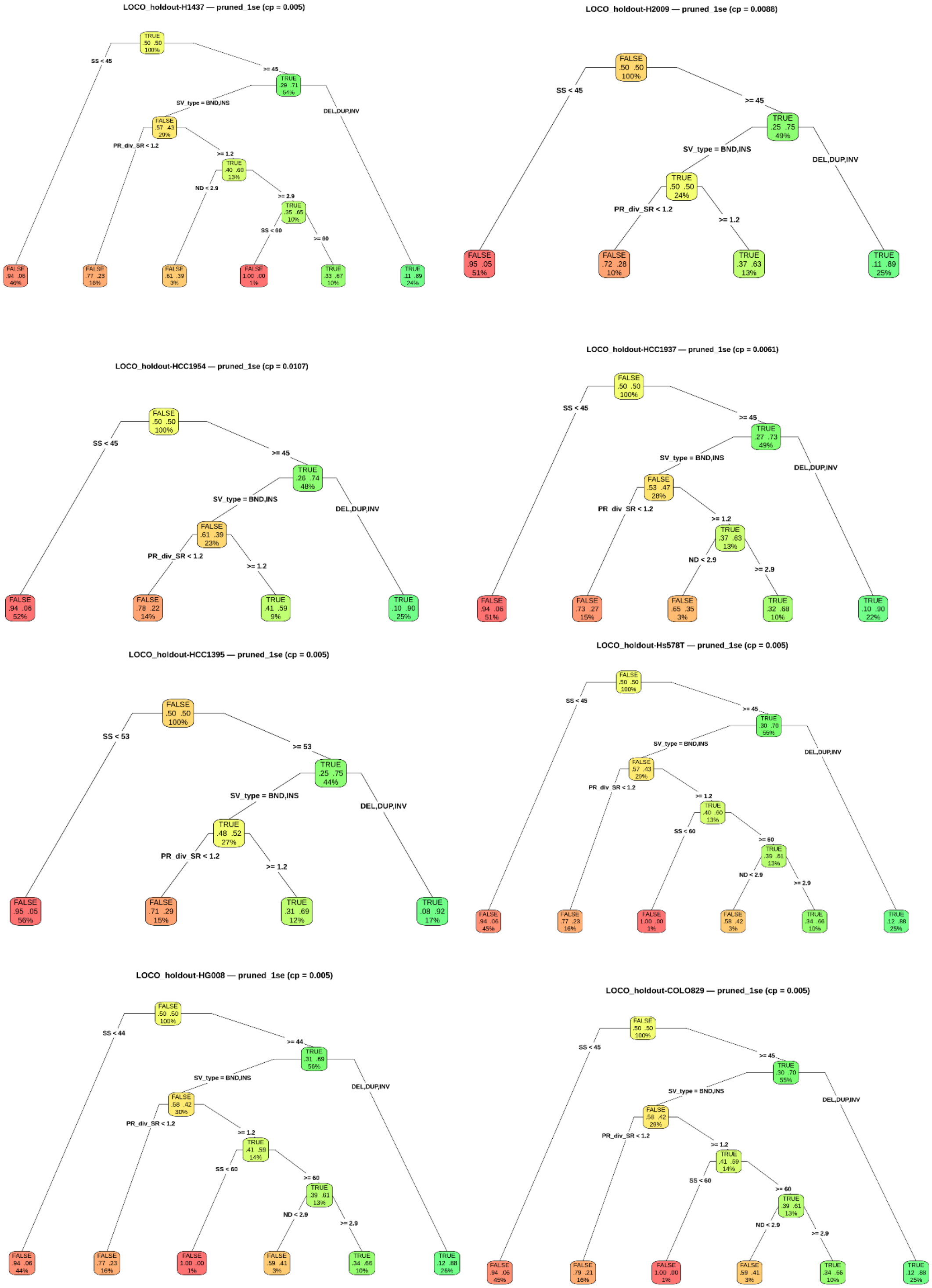

LOCO_holdout-H1437 — pruned_1se (cp = 0.005)
TRUE .50 .50 100%
SS < 45
>= 45
TRUE .29 .71 54%
SV_type = BND,INS
DEL,DUP,INV
FALSE .57 .43 29%
PR_div_SR < 1.2
>= 1.2
TRUE .40 .60 13%
ND < 2.9
>= 2.9
TRUE .35 .65 10%
SS < 60
>= 60
FALSE .94 .06 46%
FALSE .77 .23 16%
FALSE .61 .39 3%
FALSE 1.00 .00 1%
TRUE .33 .67 10%
TRUE .11 .89 24%

LOCO_holdout-H2009 — pruned_1se (cp = 0.0088)
FALSE .50 .50 100%
SS < 45
>= 45
TRUE .25 .75 49%
SV_type = BND,INS
DEL,DUP,INV
TRUE .50 .50 24%
PR_div_SR < 1.2
>= 1.2
FALSE .95 .05 51%
FALSE .72 .28 10%
TRUE .37 .63 13%
TRUE .11 .89 25%

LOCO_holdout-HCC1954 — pruned_1se (cp = 0.0107)
FALSE .50 .50 100%
SS < 45
>= 45
TRUE .26 .74 48%
SV_type = BND,INS
DEL,DUP,INV
FALSE .61 .39 23%
PR_div_SR < 1.2
>= 1.2
FALSE .94 .06 52%
FALSE .78 .22 14%
TRUE .41 .59 9%
TRUE .10 .90 25%

LOCO_holdout-HCC1937 — pruned_1se (cp = 0.0061)
FALSE .50 .50 100%
SS < 45
>= 45
TRUE .27 .73 49%
SV_type = BND,INS
DEL,DUP,INV
FALSE .53 .47 28%
PR_div_SR < 1.2
>= 1.2
TRUE .37 .63 13%
ND < 2.9
>= 2.9
FALSE .94 .06 51%
FALSE .73 .27 15%
FALSE .65 .35 3%
TRUE .32 .68 10%
TRUE .10 .90 22%

LOCO_holdout-HCC1395 — pruned_1se (cp = 0.005)
FALSE .50 .50 100%
SS < 53
>= 53
TRUE .25 .75 44%
SV_type = BND,INS
DEL,DUP,INV
TRUE .48 .52 27%
PR_div_SR < 1.2
>= 1.2
FALSE .95 .05 56%
FALSE .71 .29 15%
TRUE .31 .69 12%
TRUE .08 .92 17%

LOCO_holdout-Hs578T — pruned_1se (cp = 0.005)
FALSE .50 .50 100%
SS < 45
>= 45
TRUE .30 .70 55%
SV_type = BND,INS
DEL,DUP,INV
FALSE .57 .43 29%
PR_div_SR < 1.2
>= 1.2
TRUE .40 .60 13%
SS < 60
>= 60
TRUE .39 .61 13%
ND < 2.9
>= 2.9
FALSE .94 .06 45%
FALSE .77 .23 16%
FALSE 1.00 .00 1%
FALSE .58 .42 3%
TRUE .34 .66 10%
TRUE .12 .88 25%

LOCO_holdout-HG008 — pruned_1se (cp = 0.005)
FALSE .50 .50 100%
SS < 44
>= 44
TRUE .31 .69 56%
SV_type = BND,INS
DEL,DUP,INV
FALSE .58 .42 30%
PR_div_SR < 1.2
>= 1.2
TRUE .41 .59 14%
SS < 60
>= 60
TRUE .39 .61 13%
ND < 2.9
>= 2.9
FALSE .94 .06 44%
FALSE .77 .23 16%
FALSE 1.00 .00 1%
FALSE .59 .41 3%
TRUE .34 .66 10%
TRUE .12 .88 26%

LOCO_holdout-COLO829 — pruned_1se (cp = 0.005)
FALSE .50 .50 100%
SS < 45
>= 45
TRUE .30 .70 55%
SV_type = BND,INS
DEL,DUP,INV
FALSE .58 .42 29%
PR_div_SR < 1.2
>= 1.2
TRUE .41 .59 14%
SS < 60
>= 60
TRUE .39 .61 13%
ND < 2.9
>= 2.9
FALSE .94 .06 45%
FALSE .79 .21 16%
FALSE 1.00 .00 1%
FALSE .59 .41 3%
TRUE .34 .66 10%
TRUE .12 .88 25%

**Supplementary Figure S6. Somatic structural variant filtering and benchmarking. (A)** Somatic structural variants called against T2T-CHM13 and GRCh38. Short-read SV calls per cell line compared with the long-read ground truth (GT) over the eight cell lines. For each cell line, the first bar shows GRCh38 calls absent from the GT; the second, GT SVs recovered by GRCh38 calls; and the third, SVs called against T2T-CHM13 but not GRCh38 (CHM13-unique), split into those present in the GT (blue) and absent from it (red). The label above the third bar gives the number of CHM13-unique calls and the percentages present in and absent from the GT. (i) 60% tumour purity and (iii) 90% tumour purity, with Manta PASS calls only for both references (no decision-tree filtering). (ii) 90% tumour purity, with both references filtered as in Fig. 3A: split-read and paired-read support of at least one read, then the decision tree. **(B)** Leave-one-cell-line-out (LOCO) validation of the SV decision tree. For each of the eight cell lines, a tree was trained on the T2T-CHM13 and T2T-CHM13 shared with hg38 SV calls of the other seven and evaluated on the held-out line. Each tree used the same training calls, features and settings as the final tree trained on all eight cell lines (Fig. 4B). Each panel is titled with the held-out cell line and the complexity parameter (cp) of the pruned tree. Each node shows the predicted class (TRUE, present in the GT; FALSE, absent), the class probabilities (FALSE, TRUE) weighted to equal class priors and the percentage of training calls reaching it; split values are rounded.

A

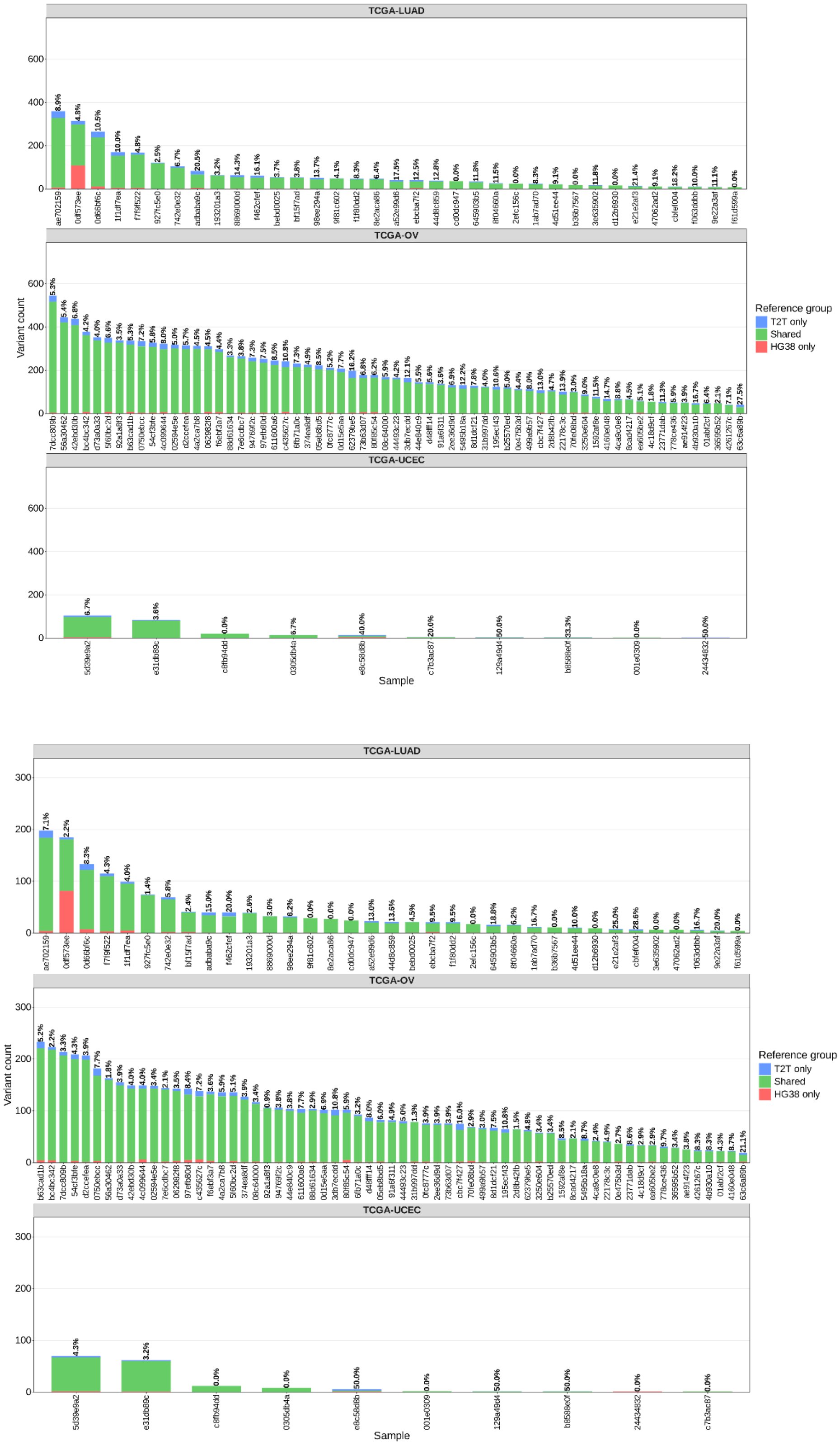

TCGA-LUAD
600
400
200
0
8.9% 4.8% 10.5% 10.0% 4.8% 2.5% 6.7% 20.5% 3.2% 14.3% 16.1% 3.7% 3.8% 13.7% 4.1% 8.3% 6.4% 17.5% 12.5% 12.8% 0.0% 11.8% 11.5% 0.0% 8.3% 9.1% 0.0% 11.8% 0.0% 21.4% 9.1% 18.2% 10.0% 11.1% 0.0%
ae702159 0df573ee 0d66bf6c 1f1df7ea f7f9f522 927fc5e0 742e0e32 adbaba9c 193201a3 8869000d f462cfef bebd0025 bf15f7ad 98ee294a 9f81c602 f1f80dd2 8e2aca86 a52e99d6 ebcba7f2 44d8c859 cd0dc947 645903b5 8f04660a 2efc156c 1ab7ad70 4d51ee44 b36b7567 3e635902 d12b6930 e21e2af3 47062ad2 cbfef004 f063ddbb 9e22a3af f61d599a
TCGA-OV
600
400
200
0
Variant count
5.3% 5.4% 6.8% 4.2% 4.0% 6.6% 3.5% 5.3% 7.2% 5.8% 8.0% 5.0% 5.7% 4.5% 4.5% 4.4% 3.3% 3.8% 7.3% 7.5% 8.5% 10.8% 7.3% 4.9% 8.5% 5.2% 7.7% 16.2% 6.8% 6.2% 5.9% 4.2% 12.1% 5.5% 5.6% 3.6% 6.9% 12.2% 7.8% 4.0% 10.6% 5.0% 4.4% 8.0% 13.0% 4.7% 13.9% 3.0% 9.0% 11.5% 14.7% 8.8% 4.5% 5.1% 1.8% 11.3% 5.9% 3.9% 16.7% 6.4% 2.1% 7.1% 27.5%
7dcc809b 56a30462 42ebd30b bc4bc342 d73a0a33 5f60bc2d 92a1a8f3 b63cad1b 0750ebcc 54cf3bfe 4c099644 02594e5e d2ccefea 4a2ca7b8 062982f8 f6ebf3a7 88d61634 7e6cdbc7 94769f2c 97efb80d 611600a6 c435627c 6fb71a0c 374ea8df 05eb8bd5 0fc8777c 0d15e5aa 62379be5 73b63d07 80f85c54 08c64000 44493c23 3db7ecdd 44e840c9 d48fff14 91a6f311 2ee36d9d 5495b18a 8d1dcf21 31b997dd 195ecf43 b25570ed 0e475b3d 499a9b57 cbc7f427 2d8b42fb 22178c3c 70fe08bd 3250e604 1592af8e 4160e048 4ca9c0e8 8cad4217 ea605be2 4c18d9cf 23771dab 778ce436 ae914f23 4b930a10 01abf2cf 36595b52 4261267c 63c6a89b
TCGA-UCEC
600
400
200
0
6.7% 3.6% 0.0% 6.7% 40.0% 20.0% 50.0% 33.3% 0.0% 50.0%
5d39e9a2 e31db89c c8fb94dd 0305db4a e8c58d8b c7b3ac87 129a49d4 b8588e0f 001e0309 24434832
Sample
Reference group
T2T only
Shared
HG38 only
TCGA-LUAD
300
200
100
0
7.1% 2.2% 8.3% 4.3% 4.0% 1.4% 5.8% 2.4% 15.0% 20.0% 2.6% 3.0% 6.2% 0.0% 0.0% 0.0% 13.0% 13.6% 4.5% 9.5% 9.5% 0.0% 18.8% 6.2% 16.7% 0.0% 10.0% 0.0% 25.0% 28.6% 0.0% 0.0% 16.7% 20.0% 0.0%
ae702159 0df573ee 0d66bf6c f7f9f522 1f1df7ea 927fc5e0 742e0e32 bf15f7ad adbaba9c f462cfef 193201a3 8869000d 98ee294a 9f81c602 8e2aca86 cd0dc947 a52e99d6 44d8c859 bebd0025 ebcba7f2 f1f80dd2 2efc156c 645903b5 8f04660a 1ab7ad70 b36b7567 4d51ee44 d12b6930 e21e2af3 cbfef004 3e635902 47062ad2 f063ddbb 9e22a3af f61d599a
TCGA-OV
300
200
100
0
Variant count
5.2% 2.2% 3.3% 4.3% 3.9% 7.7% 1.8% 3.9% 4.0% 4.0% 3.4% 2.1% 3.5% 8.4% 7.2% 3.6% 5.9% 5.1% 3.9% 3.4% 0.9% 3.8% 3.8% 7.7% 2.9% 6.9% 10.8% 5.9% 3.2% 8.0% 6.0% 4.9% 5.0% 1.3% 3.9% 3.9% 3.9% 16.0% 2.9% 3.0% 7.5% 10.8% 1.5% 4.8% 3.4% 3.4% 8.5% 2.1% 8.7% 2.4% 4.9% 2.7% 8.6% 2.9% 2.9% 9.7% 3.4% 3.8% 8.3% 8.3% 4.3% 8.7% 21.1%
b63cad1b bc4bc342 7dcc809b 54cf3bfe d2ccefea 0750ebcc 56a30462 d73a0a33 42ebd30b 4c099644 02594e5e 7e6cdbc7 062982f8 97efb80d c435627c f6ebf3a7 4a2ca7b8 5f60bc2d 374ea8df 08c64000 92a1a8f3 94769f2c 44e840c9 611600a6 88d61634 0d15e5aa 3db7ecdd 80f85c54 6fb71a0c d48fff14 05eb8bd5 91a6f311 44493c23 31b997dd 0fc8777c 2ee36d9d 73b63d07 cbc7f427 70fe08bd 499a9b57 8d1dcf21 195ecf43 2d8b42fb 62379be5 3250e604 b25570ed 1592af8e 8cad4217 5495b18a 4ca9c0e8 22178c3c 0e475b3d 23771dab 4c18d9cf ea605be2 778ce436 36595b52 ae914f23 4261267c 4b930a10 01abf2cf 4160e048 63c6a89b
TCGA-UCEC
300
200
100
0
4.3% 3.2% 0.0% 0.0% 50.0% 0.0% 50.0% 50.0% 0.0% 0.0%
5d39e9a2 e31db89c c8fb94dd 0305db4a e8c58d8b 001e0309 129a49d4 b8588e0f 24434832 c7b3ac87
Sample
Reference group
T2T only
Shared
HG38 only

B

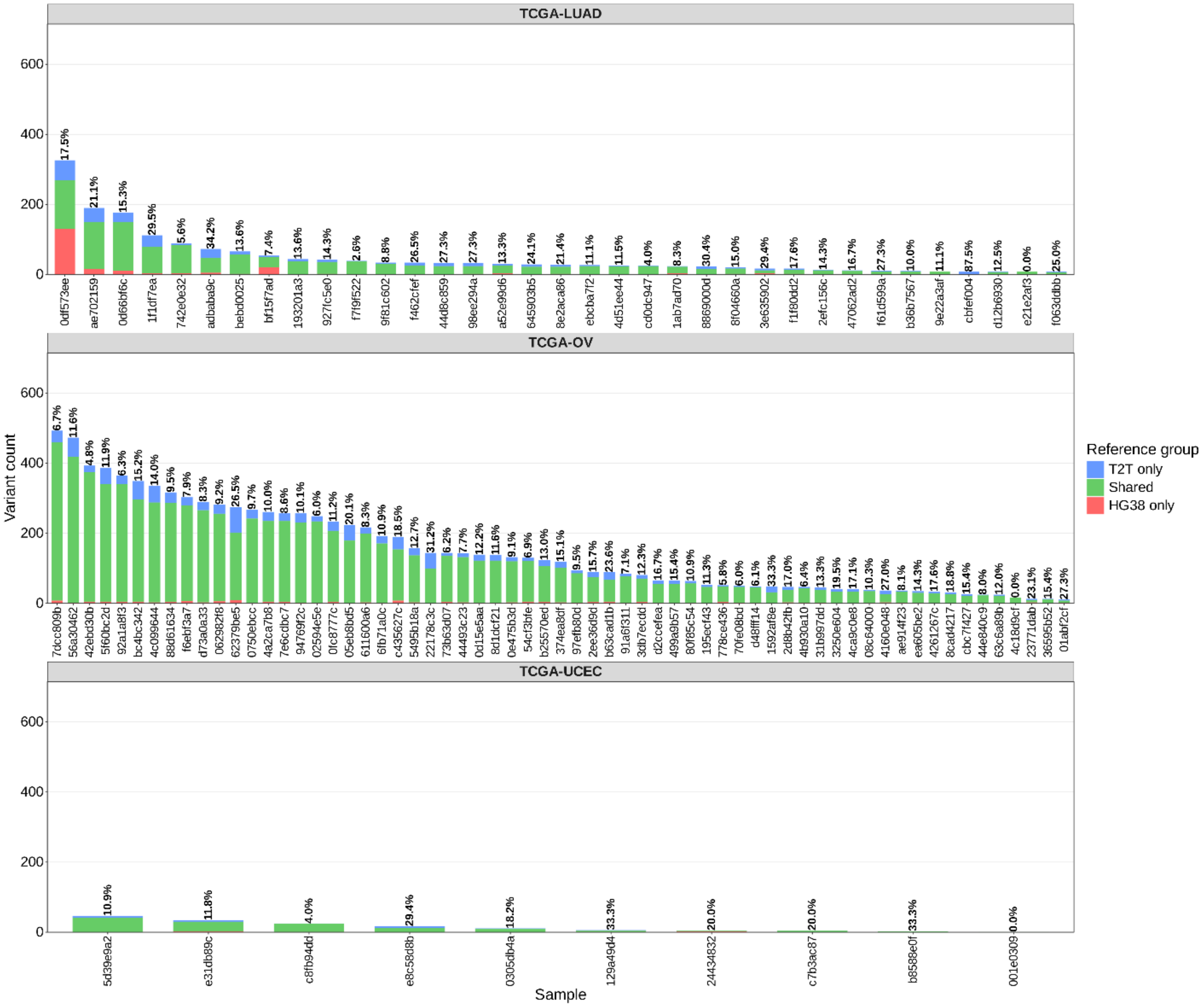


Variant count
TCGA-LUAD
600
400
200
0
17.5% 0df573ee
21.1% ae702159
15.3% 0d66bf6c
29.5% 1f1df7ea
5.6% 742e0e32
34.2% adbaba9c
13.6% bebd0025
7.4% bf15f7ad
13.6% 193201a3
14.3% 927fc5e0
2.6% f7f9f522
8.8% 9f81c602
26.5% f462cfef
27.3% 44d8c859
27.3% 98ee294a
13.3% a52e99d6
24.1% 645903b5
21.4% 8e2aca86
11.1% ebcba7f2
11.5% 4d51ee44
4.0% cd0dc947
8.3% 1ab7ad70
30.4% 8869000d
15.0% 8f04660a
29.4% 3e635902
17.6% f1f80dd2
14.3% 2efc156c
16.7% 47062ad2
27.3% f61d599a
10.0% b36b7567
11.1% 9e22a3af
87.5% cbfef004
12.5% d12b6930
0.0% e21e2af3
25.0% f063ddbb
TCGA-OV
600
400
200
0
6.7% 7dcc809b
11.6% 56a30462
4.8% 42ebd30b
11.9% 5f60bc2d
6.3% 92a1a8f3
15.2% bc4bc342
14.0% 4c099644
9.5% 88d61634
7.9% f6ebf3a7
8.3% d73a0a33
9.2% 062982f8
26.5% 62379be5
9.7% 0750ebcc
10.0% 4a2ca7b8
8.6% 7e6cdbc7
10.1% 94769f2c
6.0% 02594e5e
11.2% 0fc8777c
20.1% 05eb8bd5
8.3% 611600a6
10.9% 6fb71a0c
18.5% c435627c
12.7% 5495b18a
31.2% 22178c3c
6.2% 73b63d07
7.7% 44493c23
12.2% 0d15e5aa
11.6% 8d1dcf21
9.1% 0e475b3d
6.9% 54cf3bfe
13.0% b25570ed
15.1% 374ea8df
9.5% 97efb80d
15.7% 2ee36d9d
23.6% b63cad1b
7.1% 91a6f311
12.3% 3db7ecdd
16.7% d2ccefea
15.4% 499a9b57
10.9% 80f85c54
11.3% 195ecf43
5.8% 778ce436
6.0% 70fe08bd
6.1% d48fff14
33.3% 1592af8e
17.0% 2d8b42fb
6.4% 4b930a10
13.3% 31b997dd
19.5% 3250e604
17.1% 4ca9c0e8
10.3% 08c64000
27.0% 4160e048
8.1% ae914f23
14.3% ea605be2
17.6% 4261267c
18.8% 8cad4217
15.4% cbc7f427
8.0% 44e840c9
12.0% 63c6a89b
0.0% 4c18d9cf
23.1% 23771dab
15.4% 36595b52
27.3% 01abf2cf
TCGA-UCEC
600
400
200
0
10.9% 5d39e9a2
11.8% e31db89c
4.0% c8fb94dd
29.4% e8c58d8b
18.2% 0305db4a
33.3% 129a49d4
20.0% 24434832
20.0% c7b3ac87
33.3% b8588e0f
0.0% 001e0309
Sample
Reference group
T2T only
Shared
HG38 only

C

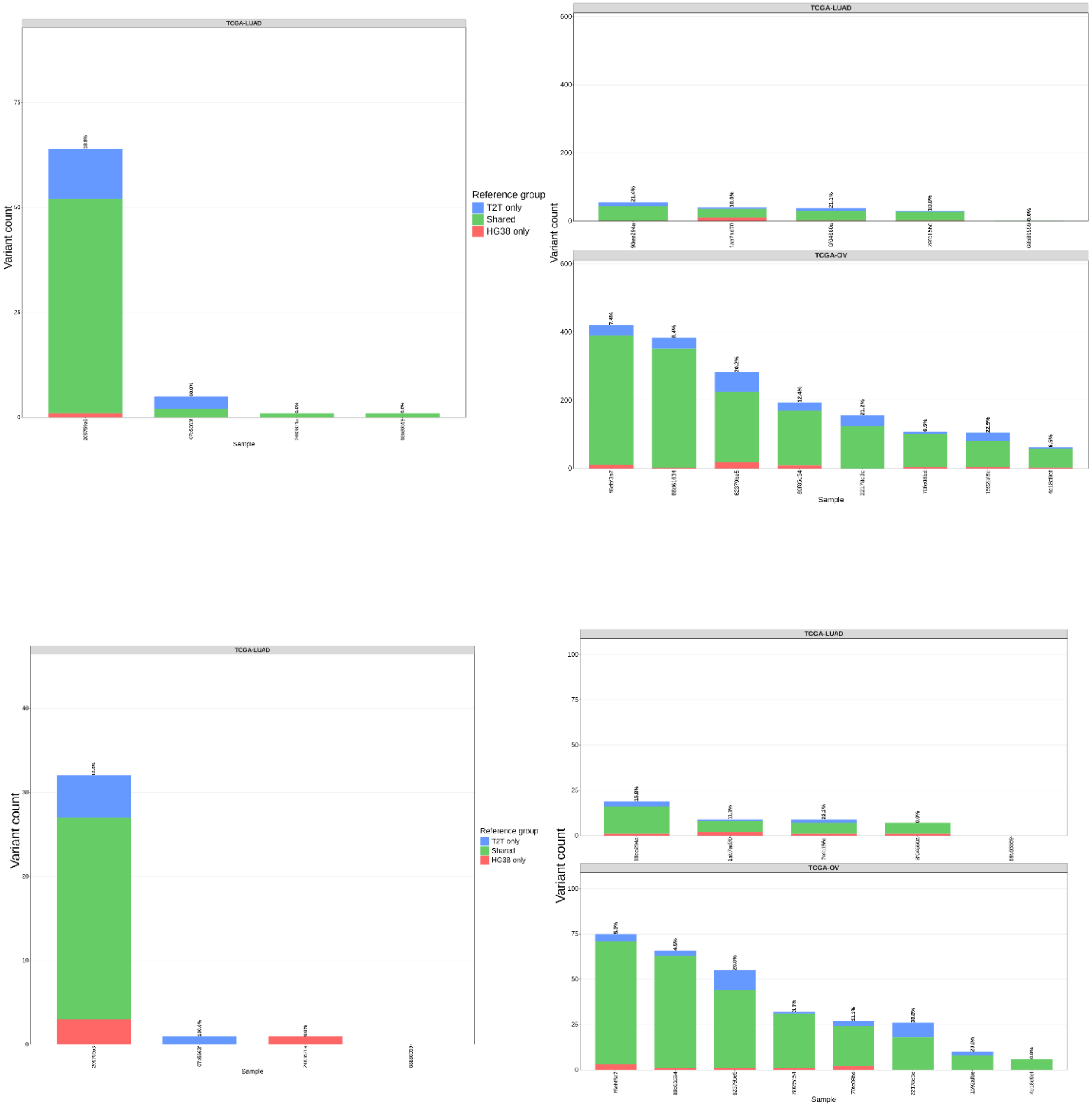


**Supplementary Figure S7. Somatic structural variant tally in TCGA genomes analyzed. (A)** Reference-private SVs in the 108 TCGA tumours passing the coverage threshold (35 LUAD, 63 OV and 10 UCEC), with both references filtered without the decision tree. Calls from each reference were required to have at least one tumour split read and one paired read supporting the variant. Calls with Manta SOMATICSCORE < 50 were removed from both references. Bars show T2T only (blue), Shared (green) and HG38 only (red) SVs per tumour. The value above each bar is the percentage of the tumour's SVs that are T2T only. Top: all SVs. Bottom: SVs with a HIGH or MODERATE VEP impact on at least one transcript (coding regions). **(B)** As in Fig. 4D, but including all SVs (all regions) rather than only those with a HIGH or MODERATE VEP impact. Shown are the 108 TCGA tumours passing the coverage threshold, with calls from both references restricted to Manta PASS and filtered with the decision tree (Fig. 4B) before matching. Bars show T2T only (blue), Shared (green) and HG38 only (red) SVs per tumour. The value above each bar is the percentage of the tumour's SVs that are T2T only. **(C)** SVs in TCGA tumours failing quality control, under two filtering strategies. Left: the 4 LUAD tumours failing the coverage threshold (less than 40% of bases covered at ≥30× in the tumour or the matched normal). Right: the 13 tumours (5 LUAD, 8 OV) failing the chimeric read-pair threshold (more than 3% of reads in the normal or 4% in the tumour belonging to pairs mapped to different chromosomes). Top: all SVs, with both references filtered as in the SOMATICSCORE panel above (at least one supporting split read and paired read, and SOMATICSCORE ≥ 50 applied after matching). Bottom: SVs with a HIGH or MODERATE VEP impact, with both references filtered with the decision tree, as in Fig. 4D.

#### ***LRP1B***

ENST00000389484 / ENSP00000374135 | 4,599 aa | T2T-private: 2 variant(s) in 2 tumour(s) | HG38-private: 1 in 1 | Shared: 21 in 13

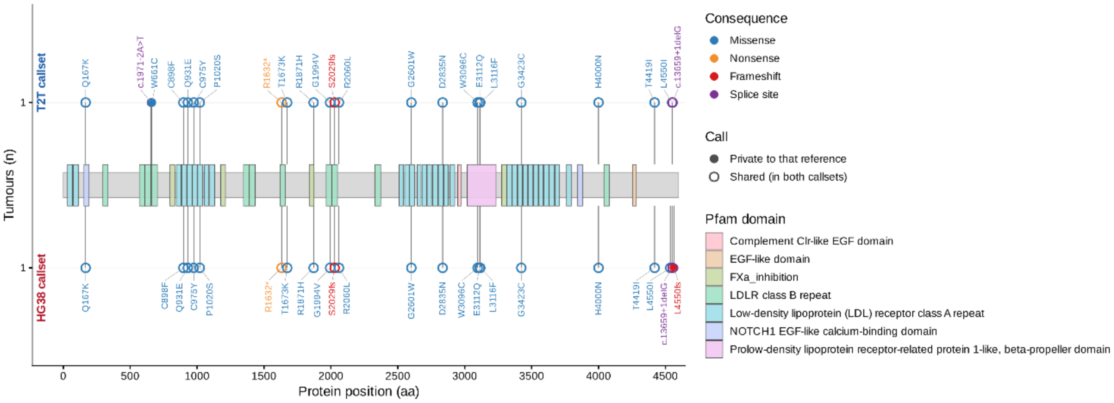



#### ***UBR5***

ENST00000520539 / ENSP00000429084 | 2,799 aa | T2T-private: 1 variant(s) in 1 tumour(s) | HG38-private: 2 in 2 | Shared: 8 in 5

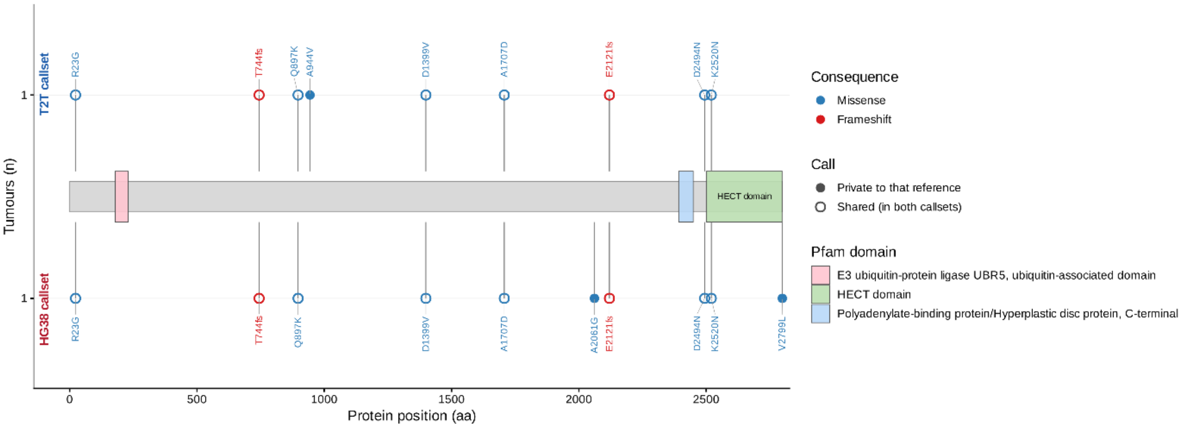



## ***NF1***

ENST00000358273 / ENSP00000351015 | 2,839 aa | T2T-private: 2 variant(s) in 2 tumour(s) | HG38-private: 1 in 1 | Shared: 6 in 6

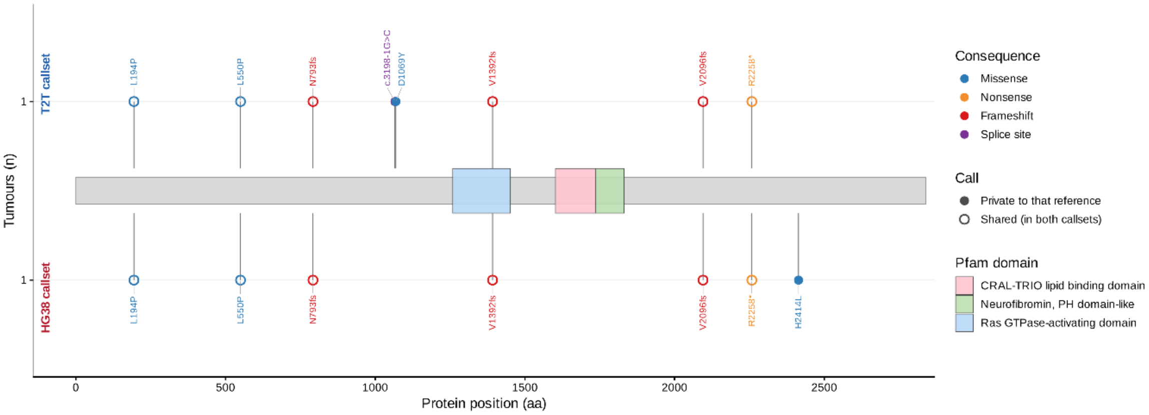

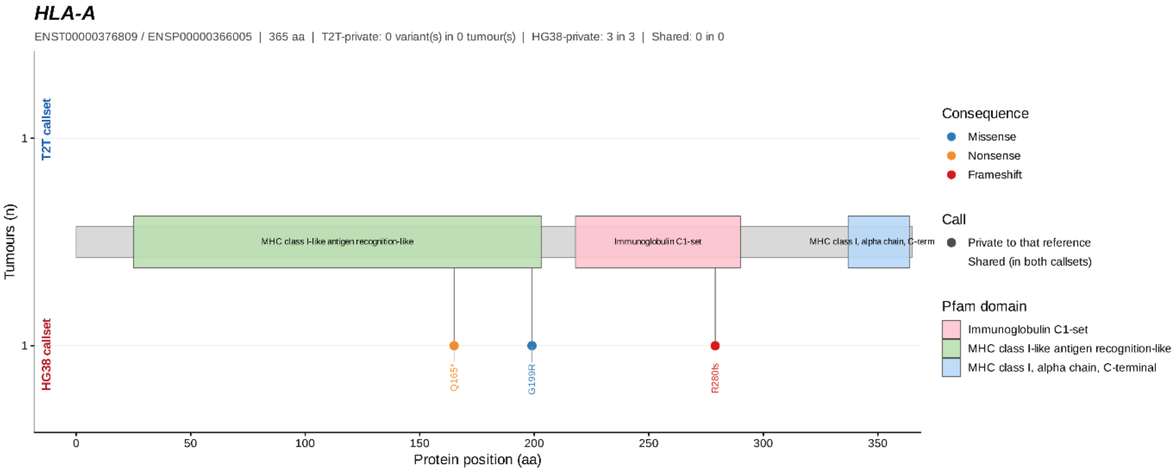

HLA-A
ENST00000376809 / ENSP00000366005 | 365 aa | T2T-private: 0 variant(s) in 0 tumour(s) | HG38-private: 3 in 3 | Shared: 0 in 0
Tumours (n)
T2T callset
HG38 callset
1
1
MHC class I-like antigen recognition-like
Immunoglobulin C1-set
MHC class I, alpha chain, C-term
Q165*
G199R
R280fs
0 50 100 150 200 250 300 350
Protein position (aa)
Consequence
Missense
Nonsense
Frameshift
Call
Private to that reference
Shared (in both callsets)
Pfam domain
Immunoglobulin C1-set
MHC class I-like antigen recognition-like
MHC class I, alpha chain, C-terminal


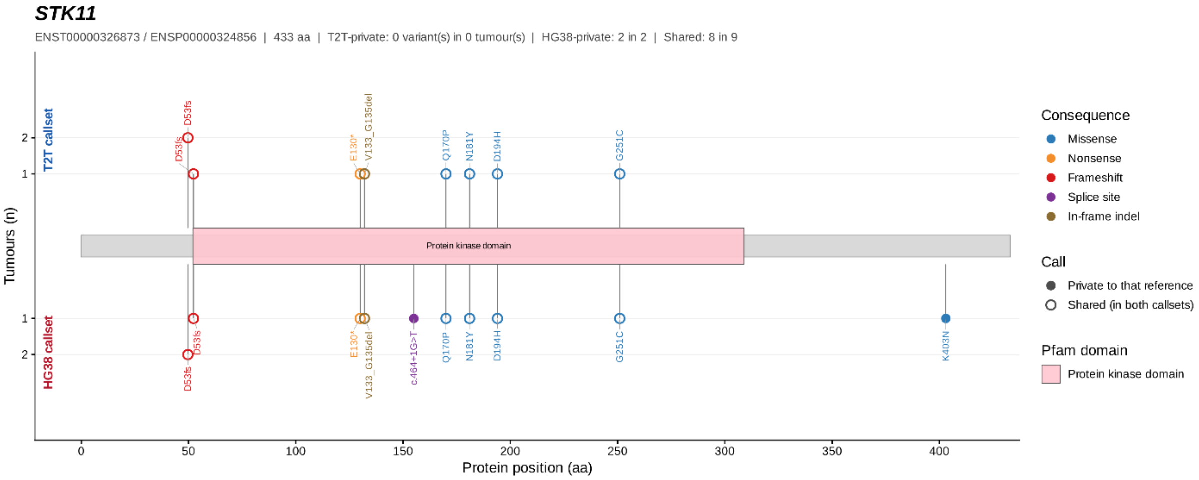

STK11
ENST00000326873 / ENSP00000324856 | 433 aa | T2T-private: 0 variant(s) in 0 tumour(s) | HG38-private: 2 in 2 | Shared: 8 in 9
Tumours (n)
T2T callset
HG38 callset
2
1
1
2
D53fs
D53fs
E130*
V133_G135del
Q170P
N181Y
D194H
G251C
Protein kinase domain
D53fs
D53fs
E130*
V133_G135del
c.464+1G>T
Q170P
N181Y
D194H
G251C
K403N
0 50 100 150 200 250 300 350 400
Protein position (aa)
Consequence
Missense
Nonsense
Frameshift
Splice site
In-frame indel
Call
Private to that reference
Shared (in both callsets)
Pfam domain
Protein kinase domain


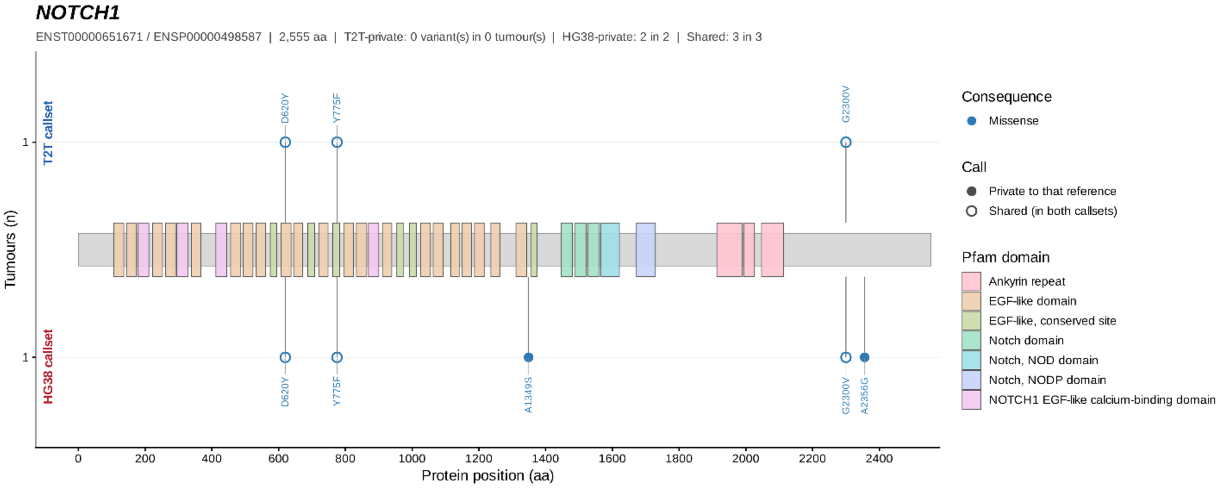

NOTCH1
ENST00000651671 / ENSP00000498587 | 2,555 aa | T2T-private: 0 variant(s) in 0 tumour(s) | HG38-private: 2 in 2 | Shared: 3 in 3
Tumours (n)
T2T callset
HG38 callset
1
1
D620Y
Y775F
G2300V
D620Y
Y775F
A1349S
G2300V
A2356G
0 200 400 600 800 1000 1200 1400 1600 1800 2000 2200 2400
Protein position (aa)
Consequence
Missense
Call
Private to that reference
Shared (in both callsets)
Pfam domain
Ankyrin repeat
EGF-like domain
EGF-like, conserved site
Notch domain
Notch, NOD domain
Notch, NODP domain
NOTCH1 EGF-like calcium-binding domain

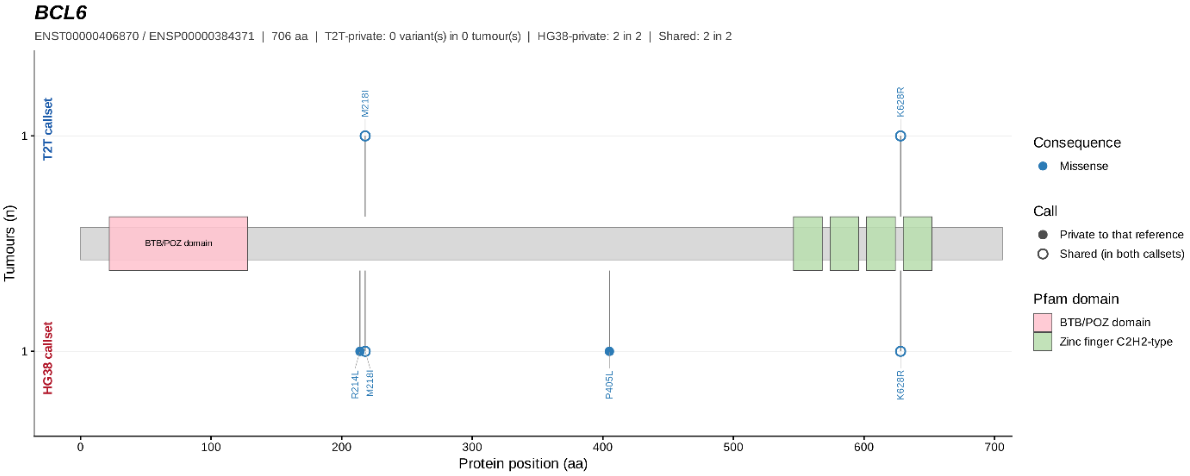

BCL6
ENST00000406870 / ENSP00000384371 | 706 aa | T2T-private: 0 variant(s) in 0 tumour(s) | HG38-private: 2 in 2 | Shared: 2 in 2
Tumours (n)
T2T callset
HG38 callset
1
1
M218I
K628R
BTB/POZ domain
R214L
M218I
P405L
K628R
0 100 200 300 400 500 600 700
Protein position (aa)
Consequence
Missense
Call
Private to that reference
Shared (in both callsets)
Pfam domain
BTB/POZ domain
Zinc finger C2H2-type


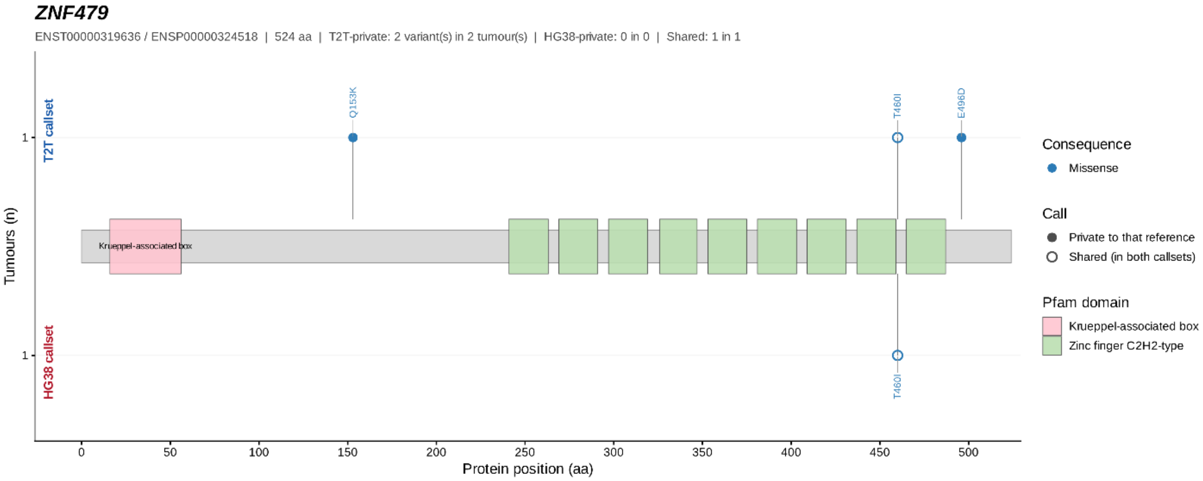

ZNF479
ENST00000319636 / ENSP00000324518 | 524 aa | T2T-private: 2 variant(s) in 2 tumour(s) | HG38-private: 0 in 0 | Shared: 1 in 1
Tumours (n)
T2T callset
HG38 callset
1
1
Q153K
T460I
E496D
Krueppel-associated box
T460I
0 50 100 150 200 250 300 350 400 450 500
Protein position (aa)
Consequence
Missense
Call
Private to that reference
Shared (in both callsets)
Pfam domain
Krueppel-associated box
Zinc finger C2H2-type


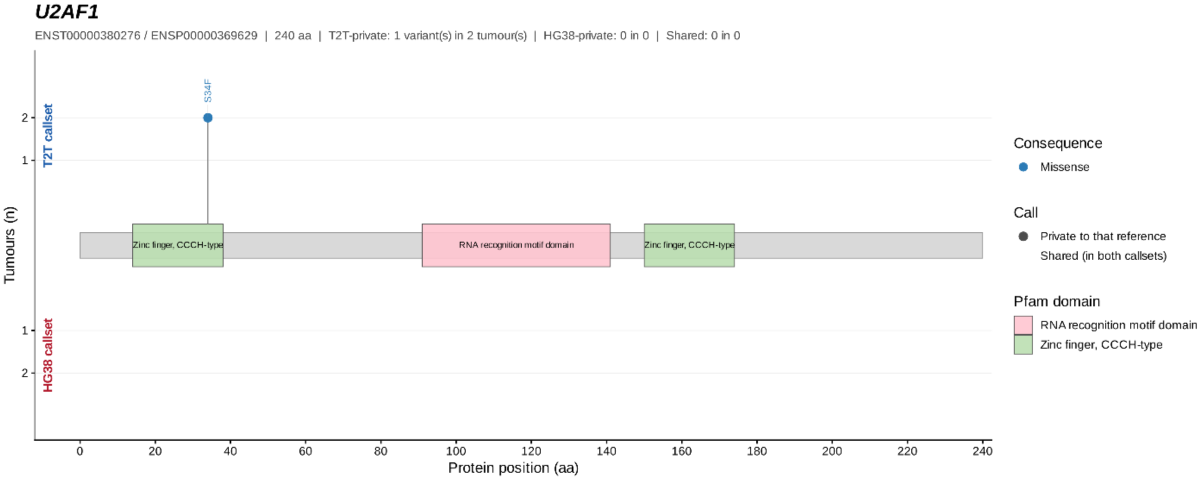

U2AF1
ENST00000380276 / ENSP00000369629 | 240 aa | T2T-private: 1 variant(s) in 2 tumour(s) | HG38-private: 0 in 0 | Shared: 0 in 0
Tumours (n)
T2T callset
HG38 callset
2
1
1
2
S34F
Zinc finger, CCCH-type
RNA recognition motif domain
Zinc finger, CCCH-type
0 20 40 60 80 100 120 140 160 180 200 220 240
Protein position (aa)
Consequence
Missense
Call
Private to that reference
Shared (in both callsets)
Pfam domain
RNA recognition motif domain
Zinc finger, CCCH-type

**Supplementary Figure S8. Selected driver genes with T2T-private, hg38-private and shared variants visualized.** Genes in both the COSMIC Cancer Gene Census core set and the MutPanning list of significant genes for lung, endometrial or ovarian cancer, with reference-private HIGH or MODERATE impact variants in at least two of the 108 TCGA tumours passing the coverage threshold. The heading of each panel gives the canonical transcript and protein, the protein length, and the numbers of T2T-private, HG38-private and shared variants with the number of tumours carrying them. Plots are drawn as described in Methods.

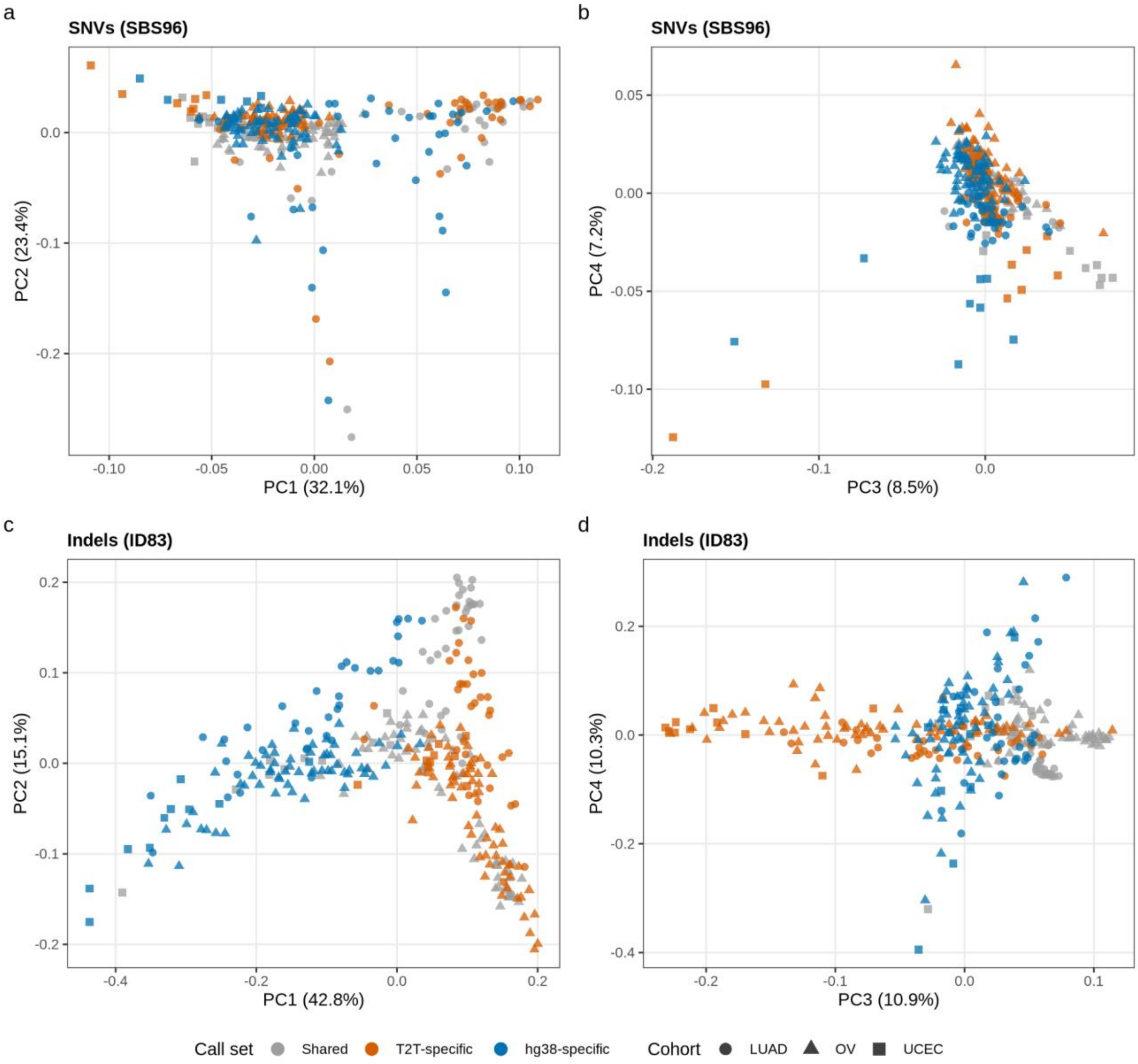


**Supplementary Figure S9.** Principal component analysis of SNV and indel mutational spectra (SBS96 and ID83, respectively), split by T2T-private/hg38-private/shared call set and tissue type.
